# An odour-defined low-dimensional receptor space for olfactory perception

**DOI:** 10.64898/2026.12.05.771605

**Authors:** Walter G. Bast, Cina Aghamohammadi, Priyanka Gupta, Tatiana A. Engel, Dinu F. Albeanu

## Abstract

Relating receptor activation to perception is fundamental to predicting and synthesizing sensory experience. This relationship, however, has remained elusive in olfaction because each odorant activates many receptors and each receptor responds to many odorants, making it exceedingly difficult to isolate the perceptual contributions of individual receptors using odorants. Here we overcome this limitation by optogenetically stimulating identified glomeruli, the dedicated input nodes for individual receptor types. We precisely controlled glomerular activation patterns and assessed their perceptual similarity in mice trained on a pattern discrimination task. We found that glomeruli contribute to perception with unequal weights, which depend not on receptor identity alone but on how distinct each glomerulus’s odour responses are from those of other glomeruli in the pattern. Such pattern-dependent weighting could arise from a compression of glomerular outputs that preserves odour information. Indeed, a model that reads out perceptual decisions from a low-dimensional space defined by glomerular odour responses accurately predicted mouse behavioural choices for novel test patterns. This dimensionality reduction also implies the existence of metamers: physically distinct activation patterns that evoke indistinguishable percepts. To test this prediction, we designed metamers that activated no receptors in common and confirmed their perceptual equivalence within the resolution of our assays. Thus, despite the high-dimensional receptor input space, olfactory perception relies on a low-dimensional space of glomerular activity defined by odour responses. The low-dimensional mapping we uncovered enables the prediction and design of olfactory percepts, suggesting that compact representations offer a general strategy across senses for making the high-dimensional sensory world behaviourally tractable.

---

To make sense of the world, the brain transforms sensory signals into internal representations that support perception and flexible behaviours. Across sensory modalities, these representations are organised around well-defined coding principles. Human colour vision, for example, is grounded in a three-dimensional representational basis defined by three cone photoreceptor types, whose combined activity

constrains the colours humans can perceive and discriminate^1, 2^. This conceptual framework has not only transformed our understanding of sensory coding, but has also enabled technologies ranging from digital cameras to displays with profound impact on society. In contrast, an analogous representational basis for olfaction remains unknown. Odorant receptors comprise one of the largest receptor families in mammals, with roughly 400 types in humans, 1,100 in rodents, and 2,000 in elephants^3^, while the number of odorant molecules itself may exceed millions^4–6^. Further, each odorant receptor responds to many odorants, and each odorant activates many receptors, obscuring the relationship between receptor activity patterns and olfactory percepts.

Existing theories differ widely on whether olfactory representations are high- or low-dimensional, with estimates ranging from thousands to as few as two^3, 7–10^. One prominent class of models, motivated by the high receptor diversity^3, 11–15^ and the apparent lack of structure in downstream olfactory circuitry^16–31^, proposes that olfactory representations are inherently high-dimensional. In this view, the distributed receptor activity provides an unbiased encoding of an enormous molecular space^4, 10, 32–35^ through random projections across the brain, and neural circuits perform computations analogous to compressed sensing^32, 36–38^. Alternative models instead posit that the brain selectively represents a much smaller set of behaviourally relevant features out of the vast space of possible odour properties, projecting odorant receptor activity onto a low-dimensional perceptual manifold^7–9, 35, 39, 40^.

The debate is further fuelled by a lack of consensus on the perceptual contributions of individual receptors within odour-activated ensembles. Odorants activate odorant receptors expressed by sensory neurons in the olfactory epithelium. Their axons sort into receptor-specific glomeruli on the olfactory bulb, transforming odours into distinct spatiotemporal patterns of activated glomeruli on the bulb surface^3, 11–15, 41–44^ (Fig. 1a). The glomerular overlap hypothesis (Fig. 1b-i) states that percepts emerge from indiscriminate pooling across receptor types^19–21, 45–47^ such that the perceptual similarity between odorants tracks the fraction of co-activated receptors (i.e. the overlap)^45, 48–53^. In contrast, the labelled-line hypothesis (Fig. 1b-ii) proposes that percepts are dominated by a few key receptors that exert privileged influence on behaviour via dedicated hardwired circuits^54–65^. Differences in the activation of very few receptors could thus result in a large change in perceptual similarity, as when discriminating fresh versus rotten food^66, 67^. These extremes likely bracket a richer perceptual landscape shaped by additional factors, including behavioural relevance, prior experience, context, and chemical or metabolic similarity^8, 46, 68–70^. For example, chemically distinct odorants may nonetheless evoke similar percepts if they share the same complex features (e.g., fruity, floral, cheesy)^68^. In addition, the temporal dynamics of odorant receptors and downstream neural circuit activity^40, 71–74^, shaped by architecture of olfactory circuits, may play a key role in defining olfactory perception^75–80^.

**Figure 1.**
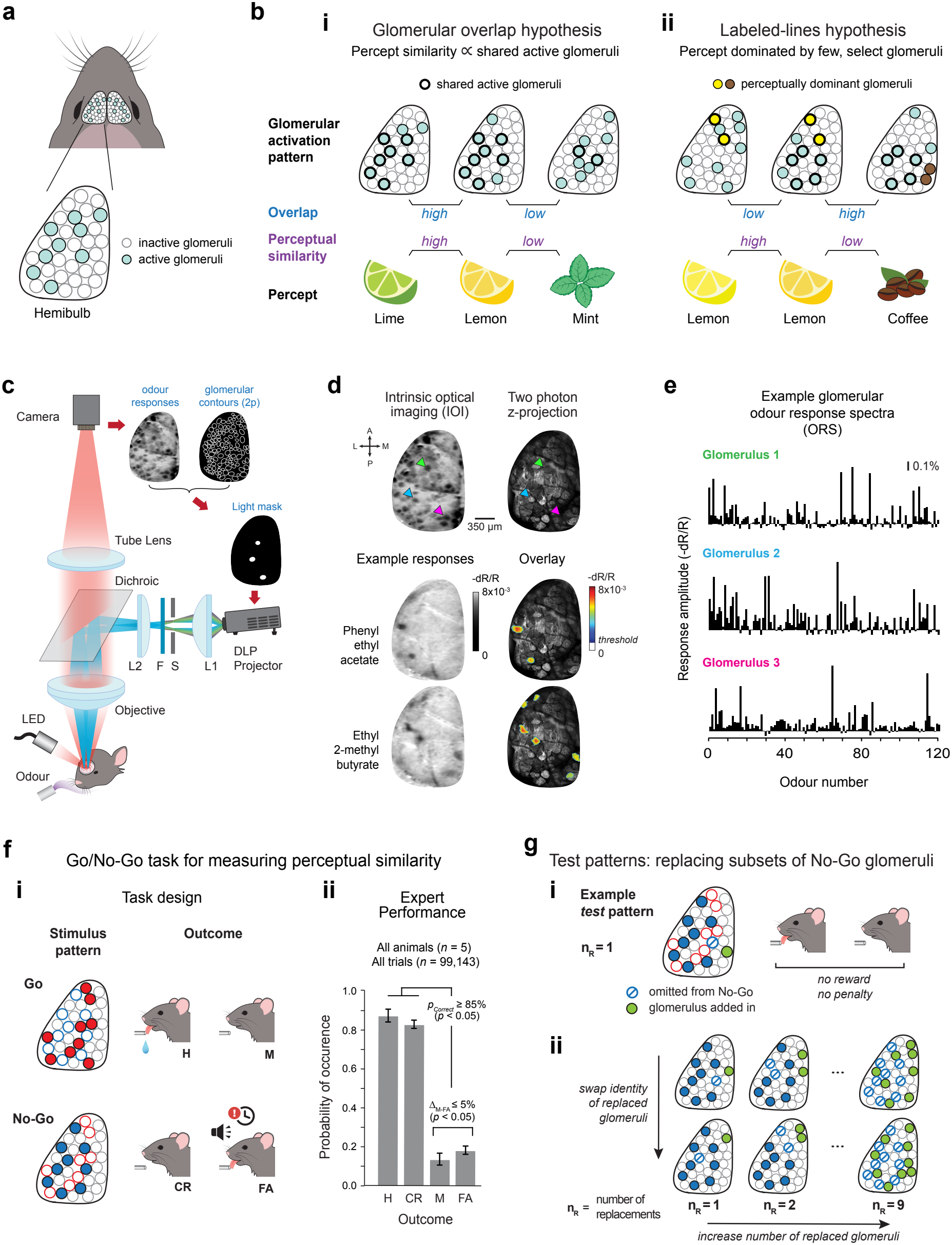
An optogenetic and behavioural analysis framework for testing theories of olfactory perception. **a.** Schematic of the mouse olfactory bulb illustrating an example glomerular activity pattern. Coloured and empty circles indicate active and inactive glomeruli, respectively. **b.** Existing theories relating glomerular activity to perceptual similarity. **(i)** The glomerular overlap hypothesis states that perceptual similarity is determined by the fraction of glomeruli (odorant receptors, ORs) co-activated by both stimuli. Stimulus pairs with a larger glomerular overlap (7 out of 9 glomeruli are shared) produce more similar percepts (“lemon”/“lime”) than stimulus pairs with a smaller overlap (2 out of 9; “lemon”/“mint”). Bold outlines highlight glomeruli that are shared between patterns. **(ii)** The labelled-lines hypothesis proposes that perceptual similarity is determined by the shared activation of specific glomeruli (ORs) in both stimuli, regardless of which other glomeruli are co-active. Percepts (“lemon” or “coffee”) are dominated by the activation of a few key glomeruli that exert privileged influence via hardwired circuits. Patterns with the same dominant glomeruli may thus elicit the same percept (“lemon”) despite lower overall glomerular overlap (2 out of 9). Conversely, patterns with different dominant glomeruli, may produce very different percepts (“lemon” vs. “coffee”) despite high overlap (5 out of 9). Yellow and brown filled circles denote perceptually dominant glomeruli. Bold outlines highlight glomeruli that are shared between patterns. **c.** Schematic of the experimental setup for patterned optogenetic activation of glomeruli in awake, head-fixed mice. A macroscope consisting of two single reflex lenses (SLR) lenses and a charged couple device (CCD) camera was used for widefield fluorescence and intrinsic optical imaging (IOI) during odour stimulation. Light masks were created using glomerular contours from two photon anatomical z-stacks of glomeruli and were projected onto the olfactory bulb via a digital light projector (DLP) that was integrated in the same setup. Anatomical landmarks and widefield odour response maps were used for precise alignment of the light masks before each training session (Methods). L1, L2: Lenses that minify and image the projector output on the sample plane in conjunction with the microscope objective; F: blue excitation filter, S: Electronically gated-shutter for fast and precise control of the photo-stimulation period. **d.** (Left) Composite odour response map obtained from intrinsic optical imaging across 121 odorants (top), and example responses (bottom) to two individual odorants (phenyl ethyl acetate and ethyl 2-methyl butyrate). (Right) Two photon z-projection of mCitrine fluorescence (top) with significant odour responses overlaid (bottom) onto the two-photon anatomical reconstruction of the glomerular layer in an OMP-Cre *×* floxed-ReaChR-mCitrine mouse. Arrows highlight three example glomeruli. **e.** Average normalized responses (changes in reflectance, –dR/R) across 121 odorants (odour response spectra, ORS) for three example glomeruli highlighted in panel d. **f.** A Go/No-Go task for measuring perceptual similarity. **(i)** Task design: head-fixed mice were trained to lick a spout to collect water rewards after the presentation of a Go photo-stimulation pattern composed of 9 glomeruli (H, hit), and withhold licking after presentation of a non-overlapping No-Go pattern composed of 9 different glomeruli (CR, correct rejection). Licking in response to the No-Go pattern triggered a white-noise sound and an additional time-out before the next trial (FA, false alarm). Failures to lick after Go-pattern presentation were not penalized (M, miss). All glomeruli in each pattern were stimulated simultaneously and at the same light intensity for 500 ms (Methods). Red and blue filled circles within glomerular patterns denote glomeruli that were optogenetically activated for the Go and No-Go stimuli, respectively. Empty blue and red circles show the glomeruli that were stimulated in the other pattern, highlighting that the stimulation patterns are non-overlapping. **(ii)** Average fraction of hits (H), correct rejections (CR), false alarms (FA) and misses (M) in expert mice (*n* = 5 mice; 99,143 trials). Animals correctly discriminated between stimuli (probability of correct discrimination *p*_Correct_ *>* 85%; one-sided exact binomial test, p*<* 0.05) in an unbiased manner: hit-correct rejection and miss-false alarm differential rates (ΔH-CR and ΔM-FA, respectively) were statistically equivalent within a *±*5 percentage-point margin (two one-sided tests, p*<* 0.05). **g.** Catch trials: test patterns in which different subsets of glomeruli were replaced in the No-Go pattern. **(i)** Example test pattern with one glomerulus replaced (*n_R_*=1) from the reference No-Go pattern. Blue circles denote optogenetically activated glomeruli that were retained from the reference No-Go pattern. Blue striked-out circles denote No-Go glomeruli that were replaced with other glomeruli (green circles) in the test activation patterns. Test patterns were presented rarely ( 7%) to expert mice and behavioural choices were neither rewarded nor penalized to prevent learning of any test pattern-reward associations. **(ii)** A framework to independently evaluate the role of glomerular overlap and glomerular identity in determining perceptual similarity. We systematically varied both the number of replaced glomeruli (*n_R_*) as well as which glomeruli were replaced and assessed the resulting change in the animal’s lick probability.

Resolving these controversies requires systematically identifying the information channels through which patterns of receptor activity are transformed into percepts^7, 9, 10, 32, 33, 35, 39, 40, 75, 81–89^. Experimentally, achieving this goal has been challenging: odorants inevitably co-activate many glomeruli spread across the olfactory bulb in concentration-dependent patterns^43, 89–95^, making it unfeasible to isolate the individual contributions of any particular receptor type. We overcome this limitation by combining spatially patterned optogenetic stimulation^74, 94, 96, 97^ with multiphoton imaging and structural reconstruction of identified glomeruli in genetically engineered mice. This approach enables direct activation of specific glomerular patterns independently of odorant identity or concentration. Using patterned optogenetic stimulation during behaviour, we relate controlled patterns of receptor activity to perceptual decisions and determine how each glomerulus in an input pattern contributes to perception in relation to its odour response profile.

We find that individual glomeruli contribute unequally to perceptual decisions. These uneven contributions are not determined by receptor identity alone but instead emerge from the degree of similarity in odour tuning among co-active glomeruli. Analysis of glomerular responses to a large odorant panel further reveals a low-dimensional latent space^98, 99^ sufficient to accurately reconstruct glomerular odour responses. A readout from this low-dimensional space predicts perceptual decisions for arbitrary glomerular input patterns, suggesting that olfactory perception relies on this compressed representation. This dimensionality reduction also implies the existence of metamers, physically distinct receptor activity patterns that are perceptually identical. Indeed, we use the latent space to design glomerular metamers that share no receptors in common and confirm their perceptual equivalence within the resolution of our assays. Together, our findings indicate that olfactory perception is low-dimensional and inherently structured for efficient odorant representation. These results reconcile the enormous diversity of odorant molecules with a compact perceptual space in which smells can be described by a small number of features^7–9, 35, 39, 40, 100, 101^, and provide a unified representational basis for linking odorant receptor activity to olfactory perception and behaviour. This representational basis could ultimately enable the digitisation of scent from a small molecular palette^9, 100^.

## Results

### Precise optogenetic activation of identified glomeruli

To causally relate specific patterns of odorant receptor activity to perception, we used patterned optogenetic stimulation to precisely activate glomeruli of choice in behaving mice^68, 74, 94, 96, 97, 102–105^. We used a digital light projector (DLP) to synchronously activate arbitrary ensembles of individual glomeruli with sub-glomerular resolution in genetically engineered mice expressing an opsin (ReaChR)^106^ in all mature olfactory sensory neurons (OMP-Cre × floxed-ReaChR-mCitrine, Fig. 1c, Supplementary Fig. 1a,b)^97, 107^. This strategy enabled us to generate synthetic olfactory stimuli by flexibly choosing which glomeruli to activate, unconstrained by the receptor sets that are naturally recruited by odorants.

To identify and precisely target individual glomeruli, for each animal, we cross-registered high-resolution 3D glomerular morphologies from 2-photon imaging (Fig. 1c,d) with 2D glomerular outlines obtained via *in vivo* widefield imaging of odour-evoked responses (Fig. 1d,e). To ensure reproducible stimulation of the same glomerular patterns across behavioural sessions (spatial jitter *<* 7 *µ*m), we relied on a standardised head-fixation apparatus, coarse alignment via vascular landmarks and fine registration based on glomerular responses to a small set of odorants in the beginning of each session (Supplementary Fig. 1c, Methods). Because interpreting behavioural responses requires that stimulation is restricted to the intended glomeruli of choice, in a subset of experiments, we confirmed that our chosen optical stimulation parameters ensured high spatial specificity (*>* 95% stimulation specificity, Supplementary Fig. 2, Methods; alternating patterned photo-activation of olfactory sensory neuron terminals expressing ReaChR with two-photon imaging of GCaMP6s dendritic calcium signals in the glomerular layer; also detailed in a related technical report^97^).

For each animal, prior to any behavioural training, we also characterised the odour-response properties of the optically accessible dorsal glomeruli to a panel of 121 monomolecular odorants using intrinsic optical imaging^43, 89, 108, 109^ (Fig. 1d,e; Methods). Together, our approach provides both causal control over glomerular activity patterns during behaviour and a functional characterisation of their odour tuning in the same mice. It establishes the precision and reproducibility required to manipulate defined glomerular ensembles, control specific patterns of receptor input, and relate them to perceptual decisions.

### A behavioural paradigm for probing perceptual similarity

We next developed a behavioural assay to quantify how individual glomeruli contribute to perceptual similarity. We trained water-restricted mice to discriminate between two synthetic glomerular activation patterns using a head-fixed Go/No-Go task (Fig. 1f). For each mouse, we selected one Go and one No-Go pattern, each consisting of nine optically addressable glomeruli that we could target reliably (Methods). Go and No-Go glomeruli were chosen to be spatially non-overlapping, but intermingled on the olfactory bulb surface (Fig. 1f-i). All glomeruli within a pattern were activated synchronously and with equal intensity (500 ms stimulus duration, *∼*5 mW/mm^2^ power density, Supplementary Fig. 3a). This placed them on equal footing for subsequent analyses, enabling us to isolate the contribution of pattern composition from differences in stimulus timing and intensity. Mice were rewarded for licking in response to the Go pattern and penalised for licking to the No-Go pattern (white-noise and additional time-out). To standardise the period during which mice sampled the stimulus before reporting their decision, we brought the water spout within tongue-reach range after stimulation ended (Methods).

Mice learned to reliably discriminate between the Go and No-Go patterns over approximately 15 sessions and were considered experts once they exceeded 85% correct responses per session. Expert animals (5 mice, *∼*400 trials per session) showed unbiased performance for the Go and No-Go stimulus patterns: licking reliably to the Go pattern (hit rate 0.87 *±* 0.03, mean *±* SEM across mice; 53,014 trials) while suppressing licking to the No-Go pattern (false-alarm rate 0.18 *±* 0.02; 46,129 trials, Fig. 1f-ii). Behavioural performance did not depend on the relative timing between photo-stimulation and respiration for the stimulus duration (500 ms) used in our study^74^ (Supplementary Fig. 3b). The lick probabilities for the Go and No-Go patterns established the behavioural dynamic range against which we next evaluated the perceptual consequences of subsequent perturbations of the learned glomerular patterns.

### Glomeruli contribute unequally to perceptual decisions

To relate glomerular pattern composition to olfactory percepts, we presented expert mice with test patterns in a small subset (*∼*7%) of randomly selected catch trials (Fig. 1g-i, Supplementary Fig. 3c). These test patterns were also composed of nine glomeruli and were generated by replacing one to all nine glomeruli in the No-Go pattern with other dorsal glomeruli that were not part of the Go pattern. We focused on perturbations of the No-Go pattern, because expert mice relied primarily on this stimulus to solve the task: water-restricted mice tend to err towards licking (rather than not licking) when the stimulus-reward mapping is uncertain, thereby maximising potential reward. Consistent with this, expert mice licked with high lick probability (*P*_lick_ = 0.78 *±* 0.04; Fig. 2a, Supplementary Fig. 3c) when we replaced all nine No-Go glomeruli even though these test patterns were completely non-overlapping with the learned Go pattern. Replacing glomeruli in the No-Go pattern allowed us to quantify deviations from the learned perceptual boundary while minimising confounds due to this baseline licking drive (Methods).

**Figure 2.**
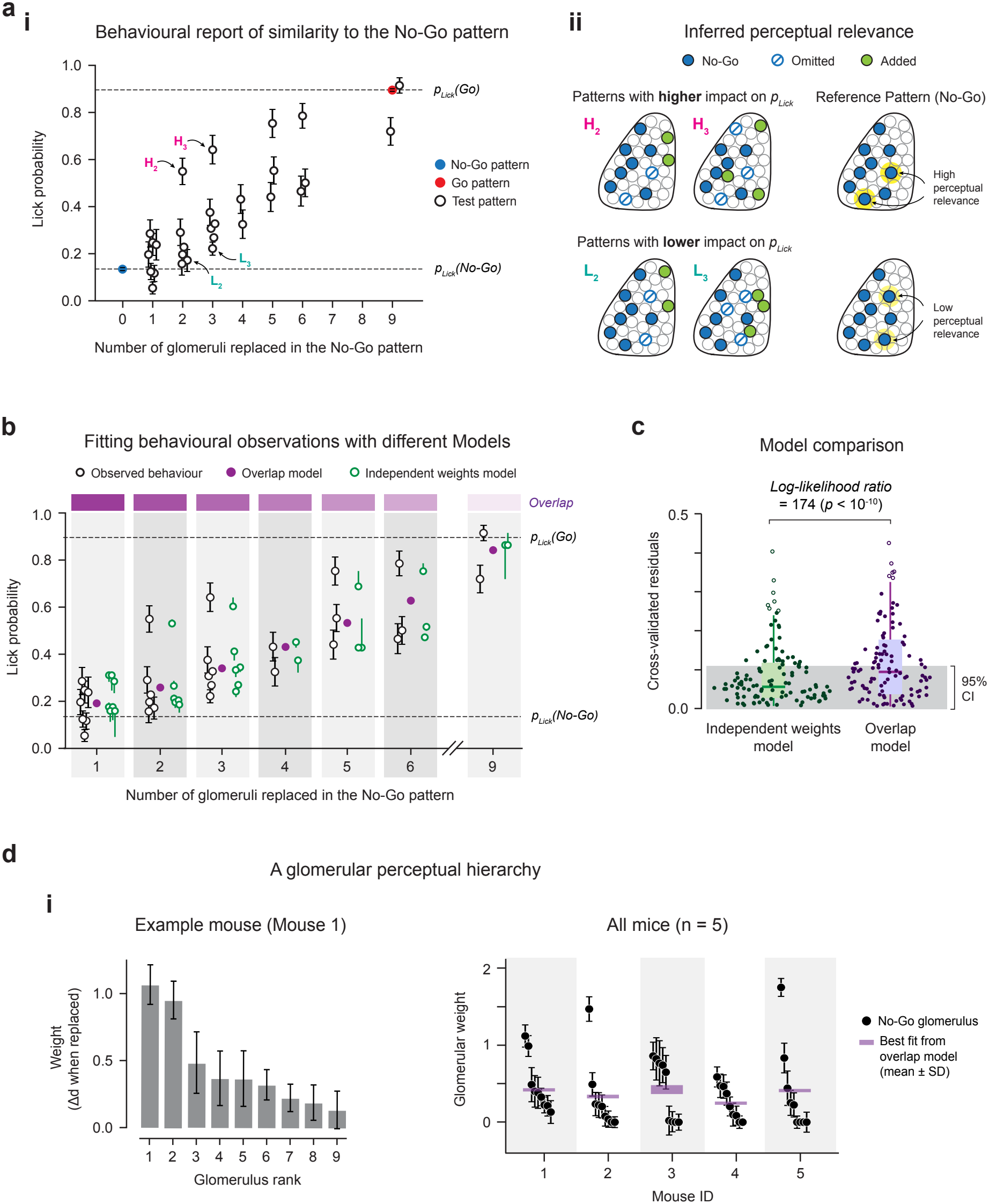
Glomeruli contribute to perceptual decisions with different weights, revealing a glomerular perceptual hierarchy. a. **(i)** Behavioural report of similarity between No-Go and test patterns in an example expert mouse (Mouse #1), as a function of increasing number of replaced glomeruli in the No-Go reference pattern. Blue and red dots indicate lick probabilities for the No-Go and Go patterns, respectively. Empty circles and error bars denote lick probability for the test patterns (sample proportion *±* standard error). On average, the lower the overlap between the test and the No-Go patterns, the higher the probability of licking. However, test patterns with the same number of replaced glomeruli triggered substantially different lick probabilities depending on which glomeruli were replaced: compare, for example, observed lick probabilities for the test patterns *H*_2_ vs. *L*_2_ and *H*_3_ vs. *L*_3_. Each test pattern was repeated 65 *±* 2 times (mean *±* SEM) across behavioural sessions in the same mouse. Horizontal interrupted lines mark the average lick probability for the Go (*P*_lick_(Go)) and No-Go (*P*_lick_(No-Go)) patterns and provide lower and upper bounds for interpreting the perceptual impact of replacing specific glomeruli in the No-Go pattern. **(ii)** Test patterns with the same degree of overlap (*H*_2_ vs. *L*_2_ and *H*_3_ vs. *L*_3_) elicited widely different lick probabilities. Blue circles denote optogenetically activated glomeruli that were retained from the reference No-Go pattern. Blue striked-out circles denote No-Go glomeruli that were replaced with other glomeruli (green circles) in the test activation patterns. Closer inspection revealed that replacements of specific glomeruli consistently resulted in higher (*H*_2_, *H*_3_) or lower (*L*_2_, *L*_3_) than expected change in lick probability, suggesting that some No-Go glomeruli matter more than others in shaping perceptual decisions. **b.** Comparing different models of how glomerular activity determines perceptual similarity. Empty circles show lick probability for the test patterns for the same example mouse as in (**a**). The overlap between test patterns and the reference No-Go pattern decreases (purple rectangles) as more glomeruli are replaced. Purple dots show the expected lick probability given the *glomerular overlap model* wherein all glomeruli contribute equally to the percept. All test patterns with a given number of replaced glomeruli are thus expected to result in the same change in lick probability irrespective of which glomeruli are replaced. Green empty circles show predictions from the alternative *independent glomerular weights model* (Methods), in which each glomerulus contributes to perceptual decisions with a distinct perceptual weight. Vertical green lines show the difference from the experimentally observed average lick probability for that test pattern. By allowing for unequal glomerular contributions, the independent weights model more accurately captures these pattern-specific differences and provides a better description of the same behavioural data. **c.** Comparison of residuals (jackknife cross-validation errors) for the *independent glomerular weights* (green) and the *glomerular overlap* (purple) models. Each dot denotes the residual value for a test pattern. Open circles denote outliers identified using the 1.5*×*IQR criterion (Interquartile Range, Methods). Box plots indicate the median (solid line), interquartile range (box), and 5^th^–95^th^ percentiles (whiskers). The independent weights model and the (nested) overlap model were compared using a binomial likelihood over experimental lick probabilities, weighted by the number of trials per condition, which favoured the first model (log-likelihood ratio LLR = 173.98, likelihood-ratio statistic D = 2*×*LLR = 347.96, df = 8, p*<* 10*^−^*^10^). The shaded grey box shows the experimental uncertainty level estimated from a 95% confidence interval, and provides a benchmark for the best-possible model performance. **d.** A glomerular perceptual hierarchy. **(i)** Glomerular perceptual weights for the example mouse in **a-b**, inferred using the independent glomerular weights model (Methods). **(ii)** Inferred glomerular perceptual weights for each animal. Purple horizontal bars show the best-fitting common weight assigned to all glomeruli by the glomerular overlap model for each animal, given their sampling error. A model in which a common weight value captures the perceptual effect of replacing any of the glomeruli (as posed by the overlap model) cannot account for the observed glomerular weight differences (*** - p*<* 0.001).

We independently varied the number and identity of the replaced glomeruli (Fig. 1g-ii) to assess whether perceptual similarity depends solely on the degree of overlap between the test and reference patterns (Fig. 1b-i), or also on which glomeruli are replaced in the reference No-Go pattern (Fig. 1b-ii). We probed each mouse with multiple test patterns (13 to 31 patterns) presented randomly within and across sessions, each repeated many times (65 *±* 2 trials) to minimise uncertainty in our estimates of the lick probability. These catch trials were neither rewarded nor punished, preventing mice from learning new stimulus-outcome associations (Fig. 1g-i). As test patterns were presented rarely, their inclusion did not alter performance on the original Go and No-Go stimuli across sessions. This design enabled us to quantify the contribution of individual glomeruli to perceptual decisions, an undertaking unachievable using odorants.

We first examined how perceptual similarity depends on the degree of glomerular overlap. Replacing progressively more glomeruli in the No-Go pattern increased the lick probability on average, as predicted by the glomerular overlap hypothesis (Fig. 2a-i). However, test patterns with identical overlap with the No-Go pattern (Fig. 2a-ii) elicited markedly different responses depending on which glomeruli were replaced. For example, replacing different sets of three glomeruli altered lick probability over a wide range: from 0.22 to 0.63 (Fig. 2a-i). Likewise, replacing different sets of five glomeruli produced lick probabilities spanning 0.46 to 0.79. Paradoxically, replacing two glomeruli in one test pattern resulted in a larger change than replacing six in another (Fig. 2a-i). Thus, while the degree of overlap correlates with the overall increase in lick probability, it fails to account for much of the variance in the data (Fig. 2a, Supplementary Fig. 4a,b).

To quantitatively test alternative hypotheses for how glomerular activity determines perceptual similarity, we developed a psychophysical modelling framework. This framework relates the perceptual distance *d* of a test pattern from the learned No-Go reference pattern to the change in behaviour quantified by lick probability *P*_lick_. We modelled the lick probability in response to a stimulation pattern as a logistic function of the perceptual distance^110-112^:

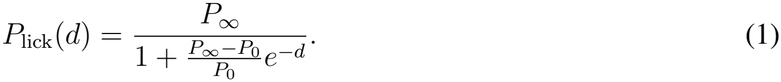

Here *P*_0_ = *P*_lick_(No-Go) and *P_∞_* = *P*_lick_(Go) are the experimentally measured lick probabilities for the No-Go and Go patterns. Within this framework, the alternative hypotheses correspond to specific assumptions about how the perceptual distance *d* depends on the glomeruli that differ between each test and the reference No-Go patterns.

Under the glomerular overlap hypothesis, perceptual distance *d* is proportional to the number of replaced glomeruli in the No-Go pattern: *d* = *α · n_R_*, where the proportionality constant *α* is a model parameter (Methods). As expected, this model explained the average increase in lick probability with increasing number of replaced glomeruli, but poorly captured the actual variation in our behavioural observations (Fig. 2b). Specifically, it failed to account for the variance in lick probability across test patterns with the same degree of overlap but different identities of the replaced glomeruli (*n* = 5 mice, Fig. 2b-d, Supplementary Fig. 4a,b). Closer inspection revealed that unexpected changes in lick probabilities consistently resulted from replacements of specific glomeruli (Fig. 2a-ii), suggesting that some glomeruli within the No-Go pattern contributed more than others in shaping perceptual decisions.

We thus tested an independent glomerular weights model, in which each glomerulus *i* in the No-Go pattern contributes a non-negative, freely fitted weight *w_i_* to the perceptual distance: 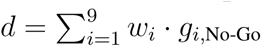, where *g_i,_*_No-Go_ is a binary indicator that equals 1 if *i*^th^ glomerulus in the No-Go pattern was replaced in the test pattern, and 0 otherwise (Methods). This model provided a substantially better account of the behavioural data: cross-validated prediction performance improved relative to the overlap model (Fig. 2b-d, Supplementary Fig. 4c-e). The improved fits were not a consequence of increased model flexibility as the independent weights model was also favoured by information criteria that penalise additional free parameters, including deviance, Bayesian and Akaike information criteria (Supplementary Table 1; Methods). We further investigated whether these unequal weights simply reflected unequal excitation of individual glomeruli. We found that variability in illumination intensity (Supplementary Fig. 1), opsin expression and glomerular size (Supplementary Fig. 5a,b, Supplementary Table 2), or residual activation of fibres of passage (Supplementary Fig. 2) did not account for the observed distribution of perceptual weights.

The inferred weights revealed a striking perceptual hierarchy: within a given pattern, some glomeruli contributed more strongly than others to perceptual discrimination (Fig. 2d). Typically, in each No-Go pattern, one to three glomeruli carried large perceptual weights, whereas the contributions of two to four others were indistinguishable from zero within the confidence limits of our behavioural measurements (Fig. 2d). Glomerular weights inferred from a subset of test patterns in which three or fewer glomeruli were replaced generalised well across the full range of held-out test patterns. The predicted responses closely matched the experimentally observed lick probabilities (Supplementary Fig. 6, *R*^2^ = 0.86 for held-out test patterns, Methods), indicating that these weights captured genuine structure in the data rather than emerging from overfitting.

Together, these results show that perceptual similarity between glomerular patterns depends not only on how many glomeruli they share, but also on which glomeruli are shared. These observations reject the simple interpretation of the glomerular overlap hypothesis and reveal a hierarchy in the contribution of individual glomeruli to olfactory perception.

### Perceptual weights are not determined solely by receptor identity or anatomical location

Why do individual glomeruli contribute differently to perceptual similarity? One possibility is that perceptual weight is an intrinsic property of the odorant receptor (OR) identity. Under the labelled-line hypothesis (Fig. 1b-ii), receptors that detect ethologically relevant odorants exert privileged influence over perception through dedicated downstream neural circuitry. This may enable the brain to discriminate behaviourally important stimuli by prioritising the perceptual impact of the ORs activated by such stimuli. If so, one would expect these ‘important’ glomeruli to consistently carry similar perceptual weights regardless of which other glomeruli are co-active in the pattern. Alternatively, perceptual weights may be dynamic and emerge from the ensemble composition of the entire activity pattern, such that the contribution of a given glomerulus depends on which other glomeruli are co-active. To distinguish between these possibilities, we asked whether the perceptual weight of a given glomerulus (and thus a given OR) changes when it is embedded in different reference No-Go patterns. Training the same mouse on multiple Go/No-Go associations can result in crosstalk between learned stimulus–reward contingencies and confound the results. We therefore compared the same glomeruli (i.e. expressing the same odorant receptor) embedded in different No-Go patterns across different animals (littermates).

To identify the same glomeruli across mice (*n* = 4), we relied on functional matching of their odour response spectra across a large panel of 121 odorants, as in our previous work^43, 89^ (Fig. 3a, Supplementary Fig. 7, Methods). Anatomical variability in the optical window, partial occlusion by blood vessels, variable bone growth, and occasional local duplication of glomeruli likely expressing the same receptor sometimes prevented identifying an exact match or produced ambiguous matches^43, 89, 113^. Therefore, to avoid uncertainty, we restricted our analysis to glomeruli with a single, unique functional match (Methods). Using this conservative criterion, we identified seven glomeruli expressing the same OR embedded in different No-Go patterns across four animals. As expected^13, 43, 114, 115^, these functionally matched glomeruli occupied similar anatomical positions across hemibulbs (Fig. 3a; Supplementary Fig. 7b).

**Figure 3.**
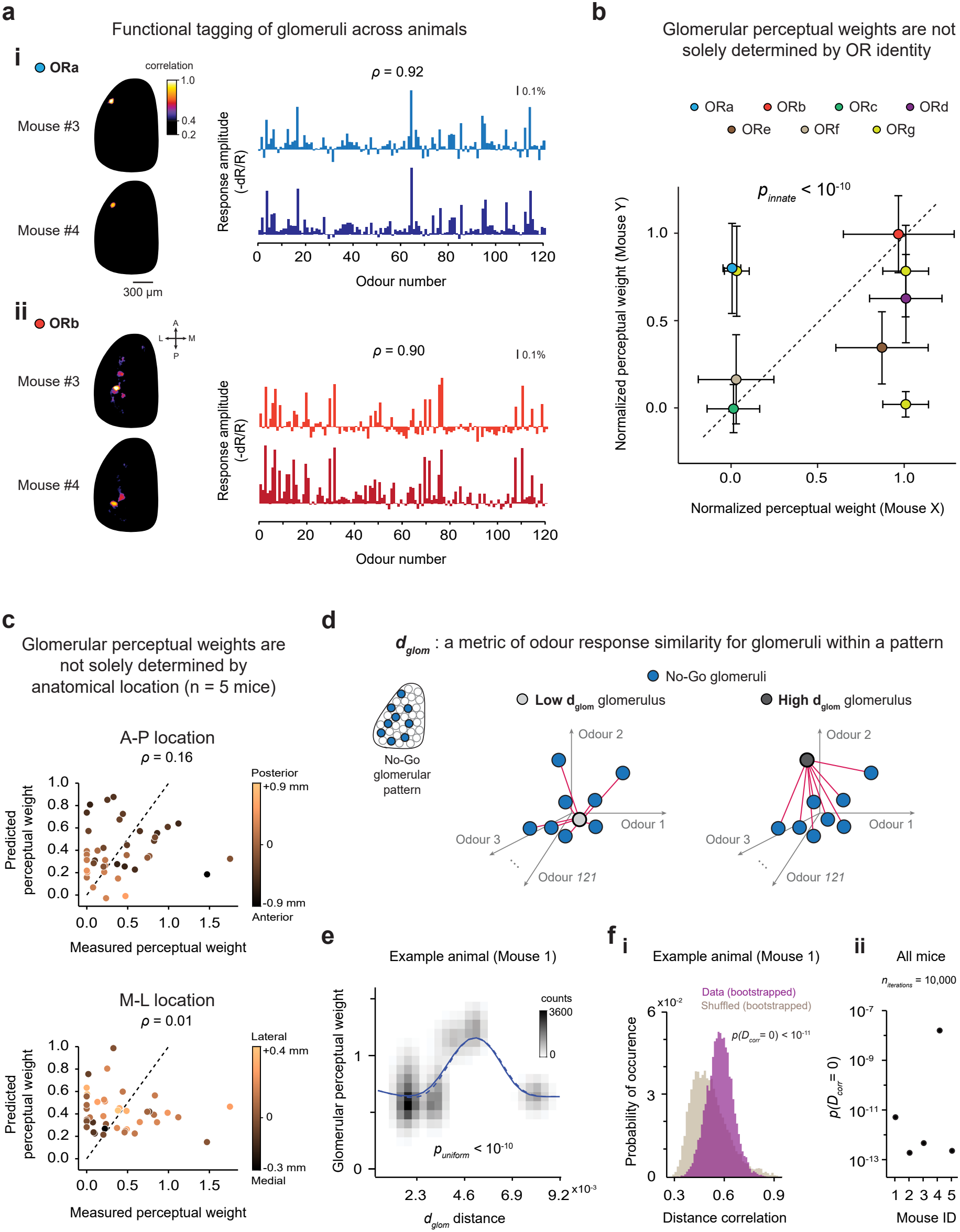
Glomerular perceptual weights emerge from the activation pattern as a whole and are not solely determined by odorant receptor (OR) identity or anatomical location. **a.** Functional tagging of glomeruli expressing the same odorant receptor across animals using their odour response spectra (ORS) across 121 odorants. **(i)** (*Left*) Pixel-wise correlation maps between the ORS of an example reference glomerulus from Mouse #3 (labelled here as ORa, light blue) and the odorant responses measured across the dorsal olfactory bulb in two expert mice (Mouse #3 and Mouse #4). In each mouse, a single hotspot exhibited a high correlation with the reference ORS, identifying the functionally matched glomerulus. Note that functionally matched glomeruli reside in similar positions across hemibulbs in different mice, as expected. (*Right*) ORS of the identified functionally matched glomeruli in both animals, showing a strong correlation across 121 odorants (Pearson’s *ρ* = 0.92, Methods). **(ii)** Same as (**i**) for another glomerulus (ORb, Pearson’s *ρ* = 0.90). **b.** Glomerular perceptual weights are not determined by the odorant receptor identity alone: 9 No-Go glomerular pairs, corresponding to 7 different ORs (referred to as ORa-ORg) were identified across individuals (Methods). Functionally matched glomeruli had widely different perceptual relevance when they were part of different No-Go stimulation patterns (r = 0.13); *p*_innate_ denotes the probability of given glomerulus (receptor) to have the same perceptual weight (*p*_innate_ *<* 10*^−^*^10^). **c.** Leave-one-glomerulus-out cross validation aimed at predicting the perceptual weight of individual glomeruli in the No-Go reference patterns as a function of their placement along the anterior-posterior (A-P; top) and medial-lateral (M-L; bottom) axes of the olfactory bulb. Each dot represents a glomerulus. Colour indicates the location of the glomerulus on the dorsal bulb surface along the A-P (top) or M-L (bottom) axis. Dashed lines indicate slope of 1. Anatomical location on either axis was a poor predictor of glomerular perceptual weights (Pearson’s *ρ* = 0.16 (A-P), 0.01 (M-L); Supplementary Fig. 7a; Methods). **d**. Schematic of *d*_glom_, a metric of odour response similarity for glomeruli within a pattern. Each No-Go glomerulus (blue circle) is a point in a 121-dimensional space, where each dimension is an odour. The projection onto axis *i* indicates the response of the glomerulus to *i*^th^ odorant. *d*_glom_ for each glomerulus is defined as the average Euclidean distance between the odour response spectrum of that glomerulus to the response spectra of all other glomeruli in the pattern. A No-Go glomerulus whose odour response spectra is very similar to other glomeruli in the pattern (light grey) has low *d*_glom_, while a glomerulus whose odour response is very distinct (dark grey) has high *d*_glom_. **e.** Two-dimensional histogram of pairwise correlations between perceptual weights of individual glomeruli in the No-Go pattern versus their average odour response distance (*d*_glom_) for one example expert mouse (Mouse #1). Each pair of glomerular weight and *d*_glom_ distance contributed one count per iteration in this bootstrapped histogram built using the uncertainty in estimating *d*_glom_ and glomerular weights (10,000 iterations); grey scale represents the number of counts in each bin. Blue line represents mean (solid) and median (dashed) of the odour response distance (*d_glom_*) values sampled. Largest perceptual weights were associated with glomeruli with intermediate *d*_glom_ values. **f**. Distance correlation (*D*_Corr_) between glomerular perceptual weights and average odorant-response distances *d*_glom_ for all glomeruli in the No-Go reference pattern (Methods). (i) *D*_Corr_ values for all glomeruli in the No-Go reference pattern, shown for one example mouse (Mouse #1). *D*_Corr_ was bootstrapped using the uncertainty in estimating *d*_glom_ and glomerular perceptual weights (*n* = 10, 000 iterations). The experimentally observed distribution (magenta) was concentrated well above zero, indicating that glomerular perceptual weights and odorant responses similarity are not independent. Shuffled controls (beige) produced consistently lower *D*_Corr_ values (Methods). **(ii)** Probability that observed *D*_Corr_ is 0, corresponding to the null hypothesis that glomerular perceptual weights and average odorant-responses Euclidean distances *d*_glom_ are independent, shown for each mouse. These results show that glomerular perceptual weights and similarity to odour responses of other glomeruli in the pattern are statistically related.

If perceptual weights were primarily determined by OR identity, functionally matched glomeruli should exhibit similar weights across different reference patterns and animals. Instead, we found that the same identified glomerulus frequently carried markedly different perceptual weights depending on the pattern in which it was embedded (Fig. 3b; Supplementary Fig. 7a). Furthermore, not just the absolute weights, but even the relative ranking of two glomeruli changed depending on which other glomeruli composed the No-Go patterns (Supplementary Fig. 7a). A model using the relative perceptual importance of a glomerulus in one pattern to predict its weight in a different pattern performed no better than chance (*p <* 10*^−^*^8^^2^, Welch’s t-test, *n* = 1,000 bootstrap samples).

While receptor identity alone did not account for perceptual weights, we were limited by the small subset of glomeruli that could be confidently matched across animals. To expand our analysis to all glomeruli in the No-Go patterns, we asked whether a feature closely related to receptor identity, i.e. spatial position on the olfactory bulb^13, 43, 114–116^, could explain perceptual relevance. Positional biases could influence glomerular weights for reasons beyond receptor identity itself. For example, they could reflect a technical artefact from off-target stimulation of olfactory sensory neuron fibres of passage, which run preferentially along the anterior–posterior (AP) axis of the bulb^74, 96, 117^. Alternatively, glomerular weights could be shaped by the coarse functional organisation of odorant receptors across large spatial domains^50, 92, 95, 114, 115, 118–125^.

To test whether perceptual relevance depends on spatial position, we related the perceptual weight of each glomerulus in the No-Go patterns to its position along the anterior–posterior (A-P) and medial–lateral (M-L) axes of the dorsal bulb for each mouse (Supplementary Fig. 8, Supplementary Table 3). We found that glomerular location was not a major determinant of perceptual weight. Perceptual weights showed no systematic dependence on glomerular M-L position and only weak correlation with the A-P position. Critically, these A-P correlations had no predictive power, performing close to chance in a one-glomerulus-held-out cross-validation analysis (Fig. 3c, Methods).

Thus, our results indicate that the perceptual impact of a glomerulus is not fixed by anatomical position or the molecular identity of its odorant receptor. Perceptual relevance may instead emerge from the activity pattern in which a glomerulus participates.

### Perceptual weights depend on the similarity in odour tuning among co-active glomeruli

Having ruled out glomerular overlap, OR identity, and spatial position as primary determinants of perceptual weight, we asked whether unequal glomerular contributions reflect the statistical structure of odour responses among co-activated glomeruli. Such differences could arise stochastically, through trial history or fluctuations in network state^126^. Alternatively, they could reflect shared odour-response statistics shaped by downstream neural circuits that reduce redundancy between similarly tuned inputs as proposed by the efficient coding hypothesis^2, 90, 96, 127–139^. Consistent with the latter possibility, bulbar and cortical circuits have been shown to normalise and decorrelate glomerular inputs^15, 90, 94, 96, 127, 139–153^.

We quantified how the perceptual weight of each glomerulus depends on how similar its odour responses are to those of other co-active glomeruli. As a first-order proxy for odour-response similarity, we defined a metric for each glomerulus, *d*_glom_, calculated as the mean Euclidean distance between its odour-response spectrum and those of the other glomeruli in the same No-Go pattern (Fig. 3d; Methods). Across reference patterns, perceptual weights varied systematically with *d*_glom_, but not monotonically: glomeruli with highly similar odour tuning (low *d*_glom_) generally carried small weights, glomeruli with the most distinct odour responses (large *d*_glom_) also tended to carry small weights, and the largest weights were typically associated with glomeruli with intermediate *d*_glom_ values (Fig. 3e, Supplementary Fig. 9a). To test whether this relationship reflected genuine statistical dependence, we computed the distance correlation (*D*_corr_) between perceptual weight and *d*_glom_ for every No-Go glomerulus because this metric detects arbitrary non-linear dependencies (Methods). In every mouse, the observed *D*_corr_ values were positive, and exceeded those of shuffled controls, even after accounting for experimental uncertainty (Fig. 3f, Supplementary Fig. 9b, Supplementary Table 4).

These results indicate that perceptual weights and odour responses are statistically related. The perceptual contribution of a glomerulus depends on its odour-response similarity with the co-activated ensemble. However, *d*_glom_ is only one heuristic summary of a potentially complex relationship between odour tuning and perceptual weight. Further, given experimental constraints (Methods), we focused on perturbations of the No-Go pattern despite possible contributions from Go-pattern glomeruli and catch-trial replacements. This motivated us to seek a principled framework relating the odour-response properties of all experimentally accessible glomeruli to behaviour.

### A low-dimensional odour representation predicts perceptual decisions

Our finding that glomerular perceptual weights depend on which other glomeruli are co-active indicates that perception relies on a population code rather than on independent contributions from individual glomeruli. Strikingly, these perceptual weights depend on the structure of glomerular odour responses, even though they are inferred from optogenetic stimulation patterns that do not resemble odour-evoked activity. The low weights assigned to co-tuned glomeruli further suggest that this code discounts redundancy in odour representations. Together, these observations suggest that glomerular activation influences perception through downstream circuitry that is constrained by the statistics of odour responses and remains largely unchanged during learning of our optogenetic pattern discrimination task. However, such compression cannot come at the cost of odour information: mice excel at olfactory discrimination. Thus, the compressed representation should still preserve sufficient detail to distinguish odours. We therefore hypothesised that downstream olfactory circuitry restricts perception to a compressed representation of glomerular activity that reduces redundancy while preserving odour information (Fig. 4a, *top*).

**Figure 4.**
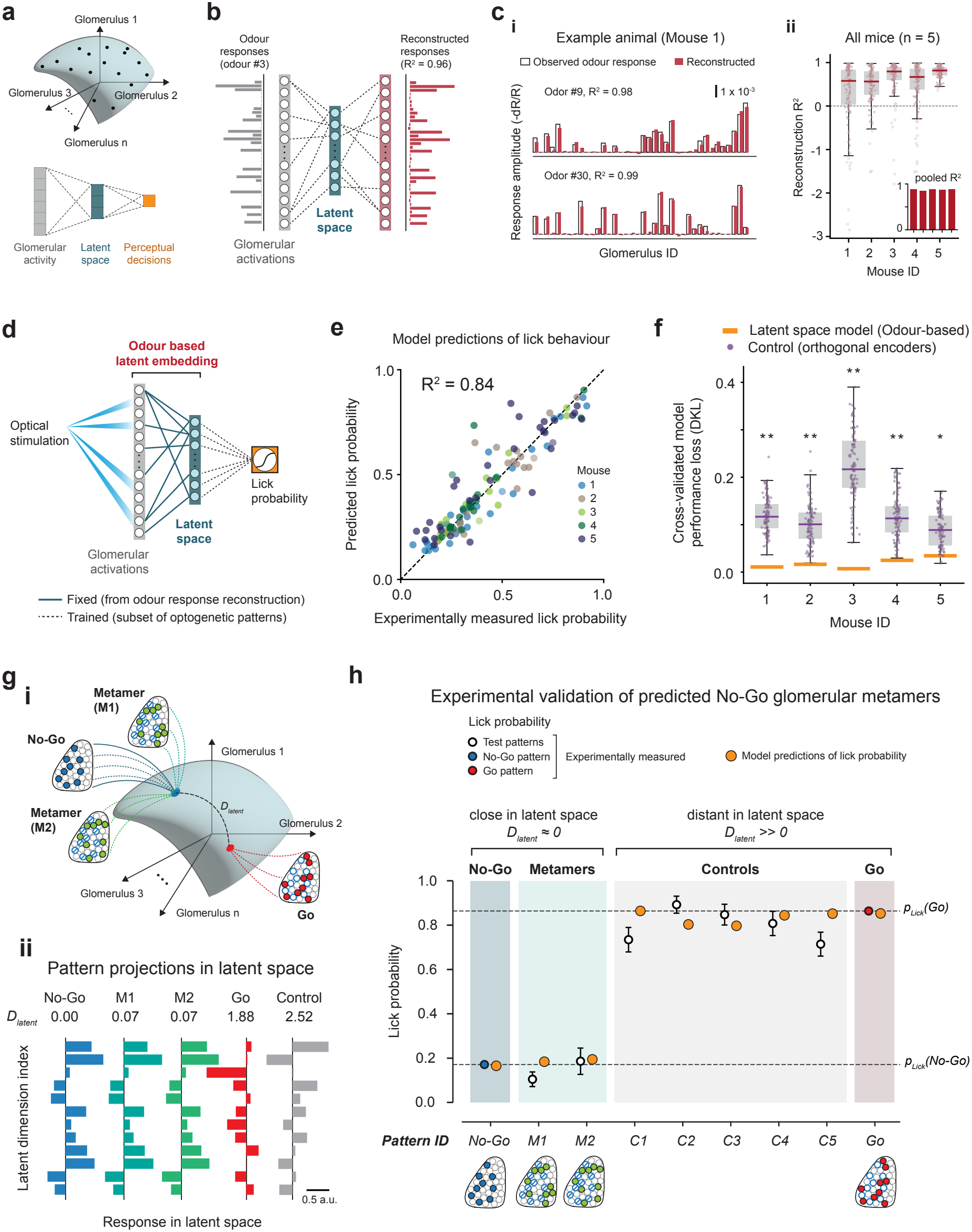
An odour-defined low-dimensional latent space predicts perceptual decisions and glomerular metamers. **a.** (Top) Illustration of the representation of odours in an *n*-dimensional glomerular activity space, where each dimension corresponds to the activity of a single glomerulus. Each odorant is a point in this space, with its projection onto axis *i* indicating the response amplitude of the *i^th^* glomerulus to that odorant. Odour-evoked responses occupy a low-dimensional subspace (light blue) within the full glomerular activity space. (Bottom) Schematic of a three-layer network model that maps glomerular activity onto perceptual decisions. The input layer consists of individual glomeruli. The glomerular layer projects to a low-dimensional latent space, from which perceptual decisions are read out. **b.** A sparse autoencoder for reconstructing glomerular odour responses. We trained an autoencoder with 12 latent dimensions (blue circles) to reconstruct the experimentally-measured responses of glomeruli to 121 monomolecular odorants, imaged before any behavioural training. The autoencoder was trained independently for each mouse, using the odorant responses of all optically accessible glomeruli that exhibited a statistically significant response to at least one odorant in the panel (*∼*50 per mouse; Methods). These included the glomeruli used in the photo-stimulation patterns for that animal. Grey and red bars indicate the measured and reconstructed responses, respectively, across input glomeruli for one example odorant in Mouse #1 (*R*^2^ = 0.96). **c.** Reconstruction performance of the autoencoder across odours and animals. **(i.)** The autoencoder accurately reconstructs glomerular responses to odorants. Reconstructions are shown for two additional example odorants in Mouse #1 (*R*^2^ = 0.98 and 0.99). Empty (black outlines) and red bars indicate measured and reconstructed responses, respectively, across the input glomeruli. **(ii.)** Summary of reconstruction performance across five mice. Each dot represents the reconstruction *R*^2^ value for glomerular responses to each individual odorant. Empty circles denote outliers (Methods). Box and whisker plots show the median *R*^2^ and interquartile range. The inset shows the pooled *R*^2^ values for reconstruction of the complete odour response matrix (121 odours across all glomeruli) in each mouse (mice 1–5: pooled *R*^2^ = 0.89, 0.86, 0.88, 0.88, and 0.89, respectively). **d.** Predicting perceptual decisions for optogenetic glomerular activation patterns using the latent space model. The encoder mapping glomerular activity onto latent representations was held fixed (solid lines) following training on odour response reconstruction as described in (**b**). A second mapping (dashed lines) from latent representations to behavioural readout (lick probability) was then learned using a subset of the optogenetic test patterns (Methods) to predict the lick probabilities for held-out test patterns presented in catch trials. **e.** Summary of model predictions of lick probability for held-out optogenetic test patterns across all expert mice. The latent representations accurately predicted behavioural responses to held-out glomerular activation patterns. The cross-validated predicted lick probabilities are plotted against experimentally observed values for all five mice (mice 1–5: *R*^2^ = 0.92, 0.78, 0.92, 0.67, and 0.81, respectively). Each dot denotes an individual test pattern, with colours indicating different expert mice. Across mice, average *R*^2^ = 0.84. **f.** Assessing the relevance of the odour-based latent space for predicting behavioural responses relative to orthogonal control encoders. The odour-based latent space model outperformed orthogonal control encoders, as indicated by lower Kullback-Leibler Divergence loss (*D*_KL_, Methods). The control encoders were constructed by selecting 12 mutually orthogonal axes that were also orthogonal to the odorant-based latent subspace. Glomerular activation patterns were projected onto these axes, and a separate behavioural readout was trained to predict lick probabilities from the resulting control orthogonal representations. This procedure was repeated 100 times for each mouse. Each point represents the *D*_KL_ loss between predicted and observed lick probabilities for each individual control encoder. Orange horizontal lines indicate the corresponding *D*_KL_ loss obtained using the original odour-based latent representation learned by the autoencoder. The odour-based latent-space model significantly outperformed the orthogonal control encoders (empirical one-sided *p* values for mice 1–5: 0.0099, 0.0099, 0.0099, 0.0099, and 0.0396, respectively). **g.** A low-dimensional olfactory perceptual space predicts the existence of glomerular metamers. **(i)** Illustration of glomerular activation patterns and their projections onto the odour-defined latent space. Due to the reduction in dimensionality, distinct, non-overlapping glomerular activation patterns (M1, M2) can map to the same point in the latent space as the reference No-Go pattern. Such patterns with similar latent representations are predicted to be behaviourally equivalent (metamers) and elicit low lick probabilities, as observed for the No-Go pattern (Methods). Black dashed line indicates the distance between the Go and No-Go pattern in the latent space (*D*_Latent_ = 1.88). Filled circles within glomerular patterns diagrams denote optogenetically activated glomeruli. Blue striked-out circles show No-Go glomeruli that were replaced with other, non-overlapping glomeruli (green circles) in the test patterns. **(ii)** Latent-space representations of optogenetic glomerular activation patterns. The model identified two predicted glomerular metamers (M1, M2) of the No-Go pattern. Each predicted metamer was required to include exactly nine glomeruli and have no overlap with the No-Go pattern. Bars represent the activity along each latent dimension in arbitrary units (a.u.). Colours indicate different glomerular activation patterns: No-Go (blue), No-Go metamers 1 and 2 (teal and green, respectively), Go (red), and an example control non-metamer pattern (grey). Note that the latent representations of the No-Go and its metamers are highly similar, whereas those of the Go and the control patterns differ significantly from the No-Go and from each other. *D*_Latent_ denotes the distance between each pattern and the No-Go pattern in latent space (Methods). **h.** Experimental validation of predicted No-Go glomerular metamers. Lick probabilities are shown for different glomerular photo-stimulation patterns in an expert mouse. Blue and red dots represent experimentally observed lick probabilities for the No-Go and Go patterns, respectively. Empty circles and error bars indicate experimentally observed lick probabilities for test patterns (sample proportion *±* standard error), including the two predicted No-Go metamers (M1, M2) and five control non-metamer patterns (C1–C5). All test patterns in the plot share no glomeruli with the No-Go or the Go-pattern and were presented in randomly interleaved catch trials. While all control test patterns elicited high lick probabilities, the predicted No-Go metamers reliably produced low lick probabilities, similar to those observed for the No-Go reference pattern. Orange dots indicate lick probabilities predicted by the odour-based latent-space model, which closely matched experimental observations across all patterns.

To test this hypothesis, we constructed a three-layer network model that maps glomerular activity onto perceptual decisions, separately for each animal (Fig. 4a, *bottom*). The input layer consists of individual glomeruli optically accessible in our experiments. The glomerular layer projects to a low-dimensional latent space, from which perceptual decisions are read out. According to our hypothesis, the latent space captures a compressed representation of glomerular activity that preserves odour information, while perceptual readout is restricted to this latent space without direct access to individual glomerular activations. We therefore optimised the connections from glomeruli to the latent space using a linear autoencoder^98^ trained to reconstruct glomerular odour responses (Fig. 4b; Methods), with additional constraints promoting sparse and disentangled latent dimensions^99^. This optimisation relied exclusively on the measured odour responses, without access to behavioural data or optogenetic stimulation patterns. Holding these optimised connections fixed, we then fitted a linear readout with a logistic link function to predict lick probability from the latent space representations of the Go, No-Go, and test patterns (Fig. 4d; Methods). Thus, our model has access only to the information contained in the subspace spanned by glomerular odour responses to predict mouse decisions about synthetic stimulation patterns, even though these patterns are not necessarily confined to this subspace.

A latent space with only 12 dimensions was sufficient to reconstruct the odour responses of the dorsal olfactory bulb glomeruli, including those used in the Go, No-Go, and test patterns, with *∼* 90% accuracy (pooled *R*^2^ = 0.89, 0.86, 0.88, 0.88, 0.89 for mice 1 to 5, *∼* 50 odour-responsive glomeruli per mouse, 121 odorants; Fig. 4c, Supplementary Fig. 10, Methods). Thus, the latent space compressed glomerular activity into substantially fewer dimensions than the number of input glomeruli while largely preserving the odour information encoded in their responses.

If perception relies on this latent space, we should be able to predict the mouse perceptual decisions (lick probability) for arbitrary test patterns from their latent coordinates^9, 154^. We thus used leave-one-out cross-validation, fitting the readout on all but one test pattern to predict the lick probability for the held-out test pattern. Across expert mice (*n* = 5), the cross-validated predictions closely matched the observed lick probabilities (*R*^2^ = 0.84 across all test patterns and mice; Fig. 4e). This high prediction accuracy was specific to the latent space spanned by glomerular odour responses: projecting glomerular activity onto random 12-dimensional subspaces orthogonal to the odour-response subspace substantially reduced behavioural prediction accuracy (Fig. 4f; Methods). The natural odour tuning of glomeruli is thus key in defining the relevant low-dimensional latent representation that predicts perceptual decisions.

The high accuracy of these behavioural predictions is non-trivial, because we constructed the latent space from glomerular odour responses alone, measured before task training, and without knowledge of the optogenetic stimulation patterns used in our experiments. Moreover, these stimulation patterns do not resemble natural odour-evoked glomerular activity. Nevertheless, the latent-space model predicted lick probabilities more accurately than the independent glomerular weights model (*R*^2^ = 0.84 versus 0.72, respectively; Fig. 4e and Supplementary Fig. 4d), despite the latter directly fitting the perceptual weight of each No-Go glomerulus. This advantage likely arises because the latent-space model considers not only which No-Go glomeruli were removed, but also which glomeruli were substituted in, since both sets determine the latent representation. Indeed, by marginalising over all possible substitutions, the latent-space model recapitulated the unequal weights of individual No-Go glomeruli estimated by the independent weights model (Supplementary Fig. 11a,b; Methods). These results support our hypothesis that olfactory perception accesses a low-dimensional latent space defined by natural glomerular odour responses, which contains sufficient information to predict perceptual similarity even for previously unseen patterns of receptor activation.

### Designing and testing optogenetic glomerular metamers

In support of our hypothesis, we showed that perceptual decisions about synthetic olfactory stimuli rely on a low-dimensional latent space defined by glomerular odour responses. This hypothesis makes a strong prediction: since the latent space has fewer dimensions than the glomerular input space, there exist distinct glomerular activation patterns that map onto the same latent coordinates (Fig. 4g-i). If perception indeed relies on this low-dimensional representation, these distinct input patterns should be perceptually indistinguishable, even if they activate no receptors in common. Such physically distinct but perceptually indistinguishable stimuli are called metamers^155–161^. Thus, our hypothesis predicts the existence of glomerular metamers.

To test this prediction experimentally, we searched for metamers of the No-Go pattern. In our model, glomerular inputs project linearly onto the latent space. Hence, any glomerular pattern has, in principle, infinitely many metamers: adding to it any pattern that is orthogonal to the latent space leaves its latent coordinates unchanged, yielding a distinct, yet perceptually indistinguishable pattern. We, however, restricted the search for No-Go metamers to patterns of nine glomeruli, the same number as in all other stimulation patterns. Additionally, we required that predicted metamers shared no glomeruli with the No-Go patterns to ensure that the behavioural responses could not be attributed to previously learned associations with individual glomeruli. In one expert mouse, we identified two predicted No-Go pattern metamers that satisfied these constraints (Fig. 4g-ii, Supplementary Fig. 12a; Methods).

We presented these predicted No-Go metamers to the mouse to test whether it perceived them as similar to the No-Go pattern and consequently withheld licking. Withholding licking provides a stringent test of perceptual similarity in our task. Expert mice were highly sensitive to small deviations from the No-Go pattern, changing their lick probability even for single-glomerulus substitutions (Fig. 2a-i). Moreover, they licked with high probability to randomly selected nine-glomerulus patterns that had no overlap with the No-Go or Go patterns (Supplementary Fig. 3c), as well as for a blank stimulus (Supplementary Fig. 12b, Methods), indicating that mice lick in response to a broad range of stimuli distinct from the No-Go pattern. Thus, withholding licking in response to a test pattern that shares no glomeruli with the No-Go pattern would provide strong evidence of perceptual similarity.

When presented with the predicted No-Go metamers, the mouse reliably withheld licking, with lick probabilities as low as for the No-Go pattern itself and closely matching the model predictions (predicted versus measured lick probability: 0.11 *±* 0.03 versus 0.18 for metamer 1, and 0.19 *±* 0.06 versus 0.19 for metamer 2; Fig. 4h). The model’s predictions also held in the opposite direction: non-overlapping nine-glomerulus patterns that mapped far from the No-Go pattern in the latent space elicited high lick probabilities, as predicted (Fig. 4h). We investigated whether the behavioural equivalence of the metamers to the No-Go pattern simply resulted from including glomeruli that individually resembled those of the No-Go pattern in their odour responses. The similarity of odour responses between individual metamer glomeruli and their closest No-Go counterparts varied widely, and the No-Go glomeruli with the highest perceptual weights had no close matches in either metamer (Supplementary Fig. 12c). Thus, behavioural equivalence did not arise from glomerulus-by-glomerulus substitution, but from the convergence of entire activation patterns onto the same latent representation as the No-Go reference. These results show that activity patterns with no receptors in common can be perceptually equivalent. Guided only by a low-dimensional representation derived from glomerular odour responses, we identified glomerular metamers that mice treated as indistinguishable from the learned No-Go pattern.

As in any Go/No-Go task, our readout is a behavioural decision rather than a direct report of perceptual identity. Thus, we cannot conclude that these patterns are perceptually identical. Mice may discriminate them with additional training. Further, the decision boundary governing licking may not correspond exactly to the animal’s perceptual threshold, or just-noticeable difference, between stimuli. Nonetheless, we explicitly designed our task to be sensitive to small perceptual differences with high statistical power. Although this task involved a binary behavioural response (lick/no lick), we used test patterns deviating from the No-Go along tens of distinct directions, allowing us to assess perceptual similarity across a high-dimensional input space. Given these precise estimates of perceptual similarity over a high-dimensional input space, we use the term “glomerular metamers” operationally, to refer to non-overlapping patterns that are indistinguishable within the resolution of our behavioural assay.

Overall, our results show that a low-dimensional representation derived solely from glomerular odour responses determines perceptual similarity between olfactory stimuli. The latent-space model not only accurately predicted behavioural responses to novel activation patterns, but also enabled us to design glomerular metamers and validate them experimentally.

## Discussion

Our results link molecularly defined olfactory inputs to perceptual decisions. Combining functional mapping of glomerular odour responses, patterned optogenetic manipulation of individual glomeruli, and quantitative behavioural analysis, we show that olfactory percepts are not determined simply by the identity of activated odorant receptors or by the degree of overlap between their sensory representations. Instead, the contribution of individual glomeruli depends on the overall pattern composition, reflecting the statistical structure of odour responses across co-activated glomeruli.

Our experimental paradigm enabled us to precisely control glomerular activation patterns and assess their impact on perceptual decisions (Fig. 1). Within each reference input pattern, a small subset of glomeruli exerted disproportionately large effects on perceptual decisions, whereas others had little measurable impact (Fig. 2). These perceptual weights were not determined solely by the odorant receptors expressed by these glomeruli. The same glomerulus could contribute strongly in one pattern and weakly in another, indicating that perceptual importance emerges from interactions among co-active sensory channels rather than from molecular identity alone (Fig. 3). A low-dimensional latent space learned only from glomerular odour tuning was sufficient to accurately reconstruct odour responses and predict behavioural decisions for held-out optogenetic stimulation patterns. Using this space, we designed metamer stimuli aimed at matching the perceptual identity of the reference pattern. These novel, non-overlapping glomerular patterns elicited the behavioural response that was uniquely associated with the learned No-Go pattern (Fig. 4). Together, these findings indicate that olfactory circuits transform diverse receptor activation patterns into a structured, low-dimensional space that preserves odour information while discarding redundancy in odour representation.

## Patterned optogenetic stimulation reveals the contribution of individual glomeruli to perception

A central challenge in linking sensory representations to perception is separating the contribution of individual stimulus features when natural stimuli activate many channels simultaneously. In olfaction, this is particularly difficult, because odorants generate distributed receptor activation patterns whose individual components cannot be easily isolated or controlled independently. Patterned optogenetic stimulation of the olfactory bulb bypasses this hurdle, and has been successfully used to investigate various aspects of olfactory processing and perceptual discrimination^68, 71, 74, 94, 96, 105, 162^. To understand how individual glomeruli shape perception, we combined DLP projector-based patterned stimulation with anatomical reconstruction to precisely activate identified glomeruli and measure their impact on perceptual decisions (Fig. 1c, Supplementary Fig. 1, Supplementary Fig. 2). We also characterised the natural odour tuning of these glomeruli in the same animals (Fig. 1e). This approach allowed us to replace individual components of a learned pattern, relate the resulting behavioural changes to glomerular identity, anatomical location and odour tuning, and directly test competing models of olfactory coding.

Our aim was to isolate the contribution of glomerular (OR) identity to perception. We therefore held timing and intensity constant: all glomeruli in a pattern were activated synchronously and at the same light power, placing them on an equal footing. Yet, we found that their perceptual weights were unequal (Fig. 2d). Furthermore, the weight and even relative ranking of given glomeruli (ORs) differed markedly across patterns, depending on which other glomeruli were simultaneously activated (Fig. 3b, Supplementary Fig. 7a). Thus, even with timing and intensity matched, identity and pattern context were sufficient to produce unequal perceptual weights. Because these weights tracked the similarity in odour tuning among co-active glomeruli (Fig. 3e,f; Supplementary Fig. 9), they are likely set by circuit mechanisms shaped by odour statistics.

Natural odours do not offer such equal footing: glomeruli differ in both the timing and the intensity of their responses. How the weights we measured extend to these conditions remains to be determined. A study that optogenetically activated sets of glomeruli in a temporal sequence found that earlier-activated inputs carried greater perceptual influence when mice discriminated a target sequence from other sequences^74^. However, the identity of early-activated inputs carried enough information to identify the target sequence. Thus, greater influence of early inputs on behaviour may reflect their timing, receptor identity, or both. It is therefore difficult to assess the extent to which early-activated glomeruli are intrinsically privileged in shaping perception, and how timing may interact with the identity effects we describe. If perceptual weights are indeed shaped by network connectivity that reflects natural odour tuning, then timing, intensity and identity may in fact be intertwined. The same underlying circuit mechanisms, such as lateral inhibition and normalisation, could also make some high-weight glomeruli early or strong responders. Systematically quantifying the perceptual impact of timing, intensity and identity requires a factorial design in which the weights of the same identified glomeruli are compared under synchronous and staggered activation, across matched or varied stimulation intensities – a substantially larger undertaking than the experiments reported here.

## Perceptual weights depend on activity patterns rather than receptor identity alone

Our findings refine two major views of olfactory perception. The glomerular overlap hypothesis proposes that perceptual similarity depends primarily on the fraction of receptors activated in common^45, 48–52^, whereas the labelled-line hypothesis emphasises privileged contributions from specific receptor-defined channels^59–63^. Our results suggest that neither view is sufficient. At a coarse level, overlap matters: replacing more glomeruli in a learned pattern *generally* produces larger behavioural changes. However, patterns with identical overlap can produce markedly different outcomes depending on *which* glomeruli are replaced (Fig. 2, Supplementary Fig. 4). Alas, individual receptor channels do not appear to carry fixed perceptual weights either. Functional identification of corresponding receptor-defined glomeruli in different reference patterns across animals showed that the same glomerulus had different behavioural influence depending on which other glomeruli were co-active (Fig. 3, Supplementary Fig. 7). This contextual, pattern-dependent weighting of glomeruli may allow downstream circuits to preserve odour information from diverse receptor types, while emphasising inputs that are most informative for a given stimulus.

Some considerations limit the scope of these conclusions. Training a single animal on multiple independent No-Go reference patterns could introduce interference between learned associations. We thus compared functionally matched, receptor-defined glomeruli across animals rather than testing the same glomerulus across patterns within one mouse. This conservative approach leaves open whether within-animal comparisons might reveal additional structure. Further, our findings do not rule out that some glomeruli, beyond those we sampled, are associated with hard-wired downstream connectivity (e.g., focal, narrowly projecting mitral and tufted cells)^75^ and act as labelled lines with fixed perceptual weights. Trace amine-associated receptors (TAARs), for example, detect ethologically salient odours and have been shown to drive innate attraction or avoidance^62, 63, 163, 164^. Finally, while we sampled a sizeable fraction of the optically accessible glomeruli, our explorations were limited to the dorsal surface of the bulb. Although it is reasonable to assume that glomeruli on the medial^165^ and ventral aspects of the bulb follow similar rules, the generality of our findings across the olfactory bulb remains to be tested experimentally.

## Efficient coding and the emergence of structured olfactory representations

What determines the pattern-dependent perceptual weights of glomeruli? They could emerge stochastically through learning, or instead be constrained by the statistical organisation of odour representations and the connectivity of downstream circuits. Our results favour the latter. Perceptual weights depended on how distinct the odour tuning of a glomerulus was compared to other co-active glomeruli within a pattern. Highly redundant glomeruli were generally less influential (Fig. 3). This phenomenon is consistent with algorithms that minimise redundancy and maximise information at the population level, resembling efficient coding principles described across sensory systems^2, 90, 96, 127–139^. Several circuit mechanisms along the olfactory stream could implement such a transformation^15, 94, 97, 146, 166, 167^. Within the olfactory bulb, reciprocal inhibition among similarly tuned glomeruli via local interneurons could normalise inputs and dampen their perceptual influence^80, 94^. Likewise, structured bulb-to-cortex projections^75^ could allow for convergence of similarly tuned glomerular outputs onto shared downstream targets, reducing the contribution of redundant input channels to perceptual decisions.

While similarly tuned glomeruli carried low weights, the relationship between similarity in odour tuning and glomerular weights was not monotonic (Fig. 3e, Supplementary Fig. 9). Glomeruli that were highly distinct from the rest also tended to have lower perceptual impact. The largest weights were concentrated in glomeruli with intermediate levels of odour-response similarity. These observations extend beyond classical efficient coding ideas, which typically predict that uniquely tuned inputs should carry the largest weight. One possibility is that highly distinct inputs are not effectively integrated into the same representational structures as the rest of the activity pattern (e.g., attractors in the downstream circuits), and are instead treated as outliers with reduced perceptual influence. This relationship is consistent with a Gestalt-like perceptual organisation in which an element’s influence depends on how well it relates to the ensemble as a whole^168–174^.

## A low-dimensional perceptual space and glomerular metamers

Our results speak directly to a long-standing question about the representational basis of olfaction: whether perception preserves the high dimensionality of receptor activity, or instead collapses onto a compact, behaviourally relevant manifold. The former view is associated with models in which distributed receptor activation provides an unbiased, near-random encoding of the enormous molecular space^4, 10, 32–35^. Our results favour the latter view^7–9, 35, 39, 40^: a latent space of about a dozen dimensions, far fewer than the receptor types we sampled, was sufficient to predict behavioural decisions across held-out glomerular patterns (Fig. 4d-f). The estimated number of perceptually accessible dimensions is contingent on the size of our odorant panel and the number of sampled glomeruli and may increase as more odorants and glomeruli are included. Nevertheless, the compression itself reflects the redundancy among glomerular responses and is likely to remain well below the number of sampled glomeruli and odorants. This reduced dimensionality is not imposed by the behavioural task since the latent space was identified solely from glomerular odour responses measured prior to any behavioural training, with no access to the stimulation patterns or the animals’ choices. Because glomerular (OR) types are reproducible across individuals^13, 15, 43, 114, 115, 125^, they provide a stable substrate on which structured downstream connectivity^75^ could implement a shared low-dimensional representation. This does not imply that the high dimensionality of receptor activity is functionally irrelevant. Rather, it suggests that the space of distinguishable percepts is smaller than the number of different receptor types. Receptor diversity may serve roles our behavioural assay did not test, such as broadening the range of detectable molecules and supporting robustness to environmental variation.

We identified the latent space solely from the odour-response statistics, without access to behavioural data or knowledge of the optogenetic patterns used in testing (Fig. 4a-c). Yet, representations of stimuli within this space provided a basis for predicting expert animals’ decisions to novel stimulation patterns (Fig. 4d-f). A litmus test of this model was the successful design of glomerular metamers: patterns sharing no glomeruli with the learned reference stimulus that mice nonetheless treated as perceptually equivalent to the No-Go pattern (Fig. 4g,h). In principle, this framework can predict how similar any pattern composed of the glomeruli in our analysis is to the reference stimulus. By using odour-evoked activity patterns to guide the search, our approach turns a potential brute-force screening for perceptually similar olfactory stimuli into a quantitative stimulus design problem. It complements previous methods that predict odorant similarity from physico-chemical or semantic descriptors^39, 100, 157, 166^ and capitalises on a solution that evolution has already found: the tuning of olfactory receptors to natural odours. Combined with machine-learning approaches for predicting the odorant-binding properties of individual receptors, this strategy could enable replacing expensive, toxic molecules with safer, cost-effective and more sustainable alternatives that evoke the same scent with broad applications ranging from flavour and fragrance design to medical diagnostics.

This framework may also help resolve another puzzle in olfaction: structurally similar molecules can smell very different, while distinct molecules can sometimes smell remarkably similar^175^. Perceptual similarity need not follow from molecular structure because odour molecules are first converted into distributed receptor activation patterns which neural circuits then remap onto the latent space. This remapping can turn a small change in receptor activation into a large shift in the latent space, and hence a large perceptual difference. Conversely, it can bring distinct receptor activation patterns to nearby regions in the latent space, yielding similar percepts.

In summary, our results reveal a principle by which olfactory circuits transform molecularly defined sensory inputs into structured perceptual representations. Our work causally links receptor-defined activity to behavioural decisions and demonstrates that a compact latent space predicts responses to previously unseen glomerular patterns, thus establishing a representational basis for olfaction. This basis is analogous in kind, if not in form, to the low-dimensional bases that have long informed our understanding of other senses. These findings open paths for understanding the substrates of olfactory perception, from determining the relevant stimulus features to mapping the dimensionality and geometry of the perceptual space. On the practical side, identifying glomerular metamers is a first step to finding perceptually similar odorants, that is, olfactory metamers. Together with machine-learning approaches, it will contribute to digitising olfaction^7, 9, 39, 100, 157^. Future work combining sequencing of odorant receptors with connectivity mapping, optogenetic and natural odorant stimulation and circuit-level recordings will reveal the circuit mechanisms that transform glomerular inputs into percepts and actions.

## Methods

### Mice

We used *>* 12 week old male and female genetically engineered mice. For the behavioral analysis, photo-stimulation and imaging experiments, we included data from 5 OMP-Cre x ReaChR-mCitrine and 12 OMP-Cre x ReaChR x Thy1GCaMP6s animals. In addition, 5 OMP-Cre ReaChR-mCitrine mice were used in preliminary experiments while optimizing the photo-stimulation and training protocols used in the Go/No-Go task.

### Surgical procedures

Mice were injected with NSAID Meloxicam 0.5 mg/Kg (Metacam®, Boehringer Ingelheim, Germany) 24 h prior to the surgical procedure, at the onset of surgery, and for at least 3 days after each surgical procedure. Depending on recovery progression, NSAID treatment continued until full recovery, which typically occurred within 3 to 5 days post-surgery. For head bar and chronic window implantation procedures, mice were anesthetized with a ketamine/xylazine (100 mg/kg–10 mg/kg) cocktail, and their eyes were protected with an ophthalmic ointment (Puralube®, Dechra Veterinary, UK). Respiratory rate, heart rate, and the absence of pain reflexes were monitored throughout the procedure. Temperature was maintained at 37^deg^C using a heating pad (FST TR-200, Fine Science Tools, US). To expose the dorsal surface of the olfactory bulb (OB) for chronic imaging, a small craniotomy was made over both hemibulbs, using a biopsy punch^176^. We thinned the skull with a high-speed dental drill (H.MH-170, Foredom, US), removing a small portion of the bone completely. A 3-mm glass coverslip (CS-3R, Warner Instruments, US) was placed on top and sealed in place with cyanoacrylate adhesive (Vetbond, 3M, US; cat. no. 1469SB; and Krazy Glue, US) and further reinforced with dental acrylic (Lang Dental, USA). A custom-built Titanium head-bar was cemented on the skull near the lambda suture as previously described^89, 94, 142, 143^. All animals were monitored postoperatively for clinical signs of pain, abnormal discomfort, bacterial infection, nutrition and hydration level, and inflammation. Following surgery, mice were monitored to ensure they resumed normal feeding and drinking behaviour. All animal procedures conformed to NIH guidelines and were approved by the Animal Care and Use Committee of Cold Spring Harbor Laboratory.

### Patterned photo-stimulation of glomeruli

We designed and projected glomerular activation patterns of choice in awake head-fixed mice expressing an opsin (ReaChR)^106^ in all mature olfactory sensory neurons (OMP-Cre x floxed-ReaChR-mCitrine)^97, 107^. We used a custom-built optical setup that combined DLP projector-based photo-stimulation and widefield optical imaging (Fig. 1c). Two SLR lenses (objective - Voigtländer, Nokton 35 mm FL, f/1.2 and tube lens - Nikkor 105 mm FL, f/2.0, AF) were coupled front to front and appended to an emission filter (Chroma, HQ510LP, US) forming a macroscope. This was used to image the olfactory bulb onto the CCD chip of a camera (Vosskuhler 1300-QF, Germany) with an effective pixel size at the sample of 2.3 x 2.9 µm (A-P x M-L). Photo-stimulation was integrated into the same setup using a dichroic mirror (Chroma 530dcxr, round, 2-inch diameter, US). Patterns were projected using a modified DLP projector (LightSpeed Design DepthQ 360, US) paired with a blue excitation filter (F, Edmund Industrial Optics, NT52-532, US). A single-lens reflex (SLR) photo lens (L1, Nikor 50 mm, f/1.4, AF, Japan) was placed in front of the projector and coupled to an achromatic doublet (L2, Thorlabs, AC508-150-A1, focal length, FL = 150 mm, US) positioned so as to project the stimulus image at infinity. The imaged was focused on the olfactory bulb using the same lens that functioned as the macroscope objective. One pixel of the projected DLP image corresponded to 4.4 x 4.6 µm at the sample. In addition, a digitally gated shutter (Uniblitz VS14, US) was inserted in the photo-stimulation path to allow for fast temporal control of stimulation timing. The image of the circular aperture of the shutter determined the actual field-of-view available for photo-stimulation within the rectangular imaging field-of-view (*∼*2,200 *×* 2,800 µm).

#### Optical calibration and alignment

We measured the lateral resolution of the DLP projector-based photo-stimulation by projecting circular spots of nominal diameter (5 µm) across the field of stimulation and imaging the resulting fluorescence intensity profiles on a thin fluorescein sample. Photo-stimulation resolution was calculated as the averaged full width at half maximum (FWHM) of the normalized fluorescence intensity along a line passing through the center of each spot (Supplementary Fig. 1a-i, FWHM = 8.51 *±* 0.34 µm, mean *±* sem, n = 12 spots). Lateral resolution of the widefield imaging setup (point spread function, PSF) was measured by imaging fluorescent microbeads (nominal diameter = 1.1 µm) across the field of view. Optical imaging resolution was calculated as the average full width at half maximum (FWHM) of the normalized fluorescence intensity line profile across individual beads (Supplementary Fig. 1a-ii, FWHM = 4.80 *±* 0.02 µm, mean *±* sem, n = 180 beads). To ensure flat and precise photo-stimulation probability across the field, we characterized and corrected for spatial differences in intensity and location of photo-stimulation spots across the field of view (Supplementary Fig. 1b). We scanned a spot (approximately 64 x 64 µm), displacing it in steps of *∼*64 µm across the field of view.

For each projected spot location, we measured the total light power in the sample plane using a power meter (PM100D, Thorlabs, Germany; S120C Si sensor, Thorlabs, Germany). We corrected for the observed inhomogeneities in light power (Supplementary Fig. 1b-i) arising from the Gaussian profile of DLP-modulated photo-stimulation and aberrations along the optical path by applying an inverse correction factor to obtain a flat illumination profile across the field of stimulation (Supplementary Fig. 1b-i). We also measured and corrected for spatial distortions in targeted photo-stimulation locations across the field using a similar strategy. To this end, we imaged a dense collection of fluorescent beads in the sample plane and designed photo-stimulation masks targeting one bead at a time across the field of view. We calculated the targeting error as the difference between the actual location of the targeted bead and the centroid of the photo-stimulation spot (resultant fluorescence in the sample) visualized through the same widefield optics. As in the case of photo-stimulation intensity, we applied a correction factor to minimize the targeting error across the field of stimulation. Post-correction, the optical targeting error varied across the effective field of stimulation (*∼*2,200 *×* 2,800 µm), but remained at all times *<* 6 µm (Supplementary Fig. 1b-ii).

#### Glomerular light masks

To design glomerular light masks for DLP photo-stimulation, we first obtained glomerular contours using two-photon imaging. For each animal post-recovery, we tessellated the dorsal aspect of the OB and stitched together a 3D reconstruction of the glomerular layer by taking two-photon z-stacks of the baseline mCitrine fluorescence at high resolution (Fig. 1d). We performed semi-automated segmentation of the reconstructed glomeruli^177^ to obtain 2D glomerular outlines. Using blood vasculature as reference points, we cross-registered the two-photon fields of view to the widefield image and the DLP field of stimulation. We accordingly re-scaled the glomerular outlines and generated light masks for glomerular stimulation via the DLP projector. To ensure precise photo-stimulation of the same glomerular patterns across behavioural sessions, we used a multi-step alignment procedure: a standardized custom-made holder apparatus (CSHL machine shop), blood vessels as fiducial marks for coarse positioning, and finer alignment based on glomerular positions identified from measuring responses to a set of five control odorants before the start of each behaviour session. We verified that our alignment procedure led to precise targeting of glomeruli across behavioural sessions (*<* 7 µm error, Supplementary Fig. 1c).

#### Calibration of photo-stimulation parameters to obtain single-glomerulus resolution

To precisely characterize the spatial specificity of our photo-stimulation (Supplementary Fig. 2), we used an analogous custom-built setup which combined one-photon patterned illumination via a digital micro-mirror device chip, DMD (DMD 0.7” XGA VIS, Vialux GmbH, Germany; 1024 x 768 pixels, 13.68 µm micromirror pitch which was rendered as a 2.4 µm photo-stimulation pixel at the sample) with two-photon imaging (also detailed in a technical report^97^). We calibrated the stimulation light intensity to enable single-glomerulus specificity, i.e., photo-stimulation of OSNs within the targeted glomerulus, while minimizing spurious excitation of passing-by OSN axons that terminate in neighboring glomeruli. To this end, we used mice that expressed ReaChR in the olfactory sensory neurons and the calcium indicator GCaMP6s in mitral and tufted cells (OMP-Cre x ReaChr x Thy1-GCaMP6s). We alternated (strobed) between photo-stimulating OSN axon terminals and monitoring GCaMP responses in the postsynaptic mitral/tufted dendritic tufts in the glomerular layer (same axial optical plane) via two-photon imaging (Supplementary Fig. 2a). Photo-stimulation induced rapid and reliable changes in fluorescence. For each photo-stimulation mask, we constructed a two-dimensional light activation map (2DLAM) at subglomerular resolution (40 x 40 grid of 7.2 µm pixels, Supplementary Fig. 2c-f). We tested a range of light intensities (15-to-2 mW/mm², 122 glomeruli, 21 FOVs) and identified stimulation parameters that reliably activated targeted glomeruli with no detectable responses outside the targeted glomerular boundaries. For the behaviour experiments reported here, we used a light intensity of *∼*5 mW/mm² that resulted in *>* 95% on average specificity in stimulating the targeted glomeruli (Supplementary Fig. 2g,h).

### Odorant stimulation

A custom odor delivery machine was used to automatically deliver up to 150 stimuli through digitally controlled solenoid valves (AL4124 24 VDC, Industrial Automation Components, US) as described previously^89, 143^. Chemicals were obtained from Sigma and International Flavors and Fragrances; 121 odorants were diluted 1:100 in mineral oil (or used undiluted when solid) and placed in blood collection tubes (Vacutainer, no. 366431, US) loaded onto a custom-made rack and sealed with a perforated rubber septum that circumscribed two blunt-end needles (McmasterCarr, no. 75165A754, US). All stimuli were nominally monomolecular compounds. Fresh air was pumped into each tube via one needle by opening the corresponding solenoid valve. The odorised air stream exited the tube through the other needle and was delivered at *∼*1 L/min via Teflon-coated tubing to the animal’s snout after an additional 1:1 dilution with clean air. A 4-way shuttle valve was used to toggle between the odorised air stream and a flow-rate-matched clean air line. The concentration of the odours delivered to the mouse was measured using a photo-ionization device (PID; Aurora Scientific, Canada) and found to range between *∼*0.05 and 1% saturated vapour pressure^89, 143^. The same PID was used to determine the time course of the odour waveform and the reliability of odour stimulation. A list of odours used in our experiments is provided in Supplementary Table 5.

### Intrinsic optical imaging of glomerular odour responses

We used digitally-controlled light-emitting diode arrays (Roithner Laser Technik, Austria) to illuminate the olfactory bulb with far-red light (780 nm) to image intrinsic optical signals on the dorsal olfactory bulb surface. Intrinsic optical imaging has been established as a good proxy for presynaptic olfactory sensory neuron (OSN) activity within glomeruli^43, 89, 108, 109^. We chose intrinsic optical imaging to read out glomerular activity, since co-expression of GCaMP and ReaChR in olfactory sensory neurons proved technically challenging for us. Specifically, despite setting up crosses to ensure that 50% of offspring are double positive, we could not identify viable mice co-expressing both transgenes simultaneously in our litters.

#### Data acquisition

We acquired frames at 25 Hz (Vosskuhler, 1300-QF CCD camera). In each trial, we presented 14 s of clean air followed by 28 s of odour delivery. The inter-stimulus interval was at least 60 s and included active cleaning of the odorised air delivery lines. Each stimulus was presented at least three times, randomly interleaved with other odour trials. Data were obtained from 5 awake mice in response to a panel of 121 monomolecular odorants.

#### Response detection and processing

For each odour, a ratio image was computed by dividing the average image during odor exposure by the image during the preceding air exposure. Signals were averaged further over trials with the same odour. The ratio image was spatially band-pass filtered to remove contamination from large-scale haemodynamic signals using Gaussian kernels with standard deviations of approximately 11 µm and 264 µm, respectively. Delivery of an odour produced spots in the filtered ratio image that corresponded to the activation of individual glomeruli. The response strength of the glomerulus to any given odour was quantified as the normalized change in reflectance (-dR/R) averaged across repeats. Regions of interest (ROIs) were chosen, and response strength was calculated by averaging over all the pixels in each ROI. Odour response spectra (ORS) were constructed using significant responses detected within ROIs, as also described elsewhere^43, 89^. To determine a significance threshold for these responses, we estimated the distribution of signal amplitudes expected from two independent sources of noise: residual odorant contamination and intrinsic signal fluctuations unrelated to odorant-evoked activity, such as those arising from vascular activity. The former was estimated from glomerular responses during air-only trials delivered using the same odour delivery machine. The latter was estimated from control ROIs placed over non-responsive regions of the dorsal bulb (for example, overlying bone) and processed identically to glomerular ROIs. Assuming that both noise sources followed approximately zero-mean Gaussian distributions, we combined their variances to obtain the expected distribution of noise amplitudes. For each animal, we then selected a threshold that rejected *>* 90% of this distribution after baseline offset correction. The resulting thresholds ranged from approximately 0.0004 to 0.0014 across animals, accounting for inter-animal differences in noise amplitude. Responses below threshold were set to zero.

### Multiphoton imaging

For two photon imaging, we used a Chameleon Ultra II Ti:Sapphire femtosecond pulsed laser (Coherent, US) and a custom-built multiphoton microscope. The scanning system projected the incident laser beam tuned at 910 nm through a scan lens and tube lens to backfill the aperture of a Nikon 16X, 0.8 NA objective. The shortest possible optical path was used to bring the laser onto a resonant scanning head (12 kHz, High Stability 8315K - CRS-12 Set, Cambridge Technologies, US). Signals were acquired using a GaAsP PMT (H10770PB-40, Hamamatsu, Japan), amplified, filtered (DHPCA-100, Femto, Germany) and digitised at 200 MHz (NI PXIe-7966R FPGA Module, NI5772 Digitizer Adapter Module, National Instruments, US). During a typical imaging session, animals were head-fixed under the two photon microscope, and habituated to the sound of the scanning galvos (45 min). Laser power was minimized to avoid bleaching and any potential damage to the olfactory bulb.

### Behavioural training

Mice were housed in 16.6 cubic dm cages (30.5 cm x 30.5 cm x 17.8 cm) with enrichment material (running wheels, semitransparent huts, plastic stick chews, wood chew blocks, plastic lofts, and nesting discs) in a room on a reversed light/dark cycle. Mice were water-restricted ensuring that their weight is maintained within 85% of their original body weight, and behavioural experiments began after at least 14 days of post-surgery recovery. Mice were habituated to head fixation and the behavioural setup prior to any training.

#### Initial training and behavioural shaping

During the first 1-2 training sessions, animals were trained to lick and collect water from a spout. Once they did this comfortably, Go and No-Go optogenetic stimulation pattern were introduced, and trials were randomly assigned as Go or No-Go (*p* = 0.50). Mice were trained to report the presence of the Go stimulus by licking the spout in front of their mouth, upon which they received a small water reward (*∼*3.5 µL, Hit trials). Conversely, following the presentation of a No-Go stimulus, mice were trained to refrain from licking (Correct Rejections) during the full duration of the response report period (1 s). To increase discriminability of the behavioural readout, at least two rapid, consecutive licks were required to trigger the reward delivery during a Go trial, but only one lick was enough to count as a False Alarm during a No-Go trial and trigger negative reinforcement. Incorrect trials (False Alarms and Misses) were discouraged by lack of reward; In addition, for False Alarm trials, a time-out period (20 s) to the regular inter-trial interval (ITI, 4s) as well as a 500-ms-long *∼*35 dB white-noise sound was used. The white noise signal intensity was kept to a minimum; its purpose was not to negatively reinforce the animal, but to saliently signal incorrect licking throughout all training and data collection stages. In addition, during the initial training stages, we sometimes used a mild air-puff (500-ms-long, *<* 800% sccm, *∼*8 cm away) to the face to prevent repetitive, reflexive licking. After the initial introduction of the Go and No-Go stimuli, and before the data collection for test patterns was started, we shaped the behaviour to minimize behavioural biases by modulating trial occurrences pseudorandomly. To prevent habituation of behavioural responses, at first no more than 3 consecutive trials of the same category were presented. Repetitive behavioural responses (licking for all stimuli or constant misses) were discouraged by repeated presentation of the trial type that was discriminated incorrectly, or by providing free water rewards if animals were unmotivated to lick.

#### A framework to assess perceptual similarity of synthetic glomerular patterns

Mice readily learned to discriminate between the Go and the No-Go stimulation patterns across *∼*14 sessions, reaching higher than 85% accuracy, which we defined as expert behavioural performance. Once mice reached this expert performance, we eliminated free rewards and created balanced, random Go versus No-Go trial sequences. At this point, we introduced catch trials (*∼*7% of total trials) where we presented stimuli other than the Go and No-Go patterns (i.e. test patterns). Catch trials were not reinforced: they were neither rewarded nor penalized irrespective of whether the animal responded by licking or not. These allowed us to utilize the animal’s behavioural response as a proxy for the perceived similarity of the test pattern to the learned stimulation patterns. In these catch trials, even a single lick during the response period was considered a “Lick” response. A catch trial was counted as a “No lick” response only if the animal refrained from licking during the entire response period (1 s).

Importantly, all test patterns were generated by substituting one or more glomeruli in the No-Go pattern with other glomeruli that were not shared with the Go-pattern either (Fig. 1g). Thus our task design used the No-Go pattern as the reference stimulus for all subjects. This was an done to ensure a high-fidelity readout of the perceptual similarity to the No-Go stimulation pattern: water-restricted mice have a strong default drive to lick for water when presented with patterns for which no behavioural rule was reinforced (Supplementary Fig. 3c). Correctly responding to the No-Go pattern requires mice to counter this strong drive, and learn to refrain from licking. Consequently, mice suppress licks only when they are highly confident that the stimulus is the No-Go reference and generally err towards licking for a broad range of stimuli that are distinct from the No-Go pattern. A lack of licks for a test pattern thus provides a strong indication of its perceptual similarity to the No-Go reference pattern. In contrast, using the Go stimulation pattern as a reference leads to ambiguity in interpreting the behavioural response, since a high-lick rate could reflect either similarity to the Go reference pattern or just the default thirst-driven urge to lick.

#### Behavioural setup and basic task parameters

Each trial began with the presentation of a stimulus pattern by opening the mechanical shutter. Stimulus patterns were presented for 500 ms (Supplementary Fig. 3a) after which the shutter was closed. In each pattern, glomeruli were photo-stimulated synchronously. Sniffing was monitored in all behavioural sessions using a mass airflow sensor (Honeywell AWM3300V, US) paired with a custom-amplification circuit. Stimulus presentation was initially synchronized to inhalation onset using a custom-built hardware triggering system designed to minimize delays. Characterization of this system revealed a maximum latency of 18 ms between inhalation onset and optogenetic stimulus delivery. After preliminary experiments confirmed that synchronization to inhalation onset did not affect behavioural performance (consistent with the analysis shown in Fig. 3b), stimuli were presented without explicit synchronization to respiration. To prevent mice from using visual cues to solve the task^178^, masking LEDs were turned ON co-incident with the stimulus presentation for all trials. The masking LEDs were selected to match the central wavelength of the optogenetic stimulation (473 nm) and were positioned using optical guide fibres to point towards the animal’s eyes. The masking light power was set to deliver an estimated irradiance of *∼*0.04 mW/mm² at the eye, substantially exceeding the retinal illumination expected from light transmitted through the olfactory bulb during optogenetic stimulation (assuming a total optical power delivered to the bulb of *∼*0.17 mW). Licks were detected using a custom electronic circuit that triggered the release of a controlled amount of water (*∼*3.5 µL) by opening a pinch valve connected to a water reservoir. To standardize the period for which mice sampled the stimulus before reporting their choice, the lick spout was motorized and held away from the animal’s reach during the stimulus period, and brought within tongue reach only after the end of the stimulus. The lick spout was held in place for the entire response report period (1 s) for all trials except in the case of false alarms, whereby it was retracted upon the detection of an erroneous lick. Consecutive trials were separated by short inter-trial intervals (ITIs). In preliminary experiments, we did not observe any significant difference in discrimination performance between variable and fixed ITI periods. Therefore, for the behaviour data shown in this study the ITI duration was kept constant at 4s with an additional time-out of 20s for incorrect trials.

Across subsequent training sessions, mice typically improved their performance in the Go versus No-Go discrimination. In such cases, we reduced the photo-stimulation intensity for all stimuli to keep performance high, but stable (between 85% to 95%). This ensured that the decision criteria for the test trials did not change significantly across training sessions, while keeping light stimulation levels in a minimal regime that was nevertheless clearly detectable by the animal.

Sniff onset, stimulus selection and delivery, lick detection and water delivery were monitored, recorded and controlled by custom software in LabView and MATLAB. Sensors interfaced with custom behavioural electronic control systems based on an acquisition board (USB-6351 Multifunction DAQ, National Instruments, US) and customizable micro-controllers (Mega 2560 and UNO boards, Arduino, Italy). Each training session consisted of *∼*400 trials. The duration of each training session was determined by the satiation state of the animals, which was continuously monitored by assessing each subject’s performance in Go and No-Go trials. Mice were trained in one or two sessions per day, with each training session lasting about an hour. This included the time required to measure odorant responses and precisely locate the photo-stimulated glomeruli in each training and data collection session.

#### Pattern composition

All glomerular photo-stimulation patterns used in our behavioural experiments were composed of nine glomeruli. In preliminary experiments, we varied systematically the number and intensity of the stimulated glomeruli per pattern. We focused on identifying a photo-stimulation regime that afforded both efficient training of the mice in the task (a couple of weeks) and detection of changes in behavioural performance upon fine perturbations of the reference patterns (i.e. single glomerulus changes). Glomeruli composing a pattern were chosen to ensure robust optical access and selected based on their placement away from large blood vessels on the bulb surface. Importantly, for each animal, glomeruli composing the Go and No Go patterns were spatially intermingled but distinct: no glomeruli were shared between the Go and No-Go patterns. Likewise, glomeruli that were added in place of No-Go glomeruli to generate test patterns were also distinct from those composing the Go and No-Go patterns.

### Glomerular overlap and independent perceptual weights models

To quantify our experimental observations, we fitted a standard psychophysical model to the behavioural data^110–112^. For the *glomerular overlap model*, for each test pattern, we defined a perceptual distance *d* proportional to the glomerular overlap with the No-Go reference pattern, that is the number of the glomeruli that were replaced in the No-Go pattern (*d* = *α.n_R_*) to generate that test pattern. To estimate the perceptual distance from the experimentally observed lick probabilities (*P*_lick_), we fitted the following logistic function to the experimental data using non-linear least-squares optimization (MATLAB lsqcurvefit):

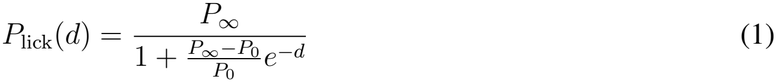

where *P*_0_ and *P_∞_* account for decision biases in each animal and represent the lick probabilities for test patterns that are perceptually identical (*d* = 0) or completely dissimilar (*d → ∞*) to the No-Go reference stimulus, respectively. For the No-Go pattern, we assumed *d* = 0 and set *P*_0_ = *P*_lick_(No-Go), where *P*_lick_(No-Go) is the observed lick probability for that pattern. Similarly, we assumed that, in an expert animal, the Go pattern is perceptually dissimilar enough from the No-Go reference to approximate the limit *d → ∞*, and therefore set *P_∞_* = *P*_lick_(Go), where *P*_lick_(Go) is the observed lick probability for the Go pattern.

The *glomerular overlap model* reproduced the overall trend in the experimental data (i.e. average lick probability increased with increasing number of glomeruli replaced in the No-Go pattern). However, it systematically failed to account for lick probabilities observed across different test patterns that had the same number of replaced glomeruli, but differed in the identity of their replaced glomeruli (Fig. 2b). These observations indicate that individual glomeruli within the photo-stimulation patterns had different effects on the animals’ perceptual decisions. To test this hypothesis, we modified our psychophysical model by re-defining the perceptual distance as:

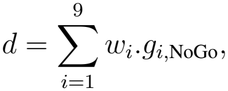

where *w_i_* denotes the perceptual weight (relevance) of glomerulus *i* in the No-Go pattern, and *g_i_* is a binary indicator that equals 1 if that No-Go pattern glomerulus was replaced in the test pattern, and 0 otherwise.

This model allowed different glomeruli in the No-Go pattern to have different, non-negative perceptual weights. The *independent glomerular weights model* accounted better for the experimental data as shown by the improvement in cross-validated fit performance to the same data (Fig. 2b,c; Supplementary Fig. 4e).

We verified that the independent glomerular weights model was selected over the glomerular overlap model by different information-theory model selection criteria that are unbiased against the number of model parameters (Fig. 2c; Supplementary Fig. 4e, Supplementary Table 1). To this end, we compared the two models based on differences in deviance (Δ*D*), which are appropriate for nested models, as well as differences in the corrected Akaike information criterion (AICc) and Bayesian information criterion (BIC), both of which penalise model complexity. The independent glomerular weights model substantially reduced deviance relative to the glomerular overlap model (mean deviance: 39.8 versus 80.4), with a significant improvement when considering all animals jointly. Both AICc and BIC also favoured the independent glomerular weights model, further supporting its use despite the additional parameters.

*Prospective validation of the independent weights model.* Although the independent weights model significantly outperformed the glomerular overlap model in cross-validated fits, we used a more stringent validation approach to further test whether the unequal glomerular weights could result from overfitting. To this end, we used a prospective validation approach^100^, training the independent weights model on a small, restricted set of test patterns (Supplementary Fig. 6a). Specifically, in one example animal, we estimated glomerular weights using only 15 patterns in which one to three No-Go glomeruli were replaced, selecting these patterns to ensure that all nine reference glomeruli were represented in the training set. We then prospectively tested the model on a separate set of 16 additional patterns, selected without reference to the model’s predictions and with no restrictions on the number of replaced glomeruli. The predicted lick probabilities for these previously unseen patterns closely matched the experimentally observed values (Supplementary Fig. 6a, held-out *R*^2^ = 0.86, mean absolute error = 0.09, permutation test *p <* 10*^−^*^4^). These results indicate that the inferred glomerular weights were not driven by overfitting and could accurately predict behavioural responses to novel patterns with arbitrary numbers of glomerular replacements.

### Testing whether unequal weights are explained by variation in glomerular size, opsin expression and location

We systematically investigated whether unequal weights simply reflected uneven excitation of individual glomeruli due to anatomical and spatial location factors.

#### Glomerular size and opsin expression

We examined whether perceptual weights correlate with the size of a glomerulus and/or the amount of opsin expressed by it (Supplementary Fig. 5) for each expert mouse (n = 5 mice). We estimated the size of individual glomeruli from high resolution anatomical z-stacks obtained via two-photon imaging. We segmented glomeruli^177^ and calculated glomerular size as the total number of voxels occupied by a glomerulus. One voxel corresponded to 1.1*×*1.1*×*1.0 µm^3^ in the sample. Opsin expression was assessed by measuring the fluorescence of mCitrine signal that was co-expressed with ReaChR. Opsin levels were expressed in arbitrary units (a.u.) and calculated as the cumulative brightness of all pixels within the segmented volume of a glomerulus. To accurately estimate opsin expression, we acquired two-photon z-stacks at high resolution (1.1*×*1.1*×*1.0 µm^3^). This was done prior to behavioural training for all mice except one. In Mouse #1, high resolution imaging was performed after the completion of behavioural training which resulted in deteriorated optical access and poorer signal-to-noise in certain parts of the field of view. Therefore, our estimates of the brightness of certain glomeruli in this mouse have higher uncertainty (denoted as empty circles in Supplementary Fig. 5). Nevertheless, photo-stimulation masks in Mouse #1 were guided by two-photon images acquired prior to behavioural training. Overall, in expert mice, glomerular perceptual weights varied idiosyncratically and did not correlate in a systematic manner with glomerular size or opsin expression level (Supplementary Fig. 5).

#### Anatomical location of glomeruli on the olfactory bulb surface

An alternative explanation for the unequal perceptual weights is that they reflect the spatial arrangement of glomeruli on the olfactory bulb surface. This could arise due to off-target stimulation of olfactory sensory neuron fibres of passage, which run preferentially along the anterior–posterior (A-P) axis of the bulb^74, 96, 117^. Alternatively, glomerular weights could be shaped by the coarse functional organization of odorant receptors across large spatial domains. Previous work has reported spatially fractured organization of glomeruli as a function of their responses to odorant classes defined by certain functional groups and other physical-chemical molecular features. For example, *∼*1 mm domains enriched for responses to straight-chain hydrocarbons versus thiazoles are positioned anterior versus posterior on the bulb surface, and furan versus pyrazine responsive domains are positioned medially versus laterally^43, 92, 115, 118, 124^. These domains may reflect the spatial organization of receptor subfamilies of similar sequence (Class I vs. Class II ORs) and ligand-binding affinity^95, 114, 115, 118, 125, 179, 180^. We tested whether the spatial organization of glomeruli on the bulb surface meaningfully shapes their perceptual weights. In each mouse, we related the inferred perceptual weight of every glomerulus in the No-Go pattern to its position along the anterior–posterior (A-P) and medial–lateral (M-L) axes of the dorsal bulb (Supplementary Fig. 8, Supplementary Table 3). Glomerular location was determined by calculating the centroid of each segmented glomerular volume in the two-photon imaging stack. We defined origin as the mid-point of the visible area of each hemibulb and glomerular positions are reported relative to this reference point. Perceptual weights showed no systematic dependence on glomerular M-L position and only weak correlation with the A-P position. To further test whether the weak A-P correlations were meaningful, we used one-glomerulus-held-out cross-validation analysis to assess whether the perceptual weight of a glomerulus could be predicted by its location along the A-P axis. We found A-P correlations had no predictive power, performing close to chance (Fig. 3c).

### Finding the same glomerulus (OR) across mice to assess whether perceptual weights depend on OR identity

To test whether the glomeruli expressing a particular odorant receptor consistently carries high (or low) perceptual weights, we examined whether the perceptual weight of a given glomerulus (and therefore a given OR) changes when embedded in different stimulation patterns in different mice (litter mates, Fig. 3a, Supplementary Fig. 7). We restricted our test to comparisons across mice, as training the same mouse on multiple pairs No-Go patterns can result in crosstalk between learned stimulus–reward contingencies and confound the results. As in previous work^43, 89^, we used functional matching to identify glomeruli expressing the same odorant receptor across mice. To this end, we used responses to 121 odorants recorded from dorsal glomeruli before the start of behavioural experiments. We considered each glomerulus as a potential reference and computed the correlation between its ORS and that of every pixel within the same hemibulb. Only glomeruli that produced a single, clearly dominant correlation hotspot, with substantially lower correlations elsewhere in the hemibulb, were selected as unambiguous references. We also confirmed that each hotspot corresponded to a glomerulus anatomically identified in the two-photon stack.

For each reference glomerulus identified in this way, we then repeated the pixel-wise correlation analysis in the hemibulb of another mouse, searching for a similarly dominant hotspot. A candidate hotspot was accepted as a functional match only if it met three criteria: 1) anatomical correspondence (it coincided with a glomerulus identified in the two-photon stack), 2) consistency (differences between its ORS and the reference ORS were within the range expected from trial-to-trial variability, as assessed using z-statistics and Pearson’s correlation), and 3) uniqueness (its correlation with the reference ORS was higher than that of any other candidate in the same animal and hemibulb). The mean correlation between the ORSs of functionally matched glomeruli across animals was 0.83, compared with 0.64 for the second-best candidates. For comparison, the mean correlation between the ORSs of putatively matched glomeruli within different hemibulbs of the same animal was 0.91, providing an empirical benchmark for the highest correlation expected across animals.

Only pairs satisfying all three criteria were considered functional matches and treated as glomeruli expressing the same OR. Consistent with the known spatial organization of glomeruli expressing the same OR^13, 43, 114, 115^, matched glomeruli occupied relatively similar locations on the olfactory bulb. Using these conservative criteria, we restricted our analysis to seven receptor-defined glomeruli: nine glomerular pairs expressing the same OR that were embedded in different No-Go patterns across four expert mice.

### Relating the perceptual weight of a glomerulus to the similarity of its odour responses to other glomeruli in the pattern

To examine whether unequal glomerular contributions to perception reflect the statistical structure of odour responses among co-activated glomeruli, we related glomerular weights to the similarity of their odour response spectra (ORSs) to those of other glomeruli in the pattern. As a first-order measure of odour-response similarity, we defined a metric, *d_glom_*, for each glomerulus. We first computed the Euclidean distance between the ORSs of every pair of glomeruli in the No-Go pattern. For each glomerulus, *d_glom_* was then calculated as the mean Euclidean distance to all other glomeruli in the pattern. We estimated the uncertainty in *d_glom_* from the trial-to-trial variability in the individual odour responses composing each ORS, while the uncertainty in perceptual weights resulted from the observed behavioural variability in lick responses across test patterns (Fig. 2d). To relate *d_glom_* to perceptual weights while accounting for experimental uncertainty, we generated 10,000 bootstrap samples for each glomerulus by independently sampling its *d_glom_* and perceptual weight according to their respective uncertainties. The resulting distributions, shown as an expanded grayscale background, represent the uncertainty in the relationship between these two quantities (Fig. 3e, Supplementary Fig. 9a). Across reference patterns, we observed that the largest perceptual weights were typically associated with glomeruli exhibiting intermediate *d_glom_* values. To determine whether this apparent relationship reflected genuine statistical dependence, we calculated the distance correlation (*D_corr_*) between perceptual weights and *d_glom_* values across the nine glomeruli of each No-Go pattern. Distance correlation quantifies statistical dependence by comparing the pairwise distances among the observations of two variables. Unlike conventional correlation coefficients, *D_corr_* can detect non-linear and non-monotonic relationships, making it suitable for identifying dependencies that may not follow a simple functional form. Importantly, *D_corr_* equals zero if and only if the two variables are statistically independent, providing a general measure of dependence without assuming a particular relationship between them. We also generated shuffled controls to assess whether the observed *D_corr_* values exceeded those expected by chance given the relatively small sample size (nine glomeruli) by shuffling the pairwise assignment of perceptual weights and *d_glom_* values. In every mouse, the observed *D_corr_* values were positive and exceeded shuffled controls, even after accounting for experimental uncertainty (Fig. 3f, Supplementary Fig. 9b, Supplementary Table 4). Together, these results indicate that perceptual weights and odour-response similarity are statistically related.

### Latent space model of perceptual decisions

We constructed a network model that predicts the mouse lick probability from a glomerular activity pattern in two stages. The first stage maps glomerular activity patterns onto a low-dimensional latent space preserving information about glomerular odor responses. We assume that this mapping is fixed and remains unchanged throughout training on the Go/No-Go task (i.e. it is not subject to learning-induced plasticity). The second stage predicts lick probability for an arbitrary glomerular activation pattern from its representation in the latent space. This behavioural readout is allowed to evolve over the course of task training, capturing the emergence of low lick probabilities for No-Go patterns and high lick probabilities for Go patterns.

To identify the mapping from glomerular activity to the latent space, we train a linear autoencoder to reconstruct odor-evoked glomerular activity patterns from their low-dimensional representations. Let *k* denote the total number of glomeruli included across the Go, No-Go, and test patterns used in catch trials. For odor *i*, we denote by **x***_i_ ∈* R*^k^* the odor-evoked activity vector across these glomeruli. We model the encoder as a linear mapping:

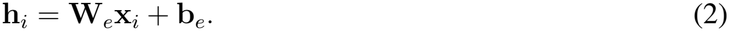

Here, **h***_i_ ∈* R*^m^* is the latent representation of the glomerular activation pattern **x***_i_*, and *m < k* is the dimensionality of the latent space. We train the autoencoder to ensure that the latent representation **h***_i_* retains sufficient information to accurately reconstruct the original activity pattern **x***_i_*. The decoder reconstructs the activity vector as:

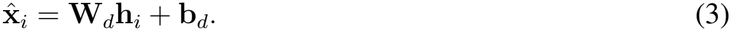

Here, **W***_e_ ∈* R*^m×k^* and **b***_e_ ∈* R*^m^* denote the encoder weight matrix and bias vector, respectively, while **W***_d_ ∈* R*^k×m^* and **b***_d_ ∈* R*^k^* denote the corresponding decoder parameters. The resulting encoder–decoder mapping is:

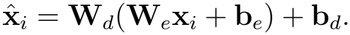

We obtain the training data matrix **X** by stacking the odor-evoked glomerular activity vectors as rows:

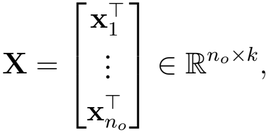

where *n_o_* = 121 denotes the number of odorants used in our experiments. Thus, the *i*th row of matrix **X** is the glomerular activity pattern evoked by odor *i*, and the *j*th column is the odor response spectrum (ORS) of glomerulus *j*.

We jointly estimated the encoder and decoder parameters by minimizing an objective function comprising three terms: a variance-normalized reconstruction error, an *L*^1^ sparsity penalty on the latent representations, and an orthogonality penalty that encourages the columns of the decoder weight matrix to be orthonormal. The full optimization problem is:

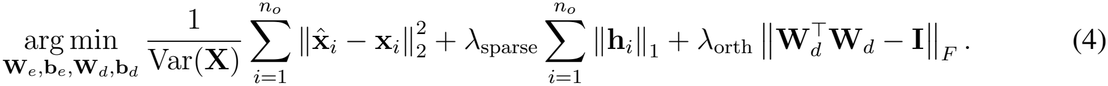

Here, Var(**X**) is the variance computed across all entries of the training-data matrix **X**, **I** is the *m × m* identity matrix, *λ*_sparse_ and *λ*_orth_ are regularization hyperparameters, and *| · |_F_* denotes the Frobenius norm.

After estimating the encoder parameters, we held them fixed and used the behavioural data to learn a scalar readout from the latent representation to the lick probability *P*_lick_. We used the same logistic function as in the psychophysical models (Eq. 1) to describe how lick probability depends on the distance *d* from the No-Go pattern, but computed *d* from the latent representations of glomerular activation patterns. Specifically, let **h***_i_* = **W***_e_***g***_i_* + **b***_e_* be the latent representation of photo-stimulation pattern **g***_i_*, and let **h**_No-Go_ be the latent representation of the No-Go reference pattern. We computed the distance *d* along a single readout dimension in the latent space:

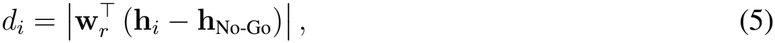

where **w***_r_ ∈* R*^m^* is the learned readout weight vector. We restricted the behavioural readout to a single latent direction **w***_r_* to reduce the number of free parameters and avoid overfitting, since the number of test patterns available for model fitting was limited. Geometrically, perceptual distance was thus measured along a single axis of the latent space. This axis was a weighted combination of latent dimensions, with weights learned from behaviour, so that different dimensions contributed unequally to *d_i_*; displacements perpendicular to **w***_r_* did not contribute at all. As in the psychophysical models, the parameters *P*_0_ and *P_∞_* in the logistic function were fixed for each animal to the observed No-Go and Go lick probabilities, respectively. Thus, *P*_lick_ = *P*_0_ at *d_i_* = 0 and approaches *P_∞_* as *d_i_* increases.

Glomerular photo-stimulation patterns are arranged as rows in a matrix **G**:

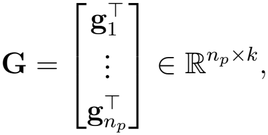

where *n_p_* denotes the number of photo-stimulation patterns. Let *p_i_ ∈* [0, 1] denote the empirically measured lick probability for pattern **g***_i_*, and *q_i_* = *P*_lick_(*d_i_*) denote the corresponding lick probability predicted by the latent space model. We estimate the readout weight vector by minimizing the sum of Bernoulli Kullback–Leibler divergences between the measured and predicted lick probabilities across stimulation patterns:

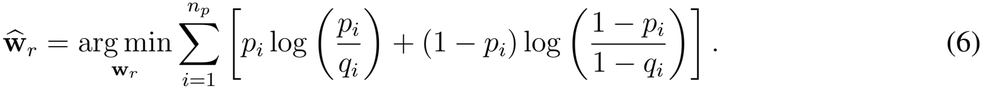

**Model fitting.** We fitted the network model separately for each animal in two sequential stages. In the first stage, we trained the linear autoencoder to map odour-evoked glomerular activity patterns onto a low-dimensional latent space (Fig. 4b-c). The autoencoder training set for each animal comprised of the glomerular response patterns evoked by 121 odorants. The input dimension *k* was determined by the number of glomeruli included in that animal’s photo-stimulation patterns: *k* = 38, 67, 45, 57, and 81 for mice 1 to 5, respectively. For all animals, we used the latent-space dimension of *m* = 12, which allowed the autoencoder to capture *∼* 90% of variance in glomerular odour responses (Supplementary Fig. 10).

We trained the autoencoder using full-batch optimization, evaluating the loss over all 121 odorants at each optimization step. The encoder and decoder parameters were optimized jointly in PyTorch using Adam^181^ with a learning rate of 3 *×* 10*^−^*^5^ for 10^6^ optimization steps. The sparsity and orthogonality regularization coefficients were set to *λ*_sparse_ = 0.1 and *λ*_orth_ = 1, respectively. After training, the encoder parameters **W***_e_,* **b***_e_* were held fixed and used to map photo-stimulation patterns into the latent space. The decoder was used only during autoencoder training and was not used to predict behaviour. This procedure reflects our assumption that the mapping from glomerular activity to the latent space remains unchanged throughout training on the Go/No-Go task. Reconstruction accuracy was quantified as the coefficient of determination (*R*^2^) between the measured and the autoencoder-reconstructed response amplitudes across all glomeruli, computed separately for each odorant (Fig. 4b,c). To summarise performance within each animal (inset, Fig. 4c), we also computed a pooled *R*^2^ over the full odour response matrix that is all odorant–glomerulus pairs (mice 1–5: pooled *R*^2^ = 0.89, 0.86, 0.88, 0.88, and 0.89, respectively).

In the second stage, we fitted the behavioural readout using latent space representations of the photo-stimulation patterns and their corresponding empirical lick probabilities (Fig. 4d-e). We denote the behavioural dataset for a given animal as:

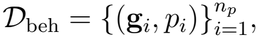

where *n_p_* is the number of patterns. The fixed encoder maps each pattern into its latent representation:

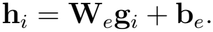

We fitted the readout weight vector **W***_r_* using Eq. 6. For each fold, we ran full-batch Adam for 20,000 steps at a learning rate of 10*^−^*^3^ from each of 100 random initializations and retained the fit with the lowest final training loss.

We evaluated the behavioural readout using leave-one-out (jackknife) cross-validation. In each fold, we omitted one photo-stimulation pattern from the readout fit and used the fitted readout to predict its lick probability *q_i_* (Fig. 4e). The No-Go reference pattern and the observed Go and No-Go lick probabilities were fixed across folds.

### Random orthogonal-subspace controls

We tested whether accurate behavioural predictions depended specifically on the low-dimensional latent space defined by glomerular odour responses, or whether comparable accuracy could be achieved using other 12-dimensional subspaces of glomerular activity outside the odour-response space. For each animal, we generated 100 control encoders that projected glomerular activity onto random 12-dimensional subspaces orthogonal to the row space of the encoder learned from glomerular odour responses.

Let **W***_e_ ∈* R*^m×k^*, with *m* = 12, denote the weight matrix of the encoder learned from glomerular odour responses, and let *r* denote its numerical rank which is always equal to *m*. Using singular value decomposition, we obtained an orthonormal basis **C** *∈* R*^k×^*^(^*^k−r^*^)^ for the orthogonal complement of the row space of **W***_e_*. For each control *c* (*c* = 1*, . . .* 100), we sampled a matrix: **A**^(^*^c^*^)^ *∈* R^(^*^k−r^*^)^*^×m^* with independent standard-normal entries and orthonormalized its columns using QR decomposition. Denoting the resulting orthonormal matrix by **Q**^(^*^c^*^)^, we defined:

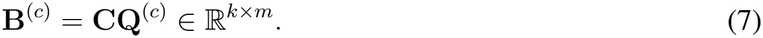

The columns of **B**^(*c*)^ therefore span a random *m*-dimensional subspace contained entirely within the orthogonal complement of the row space of the encoder **W***_e_*.

To ensure that differences in predictive performance were attributable to subspace orientation rather than differences in scaling, we constructed each control encoder to have the same singular values as the learned encoder **W***_e_*. Let **U** denote the left singular vectors of **W***_e_*, and let **Σ** *∈* R*^m×m^* contain its singular values. The control encoder was defined as:

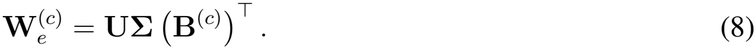

This construction preserves the singular-value spectrum of the encoder learned from odour responses while ensuring that the learned and control encoders have mutually orthogonal row spaces:

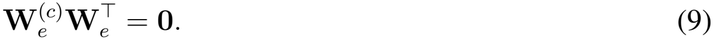

The learned encoder bias was retained for each control, such that: 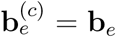. Consequently, the control encoders matched the learned encoder in output dimensionality, singular-value spectrum, and bias, but extracted activity along non-overlapping directions in glomerular activity space.

For each control encoder, every photo-stimulation pattern **g***_i_* was mapped to the control representation:

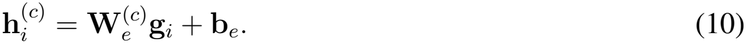

The control encoder was held fixed, and a separate behavioural readout 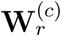 was fitted using the same behavioural data and leave-one-out (jackknife) cross-validation procedure described for the encoder learned from glomerular odour responses. The 100 independently generated control encoders produced empirical null distributions of Kullback-Leibler divergence for each animal. We compared the cross-validated performance of the learned odour-response encoder with these control distributions (Fig. 4f). One-sided empirical *p*-values were calculated using the finite-sample correction:

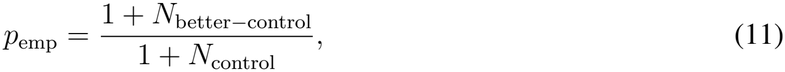

where a control was considered better if it produced a lower Kullback-Leibler divergence, *N*_better*−*control_ is the number of such better controls, and *N*_control_ = 100 is the total number of controls.

### Mahalanobis distance approach to recover unequal glomerular weights from the latent model

To recover the individual perceptual contributions of glomeruli within the No-Go pattern from the odorant-derived latent space, and compare them with the unequal weights inferred from behavioural data using the independent weights model, we used a Mahalanobis distance approach (Supplementary Fig. 11a). Let *P*_lick_(No-Go) denote the model-predicted lick probability for the No-Go reference pattern, which is composed of nine specific glomeruli (*g*_1_*, g*_2_*, . . . , g*_9_). For each glomerulus *g_i_* in the No-Go reference pattern, we generated all possible test patterns *in silico* by replacing either *g_i_* alone, or *g_i_* together with another No-Go glomerulus in all possible combinations. In these replacements, we only used those *n_j_* glomeruli that were part of at least one of the test patterns, and did not belong to either the Go or No-Go patterns. We then projected these synthetic patterns into the odorant-derived latent space and computed their expected perceptual distances from the No-Go reference pattern based on the experimentally inferred glomerular perceptual weights. We subsequently optimized a Mahalanobis metric within the latent space to minimize the discrepancy between the latent-space distances and the expected perceptual distances of these synthetic patterns. Specifically, the Mahalanobis distance between a test pattern and the reference No-Go pattern was defined as:

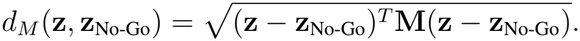

where **z** and **z**_No-Go_ denote the latent representations of the test and No-Go patterns, respectively, and **M** is a full positive semidefinite matrix, allowing for both unequal contributions of individual latent dimensions and interactions between them. Using the optimized metric and the mapping from perceptual distance to lick probability, we computed the lick probability predicted by the full latent-variable model *P*_lick_(*g_i_ ↔ g_j_*) for each test pattern and the corresponding change relative to the reference No-Go pattern, 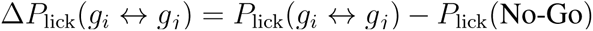 We estimated the model-inferred perceptual effect of replacing glomerulus *g_i_* as the mean change in lick probability across all *n_j_* possible replacements. This provided us with the model-predicted perceptual relevance of glomerulus *g_i_*, expressed as the average change in lick probability Δ*P*_lick_(*g_i_*) when glomerulus *g_i_* is replaced:

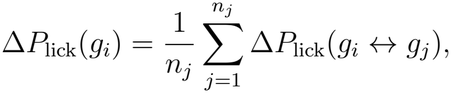

which we compared with the glomerular perceptual weights obtained by fitting the independent weights model to the behavioural data (Supplementary Fig. 11a,b) using an *R*^2^ statistic. To determine whether the ability to recover unequal glomerular weights was specific to the odorant-based latent space, we repeated the entire procedure using 100 control spaces orthogonal to the original latent space. For each orthogonal space, we independently optimized the Mahalanobis distance metric again, and calculated the corresponding *R*^2^ between the recovered and experimentally inferred glomerular weights. The resulting distribution of *R*^2^ values provided a reference against which we assessed the ability of the odorant-based latent space to capture the unequal perceptual contributions of individual glomeruli (Supplementary Fig. 11c). The results we obtained suggest that the odorant-based latent space preferentially captures information relevant to the unequal perceptual weights of individual glomeruli.

### Designing glomerular metamers

Using the latent-space model, we numerically searched for metamers: photo-stimulation patterns of nine glomeruli that approximately matched the latent representation of the No-Go pattern while sharing no glomeruli with the No-Go pattern. For a given fitted encoder **W***_e_*, let **g**_No-Go_ *∈* R*^k^* denote the No-Go pattern and **x** *∈* R*^k^* a candidate metamer. Holding the fitted encoder **W***_e_* fixed, we optimized glomerular activation patterns **x** in the model’s input space by minimizing the loss function *L*_metamer_.

The loss *L*_metamer_ was defined as an unweighted sum of five penalties: latent-space mismatch (*L*_latent_), overlap with the No-Go pattern glomeruli (*L*_overlap_), lower and upper bounds on glomerular activation (*L*_lower_ and *L*_upper_), and sparsity (*L*_sparse_):

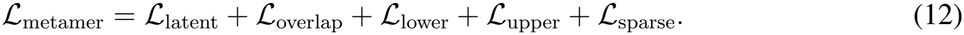

The penalty terms were defined as

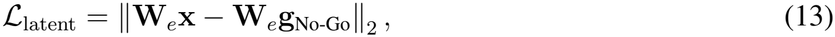

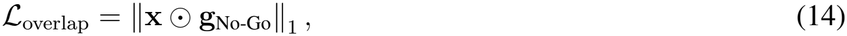

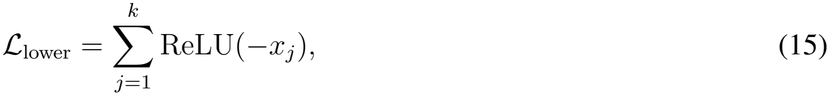

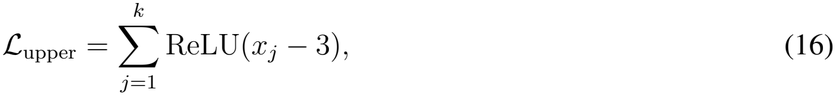

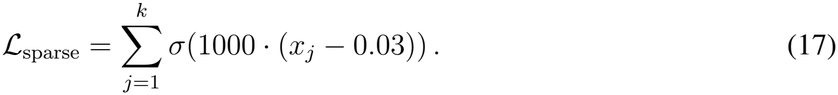

Here *⊙* denotes element-wise multiplication, ReLU(*x*) = [*x*]_+_, and *σ*(*u*) = 1*/*(1 + *e^−u^*). The latent-space mismatch term *L*_latent_ encourages the candidate metamer and the No-Go pattern to have the same latent representation. The encoder bias does not appear in this term because it is identical for the two patterns and therefore cancels out. The overlap term *L*_overlap_ discourages the candidate metamer from activating glomeruli present in the No-Go pattern, favouring patterns that share no receptors with the No-Go pattern. The terms *L*_lower_ and *L*_upper_ softly constrain each activation strength to the experimentally feasible range 0 ⩽ *x_j_* ⩽ 3, where 1.0 corresponds to the photo-stimulation intensity used for glomeruli in the No-Go, Go, and test patterns. Finally, *L*_sparse_ is a differentiable approximation to the number of active glomeruli, counting a glomerulus as active when *x_j_ >* 0.03 (3% of the stimulation intensity used in the Go, No-Go and test patterns), and favours patterns with few active glomeruli.

Since the loss function Eq. 12 is nonconvex, we performed 100 independent optimization runs from random initializations of **x**, each using Adam with a learning rate of 0.01 for 400,000 steps. A pattern was retained as a model-predicted metamer only if it satisfied all of the following criteria:

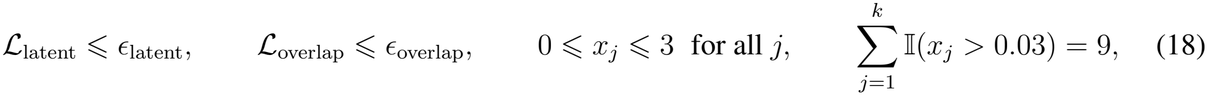

with tolerances *ɛ*_latent_ = 0.01 and *ɛ*_overlap_ = 0.05. The requirement of exactly nine active glomeruli matched the number used in all other stimulation patterns. Across the 100 initializations, two distinct candidate patterns satisfied all four criteria, and these were taken as the model-predicted metamers of the No-Go pattern. Three further candidates matched the latent representation, had no overlap with the No-Go pattern and their glomerular activations were within the allowed range, but contained more than nine glomeruli (between 10 and 13). We report the latent space match *D*_latent_ (Fig. 4g, Eq. 13) as the Euclidean distance between the model-predicted pattern and the reference No-Go pattern in the full latent space. By construction, the model-predicted metamers had *D*_latent_ *≈* 0 even though they shared no glomeruli with the No-Go pattern. The two metamers did share glomeruli with each other (5 out of 9), but the activation strengths of shared glomeruli differed between the two patterns.

### Control patterns for testing whether perceptual equivalence arises from a latent-space match

We tested whether the low lick rates elicited by the model-predicted No-Go metamers (Fig. 4h) resulted from their match with the reference No-Go pattern in the latent space rather than from other features of these stimulation patterns. To this end, we generated five control patterns that also shared no glomeruli with the No-Go pattern but were predicted by the model to lie far from the No-Go pattern in the latent space (*D*_latent_ *≫* 0). We designed these patterns to resemble the metamers in other respects, allowing us to test whether features other than similarity to the No-Go pattern in the latent space accounted for the low lick rates.

Specifically, We controlled for the *non-uniform activation intensities of glomeruli within a pattern*. In the Go, No-Go and all other test patterns used in this study, the glomeruli within a pattern were activated at the same intensity. In contrast, stimulation intensities varied across glomeruli within the metamer patterns (ranging from 0.52 to 2.99, median 1.70). Our search algorithm produced no candidate metamers with uniform activation profiles, because matching the latent representation of the No-Go pattern with a fixed number of non-overlapping glomeruli is highly restrictive given the unequal contributions of the available glomeruli to the latent dimensions. We therefore used control patterns with intensity variations across glomeruli comparable to those of the metamers (ranging from 0.51 to 2.96, median 1.00). These patterns elicited high lick probabilities, confirming that non-uniform stimulation intensity across co-active glomeruli does not by itself suppress licking. Thus, the low lick rates for the model-predicted metamers reflect their match with the No-Go pattern in the latent space, rather than their unequal activation profile of their constituent glomeruli.

### Similarity between glomeruli in the No-Go pattern and its metamers

We verified that perceptual equivalence of the No-Go pattern and its two experimentally confirmed metamers did not arise from similarities in odour tuning between their individual glomeruli. Although the metamers did not share any glomeruli with the No-Go pattern, their perceptual similarity may result from recruiting glomeruli with odour-response spectra similar to those of the most behaviourally influential No-Go glomeruli (highest perceptual weights). To this end, we examined the relationship between the perceptual weights of the No-Go glomeruli and their odour-response similarity to the glomeruli in the two metamer patterns. As a baseline comparison, we repeated the same analysis for two control patterns that also did not share any glomeruli with the No-Go pattern, but elicited high lick probabilities. All analysed patterns thus consisted of nine active glomeruli, none of which overlapped with the glomeruli in the No-Go pattern.

We first quantified odour tuning similarity between optimally matched glomeruli in the No-Go and a comparison pattern. Let *N* denote the set of nine glomeruli in the No-Go pattern and *A* the set of active glomeruli in a comparison pattern. A one-to-one assignment *π* maps each No-Go glomerulus *g ∈ N* to a distinct glomerulus *π*(*g*) *∈ A*. Using the Hungarian linear-assignment algorithm, we selected the assignment that maximized the total ORS correlation:

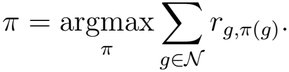

Here the maximisation was performed over all possible one-to-one assignments from *N* to *A*, and *r_g,π_*_(_*_g_*_)_ is the the Pearson correlation between the odour-response spectra across the 121 odorants of the No-Go glomerulus *g* and its assigned glomerulus *π*(*g*) in the comparison pattern. The resulting matched similarity for each No-Go glomerulus was obtained as:

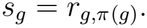

We then quantified the relationship between the perceptual weights of the No-Go glomeruli and their ORS similarity to the matched glomeruli in a comparison pattern. A positive correlation would indicate that high-weight No-Go glomeruli have counterparts with similar odour responses in the comparison pattern, which would support the trivial explanation that perceptual equivalence arises from similarities in odour tuning between individual glomeruli across the two patterns. We calculated the Pearson correlation across the nine No-Go glomeruli:

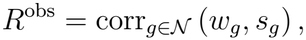

where *w_g_* is the perceptual weight of No-Go glomerulus *g*. This analysis was performed separately for each of the two metamers and the two control patterns. We found that the similarity of odour responses between individual No-Go glomeruli and their closest metamer counterparts varied widely, and the No-Go glomeruli with the highest perceptual weights had no close matches in either metamer (Supplementary Fig. 12c).

For each comparison pattern, we assessed statistical significance using a one-sided Monte Carlo randomization test with 100,000 null patterns. In this expert mouse, we identified 81 odor-responsive glomeruli using our panel of 121 odorants. Each null pattern consisted of nine glomeruli sampled uniformly without replacement from the 72 odour-responsive glomeruli that were not part of the No-Go pattern. For every null pattern, we re-optimized the Hungarian assignment and recomputed the weight–similarity correlation, producing a null correlation *R_b_*^null^ for randomization *b*. Because the trivial explanation predicts a positive correlation between No-Go glomerular weights and matched ORS similarities, the empirical *p* value was calculated from the upper tail of the null distribution:

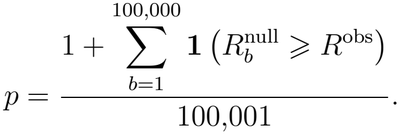

A fixed random seed of 123 was used for reproducibility.

### Comparison of autoencoder and PCA latent spaces

We identified the latent space using a linear autoencoder trained to reconstruct glomerular odour responses, with additional constraints promoting sparsity and disentanglement. Without these constraints, the latent space that yields the optimal linear reconstruction is given by principal component analysis (PCA). The first *m* principal components of the odour response matrix **X** span the *m*-dimensional subspace that minimises the reconstruction error of odour responses. We therefore compared the latent spaces identified by the autoencoder and PCA to determine whether the additional constraints reduced reconstruction accuracy or altered the geometry of the resulting subspace.

The low-dimensional subspaces identified by the autoencoder and PCA largely overlapped. The 12 latent space dimensions identified by the autoencoder captured virtually the same fraction of the total variance in odour responses as the first 12 PCs (*R*^2^ PCA/autoencoder: 0.88/0.88; 0.82/0.82; 0.86/0.86; 0.86/0.86; 0.81/0.79 for mice 1 through 5). Further, the two 12-dimensional subspaces had nearly complete overlap (subspace overlap: 0.97, 0.99, 1.00, 1.00, 0.91 for mice 1 through 5). Thus, the autoencoder identified essentially the same 12-dimensional subspace as PCA, but with a different basis that promotes sparsity and disentanglement of the latent dimensions.

In general, the same low-dimensional latent space can be spanned by many different bases, which are related by invertible linear transformations. Since the behavioural readout from the latent space involves a further linear transformation, any invertible change of basis can be absorbed into the readout weights without affecting the ability to predict behaviour. However, unlike the PCA basis, the basis defined by the encoder **W***_e_* in our model was not constrained to be orthonormal. Consequently, Euclidean distances in the two latent coordinate systems may differ, even when they represent the same subspace. Although we applied no orthogonality penalty to the encoder **W***_e_*, its basis vectors were approximately orthonormal across all five animals. Mouse 1 exhibited the largest deviation from orthonormality, with basis vector norms ranging from 0.931 to 1.023 and a maximum absolute dot product of 0.0465 between distinct basis vectors. For the remaining four mice, all norms were within 0.7% of unity, and the maximum absolute dot products ranged from 0.0021 to 0.0128. Thus, given the near-orthonormality of the encoder basis and the near-complete overlap between the autoencoder and PCA subspaces, Euclidean distances between stimuli in the two latent spaces should be approximately equal.

Since we searched for metamers by minimising the Euclidean distance to the No-Go pattern in the autoencoder latent space, we additionally tested whether the experimentally confirmed metamers were also close to the No-Go pattern in the PCA latent space. We projected the No-Go pattern and each metamer into both latent spaces and quantified similarity of the projected patterns across the 12 corresponding dimensions using the coefficient of determination *R*^2^. The two experimentally confirmed metamers showed near-identical representations to the No-Go pattern in the autoencoder latent space (*R*^2^ = 0.999 and *R*^2^ = 0.998). Their representations were also similar to the No-Go pattern in the 12-dimensional PCA space, with somewhat lower correspondence (*R*^2^ = 0.85 and *R*^2^ = 0.89, respectively). Thus, as expected, the metamers and the No-Go pattern had similar representations in the PCA latent space, with the closer match in the autoencoder latent space reflecting the fact that the metamers were optimised within this space (Supplementary Fig. 12a).

## Acknowledgements

The authors acknowledge S. Kaushalya for assistance with optical calibration experiments, B. Cowley, A. Koulakov, A. Banerjee, T. Zador, M. Zheng and members of the Albeanu and Engel labs for critical discussions, T. Ha, R. Utama and J. Rouse for discussions on statistical methods, and R. Eifert and D. Cowan for technical support. This work was supported by Swartz Computational Neuroscience Fellowships to W.G.B, P.G., and C.A., Interdisciplinary Scholars Program for Postdoctoral Fellows to W.G.B, and Whitehall Fellowship and NIH R01DC023588 and NSF IOS-1451015 grants to D.F.A.

## Author contributions

Conceptualization, investigation, methodology, formal analyses, visualization, data curation, validation, software and writing, W.G.B.; methodology, formal analysis, visualization, software, data curation, writing, C.A.; methodology, data curation, visualization, validation, software, writing, P.G; conceptualization, methodology, writing, supervision, project administration, and funding acquisition, T.E.; conceptualization, methodology, data curation, writing, supervision, project administration, and funding acquisition, D.F.A.

## Data availability

Experimental data will be made publicly available on an open repository upon publication.

## Code availability

The source code to reproduce the results of this study will be made available on GitHub upon publication.

## References

1. Mollon, J. D. The origins of modern color science. In Shevell, S. K. (ed.) The Science of Color, 1–39 (Elsevier, 2003).

2. Atick, J. J., Li, Z. & Redlich, A. N. Understanding retinal color coding from first principles. Neural Computation 4, 559–572 (1992).

3. Malnic, B., Godfrey, P. A. & Buck, L. B. The human olfactory receptor gene family. Proceedings of the National Academy of Sciences of the United States of America 101, 2584–2589 (2004).

4. Mayhew, E. J. et al. Transport features predict if a molecule is odorous. Proceedings of the National Academy of Sciences of the United States of America 119, e2116576119 (2022).

5. Kim, S. et al. Pubchem substance and compound databases. Nucleic Acids Research 44, D1202– D1213 (2016).

6. Shuvaev, S., Tran, K., Samoilova, K., Mascart, C. & Koulakov, A. Deepnose: An equivariant convolutional neural network predictive of human olfactory percepts. *arXiv preprint arXiv:2412.08747* (2024).

7. Koulakov, A. A., Kolterman, B. E., Enikolopov, A. G. & Rinberg, D. In search of the structure of human olfactory space. Frontiers in Systems Neuroscience 5, 65 (2011).

8. Secundo, L., Snitz, K. & Sobel, N. The perceptual logic of smell. Current Opinion in Neurobiology 25, 107–115 (2014).

9. Meister, M. On the dimensionality of odor space. eLife 4, e07865 (2015).

10. Bushdid, C., Magnasco, M. O., Vosshall, L. B. & Keller, A. Humans can discriminate more than 1 trillion olfactory stimuli. Science 343, 1370–1372 (2014).

11. Buck, L. & Axel, R. A novel multigene family may encode odorant receptors: A molecular basis for odor recognition. Cell 65, 175–187 (1991).

12. Barnes, I. H. A., Velez, E., Pineda, S. S., et al. Expert curation of the human and mouse olfactory receptor gene repertoires identifies conserved coding regions split across two exons. BMC Genomics 21, 196 (2020).

13. Mombaerts, P. Axonal wiring in the mouse olfactory system. Annual Review of Cell and Developmental Biology 22, 713–737 (2006).

14. Zhang, X. & Firestein, S. The olfactory receptor gene superfamily of the mouse. Nature Neuroscience 5, 124–133 (2002).

15. Wilson, R. I. & Mainen, Z. F. Early events in olfactory processing. Annual Review of Neuroscience 29, 163–201 (2006).

16. Franks, K. M. et al. Recurrent circuitry dynamically shapes the activation of piriform cortex. Neuron 72, 49–56 (2011).

17. Stettler, D. D. & Axel, R. Representations of odor in the piriform cortex. Neuron 63, 854–864 (2009).

18. Padmanabhan, K. et al. Centrifugal inputs to the main olfactory bulb revealed through whole brain circuit-mapping. Frontiers in Neuroanatomy 12, 115 (2019).

19. Nagayama, S. et al. Differential axonal projection of mitral and tufted cells in the mouse main olfactory system. Frontiers in Neural Circuits 4, 120 (2010).

20. Sosulski, D. L., Bloom, M. L., Cutforth, T., Axel, R. & Datta, S. R. Distinct representations of olfactory information in different cortical centres. Nature 472, 213–216 (2011).

21. Ghosh, S. et al. Sensory maps in the olfactory cortex defined by long-range viral tracing of single neurons. Nature 472, 217–220 (2011).

22. Miyamichi, K. et al. Cortical representations of olfactory input by trans-synaptic tracing. Nature 472, 191–196 (2011).

23. Choi, G. B. et al. Driving opposing behaviors with ensembles of piriform neurons. Cell 146, 1004–1015 (2011).

24. Haberly, L. B. & Price, J. L. The axonal projection patterns of the mitral and tufted cells of the olfactory bulb in the rat. Brain Research 129, 152–157 (1977).

25. Hagiwara, A., Pal, S. K., Sato, T. F., Wienisch, M. & Murthy, V. N. Optophysiological analysis of associational circuits in the olfactory cortex. Frontiers in Neural Circuits 6, 18 (2012).

26. Johnson, B. A. & Leon, M. Modular representations of odorants in the glomerular layer of the rat olfactory bulb and the effects of stimulus concentration. Journal of Comparative Neurology 422, 496–509 (2000).

27. Luskin, M. B. & Price, J. L. The distribution of axon collaterals from the olfactory bulb and the nucleus of the horizontal limb of the diagonal band to the olfactory cortex, demonstrated by double retrograde labeling techniques. Journal of Comparative Neurology 209, 249–263 (1982).

28. Price, J. L. An autoradiographic study of complementary laminar patterns of termination of afferent fibers to the olfactory cortex. Journal of Comparative Neurology 150, 87–108 (1973).

29. Rennaker, R. L., Chen, C.-F. F., Ruyle, A. M., Sloan, A. M. & Wilson, D. A. Spatial and temporal distribution of odorant-evoked activity in the piriform cortex. Journal of Neuroscience 27, 1534– 1542 (2007).

30. Scott, J. W., McBride, R. L. & Schneider, S. P. The organization of projections from the olfactory bulb to the piriform cortex and olfactory tubercle in the rat. Journal of Comparative Neurology 194, 519–534 (1980).

31. Skeen, L. C. & Hall, W. C. Efferent projections of the main and the accessory olfactory bulb in the tree shrew (tupaia glis). Journal of Comparative Neurology 172, 1–35 (1977).

32. Kepple, D., Cazakoff, B. N., Demmer, H. S., Eckmeier, D. & Shea, S. D. Computational algorithms and neural circuitry for compressed sensing in the mammalian main olfactory bulb. bioRxiv 339689 (2018).

33. Keller, A. et al. Predicting human olfactory perception from chemical features of odor molecules. Science 355, 820–826 (2017).

34. Schoonover, C. E., Ohashi, S. N., Axel, R. & Fink, A. J. P. Representational drift in primary olfactory cortex. Nature 594, 541–546 (2021).

35. Gerkin, R. C. & Castro, J. B. The number of olfactory stimuli that humans can discriminate is still unknown. eLife 4, e08127 (2015).

36. Ganguli, S. & Sompolinsky, H. Compressed sensing, sparsity, and dimensionality in neuronal information processing and data analysis. Annual Review of Neuroscience 35, 485–508 (2012).

37. Krishnamurthy, K., Hermundstad, A. M., Mora, T., Walczak, A. M. & Balasubramanian, V. Disorder and the neural representation of complex odors. Frontiers in Computational Neuroscience 16, 917786 (2022).

38. Zavatone-Veth, J. A. et al. Neural circuits for fast poisson compressed sensing in the olfactory bulb. In Advances in Neural Information Processing Systems, vol. 36, 64793–64828 (Curran Associates, Inc., 2023).

39. Zhou, Y., Smith, B. H. & Sharpee, T. O. Hyperbolic geometry of the olfactory space. Science Advances 4, eaaq1458 (2018).

40. Giaffar, H., Shuvaev, S., Rinberg, D. & Koulakov, A. A. The primacy model and the structure of olfactory space. PLOS Computational Biology 20, e1012379 (2024).

41. Vassar, R. et al. Topographic organization of sensory projections to the olfactory bulb. Cell 79, 981–991 (1994).

42. Shepherd, G. M. Synaptic organization of the mammalian olfactory bulb. Physiological Reviews 52, 864–917 (1972).

43. Soucy, E. R., Albeanu, D. F., Fantana, A. L., Murthy, V. N. & Meister, M. Precision and diversity in an odor map on the olfactory bulb. Nature Neuroscience 12, 210–220 (2009).

44. Murthy, V. N. Olfactory maps in the brain. Annual Review of Neuroscience 34, 233–258 (2011).

45. Rokni, D., Hemmelder, V., Kapoor, V. & Murthy, V. N. An olfactory cocktail party: figure-ground segregation of odorants in rodents. Nature Neuroscience 17, 1225–1232 (2014).

46. Badel, L., Ohta, K., Tsuchimoto, Y. & Kazama, H. Decoding of context-dependent olfactory behavior in *Drosophila*. Neuron 91, 155–167 (2016).

47. Parnas, M., Lin, A. C., Huetteroth, W. & Miesenböck, G. Odor discrimination in *Drosophila*: from neural population codes to behavior. Neuron 79, 932–944 (2013).

48. Uchida, N. & Mainen, Z. F. Speed and accuracy of olfactory discrimination in the rat. Nature Neuroscience 6, 1224–1229 (2003).

49. Cleland, T. A., Morse, A., Yue, E. L. & Linster, C. Behavioral models of odor similarity. Behavioral Neuroscience 116, 222–231 (2002).

50. Johnson, B. A. & Leon, M. Chemotopic odorant coding in a mammalian olfactory system. Journal of Comparative Neurology 503, 1–34 (2007).

51. Linster, C. et al. Perceptual correlates of neural representations evoked by odorant enantiomers. Journal of Neuroscience 21, 9837–9843 (2001).

52. Laska, M., Trolp, S. & Teubner, P. Odor structure-activity relationships compared in human and nonhuman primates. Behavioral Neuroscience 113, 998–1007 (1999).

53. Bhattacharjee, A. S. et al. Similarity and strength of glomerular odor representations define a neural metric of sniff-invariant discrimination time. Cell Reports 28, 2966–2978.e5 (2019).

54. Ai, M. et al. Acid sensing by the *Drosophila* olfactory system. Nature 468, 691–695 (2010).

55. Dweck, H. K. M., Ebrahim, S. A. M., Farhan, A., Hansson, B. S. & Stensmyr, M. C. Olfactory preference for egg laying on citrus substrates in *Drosophila*. Current Biology 23, 2472–2480 (2013).

56. Schlief, M. L. & Wilson, R. I. Olfactory processing and behavior downstream from highly selective receptor neurons. Nature Neuroscience 10, 623–630 (2007).

57. Suh, G. S. B. et al. A single population of olfactory sensory neurons mediates an innate avoidance behaviour in *Drosophila*. Nature 431, 854–859 (2004).

58. Semmelhack, J. L. & Wang, J. W. Select Drosophila glomeruli mediate innate olfactory attraction and aversion. Nature 459, 218–223 (2009).

59. Peng, Y. et al. Sweet and bitter taste in the brain of awake behaving animals. Nature 527, 512–515 (2015).

60. Stowers, L. & Liberles, S. D. State-dependent responses to sex pheromones in mouse. Current Opinion in Neurobiology 38, 74–79 (2016).

61. Li, Q. & Liberles, S. D. Aversion and attraction through olfaction. Current Biology 25, R120–R129 (2015).

62. Dewan, A., Pacifico, R., Zhan, R., Rinberg, D. & Bozza, T. Non-redundant coding of aversive odours in the main olfactory pathway. Nature 497, 486–489 (2013).

63. Liberles, S. D. & Buck, L. B. A second class of chemosensory receptors in the olfactory epithelium. Nature 442, 645–650 (2006).

64. Sakurai, T. et al. Identification and functional characterization of a sex pheromone receptor in the silkmoth *Bombyx mori*. Proceedings of the National Academy of Sciences of the United States of America 101, 16653–16658 (2004).

65. Datta, S. R. et al. The *Drosophila* pheromone cva activates a sexually dimorphic neural circuit. Nature 452, 473–477 (2008).

66. Park, S.-K. et al. Reduction of trimethylamine off-odor by lactic acid bacteria isolated from korean traditional fermented food and their in situ application. Journal of Microbiology and Biotechnology 30, 1510–1515 (2020).

67. Dan, T. et al. Characterization of volatile compounds in fermented milk using solid-phase microextraction methods coupled with gas chromatography-mass spectrometry. Journal of Dairy Science 100, 2488–2500 (2017).

68. Jeanne, J. M., Fisek, M. & Wilson, R. I. The organization of projections from olfactory glomeruli onto higher-order neurons. Neuron 98, 1198–1213.e6 (2018).

69. Clepce, M. et al. The psychophysical assessment of odor valence: Does an anchor stimulus influence the hedonic evaluation of odors? Chemical Senses 39, 17–25 (2014).

70. Qian, W. W., Park, K., Eiting, T. P., Bolding, K. A. & Franks, K. M. Metabolic activity organizes olfactory representations. eLife 12, e82502 (2023).

71. Wilson, C. D., Serrano, G. O., Koulakov, A. A. & Rinberg, D. A primacy code for odor identity. Nature Communications 8, 1477 (2017).

72. Tank, D. W. & Hopfield, J. J. Neural computation by concentrating information in time. Proceedings of the National Academy of Sciences of the United States of America 84, 1896–1900 (1987).

73. Hopfield, J. J. Pattern recognition computation using action potential timing for stimulus representation. Nature 376, 33–36 (1995).

74. Chong, E. et al. Manipulating synthetic optogenetic odors reveals the coding logic of olfactory perception. Science 368, eaba2357 (2020).

75. Chen, Y. et al. High-throughput sequencing of single neuron projections reveals spatial organization in the olfactory cortex. Cell 185, 4117–4134.e28 (2022).

76. Chen, C.-F. F. et al. Nonsensory target-dependent organization of piriform cortex. Proceedings of the National Academy of Sciences of the United States of America 111, 16931–16936 (2014).

77. Zeppilli, S. et al. Molecular characterization of projection neuron subtypes in the mouse olfactory bulb. eLife 10, e65445 (2021).

78. Hagiwara, A., Pal, S. K., Sato, T. F., Wienisch, M. & Murthy, V. N. Optophysiological analysis of associational circuits in the olfactory cortex. Frontiers in Neural Circuits 6, 18 (2012).

79. Grimaud, J., Dorrell, W., Pehlevan, C. & Murthy, V. N. Bilateral alignment of receptive fields in the olfactory cortex. bioRxiv 2020.02.24.960922 (2021). Preprint.

80. Wanner, A. A. & Friedrich, R. W. Whitening of odor representations by the wiring diagram of the olfactory bulb. Nature Neuroscience 23, 433–442 (2020).

81. Amoore, J. E. Stereochemical and vibrational theories of odour. Nature 233, 270–271 (1971).

82. Amoore, J. E., Palmieri, G. & Wanke, E. Molecular shape and odour: Pattern analysis by papa. Nature 216, 1084–1087 (1967).

83. Haddad, R. et al. A metric for odorant comparison. Nature Methods 5, 425–429 (2008).

84. Schiffman, S. S. Contributions to the physicochemical dimensions of odor: A psychophysical approach. Annals of the New York Academy of Sciences 237, 164–183 (1974).

85. Schiffman, S. S. Physicochemical correlates of olfactory quality. Science 185, 112–117 (1974).

86. Su, C.-Y., Menuz, K. & Carlson, J. R. Olfactory perception: Receptors, cells, and circuits. Cell 139, 45–59 (2009).

87. Zarzo, M. & Stanton, D. T. Understanding the underlying dimensions in perfumers’ odor perception space as a basis for developing meaningful odor maps. *Attention, Perception*, & Psychophysics 71, 225–247 (2009).

88. Pashkovski, S. L. et al. Structure and flexibility in cortical representations of odour space. Nature 583, 253–258 (2020).

89. Chae, H. et al. Mosaic representations of odors in the input and output layers of the mouse olfactory bulb. Nature Neuroscience 22, 1306–1317 (2019).

90. Fantana, A. L., Soucy, E. R. & Meister, M. Rat olfactory bulb mitral cells receive sparse glomerular inputs. Neuron 59, 802–814 (2008).

91. Wachowiak, M. & Cohen, L. B. Representation of odorants by receptor neuron input to the mouse olfactory bulb. Neuron 32, 723–735 (2001).

92. Uchida, N., Takahashi, Y. K., Tanifuji, M. & Mori, K. Odor maps in the mammalian olfactory bulb: domain organization and odorant structural features. Nature Neuroscience 3, 1035–1043 (2000).

93. Bozza, T., McGann, J. P., Mombaerts, P. & Wachowiak, M. In vivo imaging of neuronal activity by targeted expression of a genetically encoded probe in the mouse. Neuron 42, 9–21 (2004).

94. Banerjee, A. et al. An interglomerular circuit gates glomerular output and implements gain control in the mouse olfactory bulb. Neuron 87, 193–207 (2015).

95. Burton, S. D. et al. Mapping odorant sensitivities reveals a sparse but structured representation of olfactory chemical space by sensory input to the mouse olfactory bulb. eLife 11, e80470 (2022).

96. Dhawale, A. K., Hagiwara, A., Bhalla, U. S., Murthy, V. N. & Albeanu, D. F. Non-redundant odor coding by sister mitral cells revealed by light addressable glomeruli in the mouse. Nature Neuroscience 13, 1404–1412 (2010).

97. Koh, M. et al. Axially decoupled photo-stimulation and two photon readout (adept) for mapping functional connectivity of neural circuits. eLife (2026).

98. Hinton, G. E. & Salakhutdinov, R. R. Reducing the dimensionality of data with neural networks. Science 313, 504–507 (2006).

99. Zimnik, A. J. et al. Sparse component analysis: A method that uncovers separable computations within neural population activity. Neuron (2026).

100. Lee, B. K. et al. A principal odor map unifies diverse tasks in olfactory perception. Science 381, 999–1006 (2023).

101. Pellegrino, R. et al. Odors smell like their components: A linear framework for predicting olfactory mixture perception. bioRxiv 2026–07 (2026).

102. Anselmi, F., Banerjee, A. & Albeanu, D. F. Patterned photostimulation in the brain. In Douglass,

103. A. D. (ed.) New Techniques in Systems Neuroscience, 235–270 (Springer International Publishing, Cham, 2015).

103. Gill, J. V. et al. Precise holographic manipulation of olfactory circuits reveals coding features determining perceptual detection. Neuron 108, 382–393.e5 (2020).

104. Haddad, R. et al. Olfactory cortical neurons read out a relative time code in the olfactory bulb. Nature Neuroscience 16, 949–957 (2013).

105. Rebello, M. R. et al. Perception of odors linked to precise timing in the olfactory system. PLOS Biology 12, e1002021 (2014).

106. Lin, J. Y., Knutsen, P. M., Muller, A., Kleinfeld, D. & Tsien, R. Y. Reachr: A red-shifted variant of channelrhodopsin enables deep transcranial optogenetic excitation. Nature Neuroscience 16, 1499–1508 (2013).

107. Hooks, B. M., Lin, J. Y., Guo, C. & Svoboda, K. Dual-channel circuit mapping reveals sensorimotor convergence in the primary motor cortex. Journal of Neuroscience 35, 4418–4426 (2015).

108. Vincis, R., Lagier, S., Van De Ville, D., Rodriguez, I. & Carleton, A. Sensory-evoked intrinsic imaging signals in the olfactory bulb are independent of neurovascular coupling. Cell Reports 12, 313–325 (2015).

109. Gurden, H., Uchida, N. & Mainen, Z. F. Sensory-evoked intrinsic optical signals in the olfactory bulb are coupled to glutamate release and uptake. Neuron 52, 335–345 (2006).

110. Wichmann, F. A. & Hill, N. J. The psychometric function: I. fitting, sampling, and goodness of fit. Perception & Psychophysics 63, 1293–1313 (2001).

111. Wichmann, F. A. & Hill, N. J. The psychometric function: Ii. bootstrap-based confidence intervals and sampling. Perception & Psychophysics 63, 1314–1329 (2001).

112. Kingdom, F. A. A. & Prins, N. Psychophysics: A Practical Introduction (Academic Press, 2016).

113. Zou, D.-J. et al. Postnatal refinement of peripheral olfactory projections. Science 304, 1976–1979 (2004).

114. Wang, I.-H. et al. Spatial transcriptomic reconstruction of the mouse olfactory glomerular map suggests principles of odor processing. Nature Neuroscience 25, 484–492 (2022).

115. Bintu, B., Isogai, Y., Jenie, I., Zhuang, X. & Dulac, C. Spatial organization and detection of social odors in mouse primary olfactory system. Cell 189, 3380–3397 (2026).

116. Brann, D. et al. A spatial code governs olfactory receptor choice and aligns sensory maps in the nose and brain. Cell 189, 3358–3379 (2026).

117. Potter, S. M. et al. Structure and emergence of specific olfactory glomeruli in the mouse. The Journal of neuroscience 21, 9713–9723 (2001).

118. Mori, K., Takahashi, Y. K., Igarashi, K. M. & Yamaguchi, M. Maps of odorant molecular features in the mammalian olfactory bulb. Physiological Reviews 86, 409–433 (2006).

119. Meister, M. & Bonhoeffer, T. Tuning and topography in an odor map on the rat olfactory bulb. Journal of Neuroscience 21, 1351–1360 (2001).

120. Yokoi, M., Mori, K. & Nakanishi, S. Refinement of odor molecule tuning by dendrodendritic synaptic inhibition in the olfactory bulb. Proceedings of the National Academy of Sciences of the USA 92, 3371–3375 (1995).

121. Johnson, B. A. et al. Functional mapping of the rat olfactory bulb using diverse odorants reveals modular responses to functional groups and hydrocarbon structural features. Journal of Comparative Neurology 449, 180–194 (2002).

122. Friedrich, R. W. & Korsching, S. I. Combinatorial and chemotopic odorant coding in the zebrafish olfactory bulb visualized by optical imaging. Neuron 18, 737–752 (1997).

123. Stewart, W. B., Kauer, J. S. & Shepherd, G. M. Functional organization of rat olfactory bulb analysed by the 2-deoxyglucose method. Journal of Comparative Neurology 185, 715–734 (1979).

124. Belluscio, L. & Katz, L. C. Symmetry, stereotypy, and topography of odorant representations in mouse olfactory bulbs. Journal of Neuroscience 21, 2113–2122 (2001).

125. Klimpert, N. et al. 3d spatial transcriptomics reveals the molecular structure of input and output pathways in the mouse olfactory bulb. bioRxiv 2025.02.19.639192 (2025). Preprint.

126. Kawai, R. et al. Motor cortex is required for learning but not for executing a motor skill. Neuron 86, 800–812 (2015).

127. Bolding, K. A. & Franks, K. M. Recurrent cortical circuits implement concentration-invariant odor coding. Science 361, eaat6904 (2018).

128. Laughlin, S. B. A simple coding procedure enhances a neuron’s information capacity. Zeitschrift für Naturforschung C 36, 910–912 (1981).

129. Bell, A. J. & Sejnowski, T. J. The ‘independent components’ of natural scenes are edge filters. Vision Research 37, 3327–3338 (1997).

130. Olshausen, B. A. & Field, D. J. Emergence of simple-cell receptive field properties by learning a sparse code for natural images. Nature 381, 607–609 (1996).

131. Lewicki, M. S. Efficient coding of natural sounds. Nature Neuroscience 5, 356–363 (2002).

132. Smith, E. C. & Lewicki, M. S. Efficient auditory coding. Nature 439, 978–982 (2006).

133. Babadi, B. & Sompolinsky, H. Sparseness and expansion in sensory representations. Neuron 83, 1213–1226 (2014).

134. Pehlevan, C. & Sompolinsky, H. Selectivity and sparseness in randomly connected balanced networks. PLOS ONE 9, e89992 (2014).

135. Barlow, H. B. Possible principles underlying the transformation of sensory messages. In Rosen-blith, W. A. (ed.) Sensory Communication, 217–234 (MIT Press, Cambridge, MA, 1961).

136. Pitkow, X. & Meister, M. Decorrelation and efficient coding by retinal ganglion cells. Nature Neuroscience 15, 628–635 (2012).

137. Gjorgjieva, J., Meister, M. & Sompolinsky, H. Functional diversity among sensory neurons from efficient coding principles. PLOS Computational Biology 15, e1007476 (2019).

138. Tesileanu, T., Cocco, S., Monasson, R. & Balasubramanian, V. Adaptation of olfactory receptor abundances for efficient coding. eLife 8, e39279 (2019).

139. Miura, K., Mainen, Z. F. & Uchida, N. Odor representations in olfactory cortex: distributed rate coding and decorrelated population activity. Neuron 74, 1087–1098 (2012).

140. Fukunaga, I., Berning, M., Kollo, M., Schmaltz, A. & Schaefer, A. T. Two distinct channels of olfactory bulb output. Neuron 75, 320–329 (2012).

141. Gschwend, O. et al. Neuronal pattern separation in the olfactory bulb improves odor discrimination learning. Nature Neuroscience 18, 1474–1482 (2015).

142. Otazu, G. H., Chae, H., Davis, M. B. & Albeanu, D. F. Cortical feedback decorrelates olfactory bulb output in awake mice. Neuron 86, 1461–1477 (2015).

143. Chae, H., Banerjee, A., Dussauze, M. & Albeanu, D. F. Long-range functional loops in the mouse olfactory system and their roles in computing odor identity. Neuron 110, 3970–3985.e7 (2022).

144. Boyd, A. M., Kato, H. K., Komiyama, T. & Isaacson, J. S. Broadcasting of cortical activity to the olfactory bulb. Cell Reports 10, 1032–1039 (2015).

145. Grabska-Barwinska, A., et al. A probabilistic approach to demixing odors. Nature Neuroscience 20, 98–106 (2017).

146. Arevian, A. C., Kapoor, V. & Urban, N. N. Activity-dependent gating of lateral inhibition in the mouse olfactory bulb. Nature Neuroscience 11, 80–87 (2008).

147. Geramita, M. A., Burton, S. D. & Urban, N. N. Distinct lateral inhibitory circuits drive parallel processing of sensory information in the mammalian olfactory bulb. eLife 5 (2016).

148. Padmanabhan, K. & Urban, N. N. Intrinsic biophysical diversity decorrelates neuronal firing while increasing information content. Nature Neuroscience 13, 1276–1282 (2010).

149. Oswald, A.-M. & Urban, N. N. There and back again: the corticobulbar loop. Neuron 76, 1045– 1047 (2012).

150. Roland, B., Deneux, T., Franks, K. M., Bathellier, B. & Fleischmann, A. Odor identity coding by distributed ensembles of neurons in the mouse olfactory cortex. eLife 6, e26337 (2017).

151. Chu, M. W., Li, W. L. & Komiyama, T. Balancing the robustness and efficiency of odor representations during learning. Neuron 92, 174–186 (2016).

152. Kato, H. K., Chu, M. W., Isaacson, J. S. & Komiyama, T. Dynamic sensory representations in the olfactory bulb: modulation by wakefulness and experience. Neuron 76, 962–975 (2012).

153. Wu, A. et al. Context-dependent plasticity of adult-born neurons regulated by cortical feedback. Science Advances 6, eabc8319 (2020).

154. Shepard, R. N. Toward a universal law of generalization for psychological science. Science 237, 1317–1323 (1987).

155. Maxwell, J. C. On the theory of compound colours, and the relations of the colours of the spectrum. Philosophical Transactions of the Royal Society of London 150, 57–84 (1860).

156. Ostwald, W. Einfuhrung in die Farbenlehre, vol. 26 (Reclam, 1919).

157. Ravia, A. et al. A measure of smell enables the creation of olfactory metamers. Nature 588, 118–123 (2020).

158. Freeman, J. & Simoncelli, E. P. Metamers of the ventral stream. Nature neuroscience 14, 1195– 1201 (2011).

159. McDermott, J. H. & Simoncelli, E. P. Sound texture perception via statistics of the auditory periphery: evidence from sound synthesis. Neuron 71, 926–940 (2011).

160. Feather, J., Durango, A., Gonzalez, R. & McDermott, J. Metamers of neural networks reveal divergence from human perceptual systems. Advances in Neural Information Processing Systems 32 (2019).

161. Feather, J., Leclerc, G., Madry, A. & McDermott, J. H. Model metamers reveal divergent invariances between biological and artificial neural networks. Nature neuroscience 26, 2017–2034 (2023).

162. Smear, M., Shusterman, R., O’Connor, R., Bozza, T. & Rinberg, D. Perception of sniff phase in mouse olfaction. Nature 479, 397–400 (2011).

163. Liberles, S. D. Trace amine-associated receptors: ligands, neural circuits, and behaviors. Current Opinion in Neurobiology 34, 1–7 (2015).

164. Dewan, A. et al. Single olfactory receptors set odor detection thresholds. Nature Communications 9, 2887 (2018).

165. Homma, R. & Nagayama, S. A prism method for optical glomerular mapping of the medial olfactory bulb in mice. Frontiers in Neural Circuits 13, 79 (2019).

166. Koulakov, A. A. & Rinberg, D. Sparse incomplete representations: a potential role of olfactory granule cells. Neuron 72, 124–136 (2011).

167. Abraham, N. M. et al. Synaptic inhibition in the olfactory bulb accelerates odor discrimination in mice. Neuron 65, 399–411 (2010).

168. Kohler, W. Gestalt psychology: An introduction to new concepts in modern psychology (WW Norton & Company, 1970).

169. Koffka, K. Principles of Gestalt Psychology (routledge, 2013).

170. Metzger, W. Laws of Seeing (MIT Press, Cambridge, MA, 2006). Translated by L. Spillmann, S. Lehar, M. Stromeyer and M. Wertheimer. Original work published 1936 as *Gesetze des Sehens*.

171. Palmer, S. E. Vision Science: Photons to Phenomenology (MIT Press, Cambridge, MA, 1999).

172. Todorovic, D. Gestalt principles. Scholarpedia 3, 5345 (2008).

173. Bregman, A. S. Auditory Scene Analysis: The Perceptual Organization of Sound (MIT Press, Cambridge, MA, 1990).

174. Gallace, A. & Spence, C. To what extent do gestalt grouping principles influence tactile perception? Psychological bulletin 137, 538 (2011).

175. Sell, C. S. On the unpredictability of odor. Angewandte Chemie International Edition 45, 6254– 6261 (2006).

176. Adam, Y. & Mizrahi, A. Long-term imaging reveals dynamic changes in the neuronal composition of the glomerular layer. J. Neurosci. 31, 7967–7973 (2011).

177. Machado, S., Mercier, V. & Chiaruttini, N. Limeseg: a coarse-grained lipid membrane simulation for 3d image segmentation. BMC bioinformatics 20, 2 (2019).

178. Danskin, B. et al. Optogenetics in mice performing a visual discrimination task: measurement and suppression of retinal activation and the resulting behavioral artifact. PLoS One 10, e0144760 (2015).

179. Zhu, K. W. et al. Decoding the olfactory map through targeted transcriptomics links murine olfactory receptors to glomeruli. Nature Communications 13, 5137 (2022).

180. Mori, K., Nagao, H. & Yoshihara, Y. The olfactory bulb: coding and processing of odor molecule information. Science 286, 711–715 (1999).

181. Kingma, D. P. & Ba, J. Adam: A method for stochastic optimization. arXiv preprint arXiv:1412.6980 (2014).

