## Supplementary Information for "An odour-defined low-dimensional receptor space for olfactory perception"

[1]Cold Spring Harbor Laboratory, Cold Spring Harbor, NY, 11724, USA
[2]Princeton Neuroscience Institute, Princeton University, NJ, USA
[3]CSHL School for Biological Sciences, Cold Spring Harbor, NY, 11724, USA
[*]Corresponding authors e-mails: wbast@cshl.edu; tatiana.engel@princeton.edu; albeanu@cshl.edu


December 5, 2026

#### Contents


**1 Supplementary Tables** **2**

**2 Supplementary Figures** **5**

### 1 Supplementary Tables

**Supplementary Table 1. Model comparison across all expert mice.**
Values are medians across expert mice ($n = 5$). AICc, corrected Akaike information criterion; BIC, Bayesian information criterion; Dev, deviance; RMS, root-mean-square error; $R^2$, coefficient of determination; $R^2_{\text{adj}}$, adjusted coefficient of determination. Shading indicates the favoured model.

Favoured model

| | Model selection | | | Goodness of fit | | |
|---|---|---|---|---|---|---|
| | AICc | BIC | Dev | RMS | $R^2$ | $R^2_{\text{adj}}$ |
| Independent weights | −31.06 | −28.23 | 39.77 | 0.31 | 0.88 | 0.83 |
| Overlap | −25.98 | −25.20 | 80.44 | 0.53 | 0.47 | 0.47 |

**Supplementary Table 2. Correlation statistics for dependence of glomerular perceptual weights on physical glomerular attributes.**
$r_{\text{Pears}}$, Pearson correlation; $\rho_{\text{Sp}}$, Spearman correlation; $R^2$, coefficient of determination; $R^2_{\text{adj}}$, adjusted coefficient of determination. Bootstrap, 10,000 iterations; jackknife, 5,000 iterations. n.s., not significant at $p > 0.05$.

| | Glomerular volume | | | | Opsin expression levels | | | | Glomerular exposed area | | | |
|---|---|---|---|---|---|---|---|---|---|---|---|---|
| | $r_{\text{Pears}}$ | $\rho_{\text{Sp}}$ | $R^2$ | $R^2_{\text{adj}}$ | $r_{\text{Pears}}$ | $\rho_{\text{Sp}}$ | $R^2$ | $R^2_{\text{adj}}$ | $r_{\text{Pears}}$ | $\rho_{\text{Sp}}$ | $R^2$ | $R^2_{\text{adj}}$ |
| Mouse #1 | −0.34 | n.s. | 0.13 | 0.01 | n.s. | n.s. | 0.06 | −0.07 | −0.42 | n.s. | 0.20 | 0.08 |
| Mouse #2 | n.s. | n.s. | 0.05 | −0.08 | n.s. | n.s. | 0.01 | −0.13 | 0.34 | 0.53 | 0.14 | 0.01 |
| Mouse #3 | −0.46 | −0.42 | 0.24 | 0.13 | n.s. | n.s. | 0.04 | −0.09 | −0.45 | −0.45 | 0.23 | 0.12 |
| Mouse #4 | n.s. | n.s. | 0.06 | −0.07 | n.s. | n.s. | 0.07 | −0.06 | n.s. | n.s. | 0.06 | −0.07 |
| Mouse #5 | n.s. | n.s. | 0.23 | 0.12 | n.s. | n.s. | 0.06 | −0.07 | 0.60 | n.s. | 0.37 | 0.28 |

**Supplementary Table 3. Correlation statistics for dependence of glomerular perceptual weights on glomerular location.**
$r_{\text{Pears}}$, Pearson correlation; $\rho_{\text{Sp}}$, Spearman correlation; $R^2$, coefficient of determination; $R^2_{\text{adj}}$, adjusted coefficient of determination. Bootstrap, 10,000 iterations; n.s., not significant at $p > 0.05$.

| | ML axis | | | | AP axis | | | |
|---|---|---|---|---|---|---|---|---|
| | $r_{\text{Pears}}$ | $\rho_{\text{Sp}}$ | $R^2$ | $R^2_{\text{adj}}$ | $r_{\text{Pears}}$ | $\rho_{\text{Sp}}$ | $R^2$ | $R^2_{\text{adj}}$ |
| Mouse #1 | n.s. | n.s. | 0.04 | −0.10 | −0.63 | −0.56 | 0.42 | 0.33 |
| Mouse #2 | n.s. | n.s. | 0.02 | −0.12 | −0.61 | n.s. | 0.38 | 0.29 |
| Mouse #3 | n.s. | n.s. | 0.05 | −0.08 | −0.42 | n.s. | 0.19 | 0.07 |
| Mouse #4 | n.s. | n.s. | 0.06 | −0.07 | n.s. | n.s. | 0.06 | −0.08 |
| Mouse #5 | 0.64 | 0.67 | 0.41 | 0.32 | −0.45 | −0.57 | 0.21 | 0.09 |

**Supplementary Table 4. Distance correlation $D_{Corr}$ statistics for $d_{glom}$ and glomerular perceptual weights.**
Summary statistics of the bootstrapped $D_{\text{Corr}}$ distribution for each expert mouse (10,000 iterations; Methods). $\text{Q}_1$, first quartile; Med., median; $\text{Q}_3$, third quartile; $\mu \pm \sigma$, mean ± standard deviation; skew., skewness; kurt., kurtosis; $p_{\text{ind.}}$, $p$ value for the test of statistical independence between $d_{\text{glom}}$ and glomerular perceptual weights.

| | Five-number summary | | | | | Distribution | | | |
|---|---|---|---|---|---|---|---|---|---|
| | min. | $Q_1$ | Med. | $Q_3$ | max. | $\mu \pm \sigma$ | skew. | kurt. | $p_{\text{ind.}}$ |
| Mouse #1 | 0.32 | 0.52 | 0.57 | 0.62 | 0.88 | $0.57 \pm 0.08$ | 0.12 | 3.16 | $< 10^{-12}$ |
| Mouse #2 | 0.35 | 0.44 | 0.47 | 0.52 | 0.75 | $0.49 \pm 0.06$ | 0.94 | 3.82 | $< 10^{-16}$ |
| Mouse #3 | 0.31 | 0.46 | 0.49 | 0.54 | 0.76 | $0.50 \pm 0.06$ | 0.56 | 3.32 | $< 10^{-16}$ |
| Mouse #4 | 0.25 | 0.47 | 0.54 | 0.62 | 0.91 | $0.54 \pm 0.09$ | −0.02 | 2.49 | $< 10^{-08}$ |
| Mouse #5 | 0.40 | 0.57 | 0.62 | 0.67 | 0.86 | $0.62 \pm 0.07$ | −0.06 | 2.66 | $< 10^{-18}$ |

**Supplementary Table 5. List of odorants.**

| № | Odorant | № | Odorant | № | Odorant |
|---|---|---|---|---|---|
| 1 | *trans*,*trans*-2,4-Decadienal | 42 | Phenylethyl acetate | 83 | Di-*n*-butyl ketone |
| 2 | Propyl tiglate | 43 | Ethyl acrylate | 84 | Ethyl decanoate |
| 3 | Valeraldehyde (pentanal) | 44 | Carvyl acetate (–) | 85 | Isobutyric acid |
| 4 | 2,3-Pentanedione | 45 | Ethyl 2-methylbutyrate | 86 | Pentyl methyl ketone |
| 5 | Ethyl caproate (ethyl hexanoate) | 46 | Pyridine | 87 | Benzene |
| 6 | Allyl butyrate | 47 | Furfuryl hexanoate | 88 | Methyl salicylate |
| 7 | Ethyl valerate (ethyl pentanoate) | 48 | *trans*-2-Hexenol | 89 | Ethyl benzoate |
| 8 | 2,3-Diethylpyrazine | 49 | Furfuryl butyrate | 90 | Isobutyl acetate (isobutyl ester) |
| 9 | Hexanal | 50 | 2,3-Dimethoxybenzaldehyde (solid) | 91 | Isobutyl propionate |
| 10 | Ethyl heptanoate | 51 | Furfuryl pentanoate | 92 | 4-Methylanisole |
| 11 | Heptaldehyde (heptanal) | 52 | 2-Isobutylthiazole | 93 | Isobutylamine |
| 12 | Allyl tiglate | 53 | Methyl 2-pyrrolyl ketone (solid) | 94 | Furfuryl alcohol |
| 13 | Ethyl tiglate | 54 | 2,4-Dimethylphenol | 95 | 1-Hexanol |
| 14 | Isoamyl acetate | 55 | 2-Methyl-1-propanol | 96 | Isophorone |
| 15 | Methyl tiglate | 56 | Propyl butyrate | 97 | Cyclohexanol |
| 16 | Ethyl 3-mercaptopropionate | 57 | Isobutyraldehyde | 98 | Butyl acetate |
| 17 | 4-Heptanone | 58 | (1*S*)-(–)-Verbenone | 99 | 5-Methyl-2-hexanone (isobutylacetone) |
| 18 | $\gamma$-Terpinene | 59 | 2-Acetylpyridine | 100 | Cyclopentanethiol |
| 19 | Ethyl propionate | 60 | 2,3,5-Trimethylpyrazine | 101 | Benzylideneacetone |
| 20 | Ethyl butyrate | 61 | 2,5-Dimethylpyrazine | 102 | Methacrolein |
| 21 | 1-Pentanol | 62 | 2-Ethylpyrazine | 103 | Cymene (*p*-cymene) |
| 22 | Acetophenone | 63 | 2-Isobutyl-3-methoxypyrazine | 104 | 2-Propanol (isopropanol) |
| 23 | Cyclohexyl acetate | 64 | Ethyl hexanoate | 105 | *o*-Tolualdehyde (2-methylbenzaldehyde) |
| 24 | 4-Isopropylbenzaldehyde | 65 | 2-Ethoxythiazole | 106 | Eucalyptol (1,8-cineole) |
| 25 | Propyl acetate | 66 | (+)-Fenchone | 107 | $\beta$-Citronellol (*R*)-(+) |
| 26 | 1-Propanethiol | 67 | 2-Octanol (*S*)-(+) | 108 | *trans*-2-Hexen-1-al |
| 27 | Cineole | 68 | Phenylacetylene | 109 | 1-Penten-3-ol |
| 28 | 2-Hexanone | 69 | Limonene | 110 | Furfuryl propionate |
| 29 | Isobutyl propionate | 70 | Isovaleraldehyde | 111 | Butyric acid |
| 30 | Hexanoic acid | 71 | 1-Hepten-3-ol | 112 | Ethyl acetate |
| 31 | 1,3-Dimethoxybenzene | 72 | Methyl benzoate | 113 | $\gamma$-Hexalactone |
| 32 | Valeric acid | 73 | Methyl sulfoxide | 114 | *N*,*N*-Dimethylbutylamine |
| 33 | *p*-Anisaldehyde | 74 | Phenyl acetate | 115 | 5-Methylfurfural |
| 34 | Fenchone (–) | 75 | Benzyl alcohol | 116 | Dimethyl trisulfide |
| 35 | Citral (*cis* + *trans*) | 76 | Ethyl 3-hydroxybutyrate | 117 | 1,4-Cineole |
| 36 | Pentyl acetate | 77 | Ethyl *trans*-2-butenoate | 118 | $\delta$-Decalactone |
| 37 | Butyl formate | 78 | Ethyl benzoate | 119 | Propionic acid |
| 38 | Butyl propionate | 79 | Ethyl lactate | 120 | Menthone (–) |
| 39 | 2,4,5-Trimethylthiazole | 80 | $\beta$-Pinene | 121 | 3-Pentanol |
| 40 | 3-Acetyl-2,5-dimethylfuran | 81 | 2-Methylthiazoline | | |
| 41 | 1,4-Dimethoxybenzene (solid) | 82 | Butyl methyl ketone | | |

### 2 Supplementary Figures

#### Supplementary Figure 1

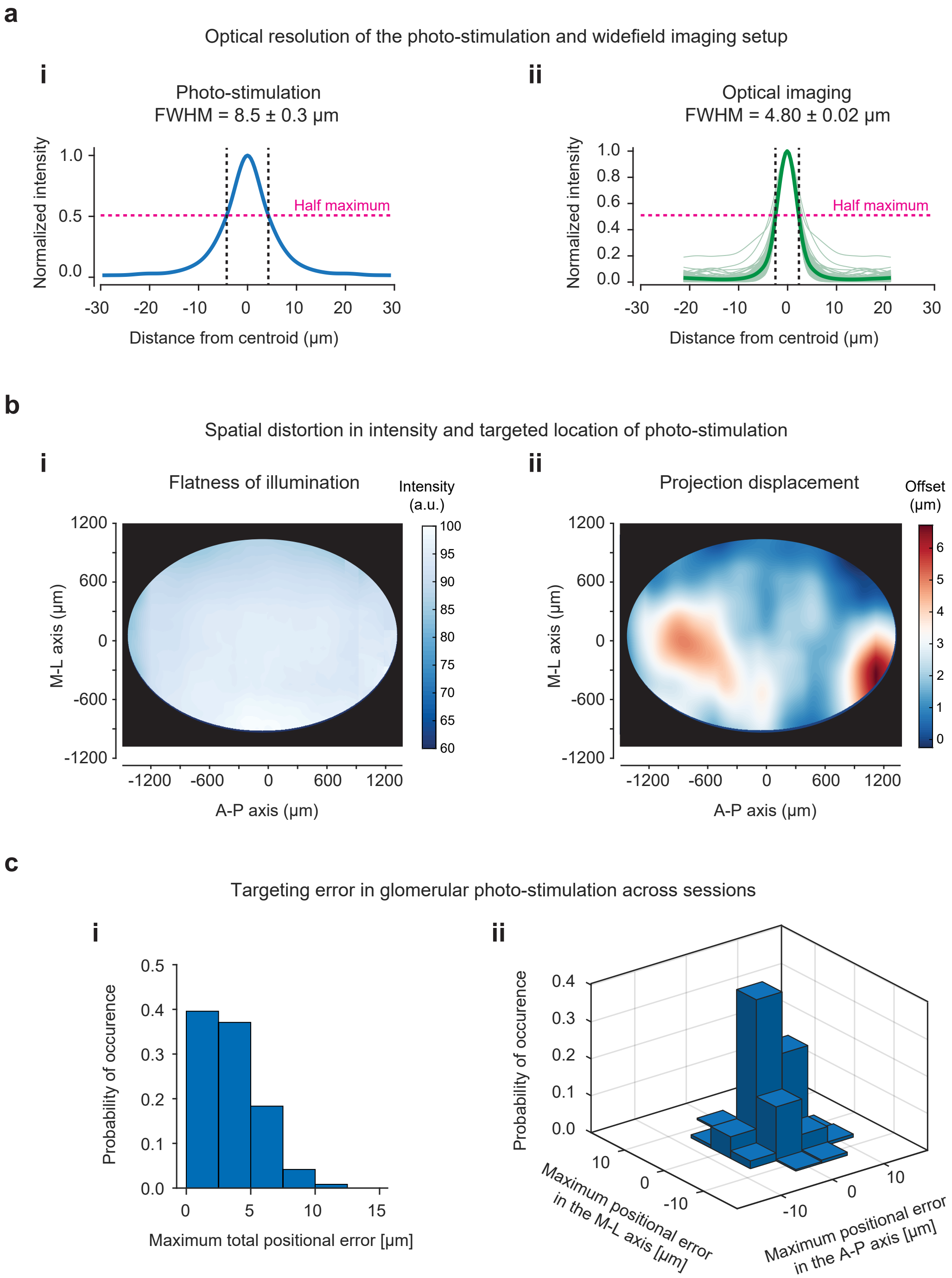

**Supplementary Figure 1. Characterization of optical parameters and across-session reliability of the photo-stimulation and widefield imaging setup. a.** Lateral resolution of the photo-stimulation and widefield imaging setup. (**i**) Lateral resolution of the DLP projector-based photo-stimulation analysed by projecting circular spots of nominal diameter (5 µm) across the field of stimulation and imaging the resulting fluorescence intensity profiles on a thin fluorescein sample. Photo-stimulation resolution was calculated as the averaged full width at half maximum (FWHM) of the normalized fluorescence intensity line profile (blue trace) across spots (FWHM = $8.5 \pm 0.3$ µm, mean $\pm$ sem, n = 12 spots). (**ii**) Lateral resolution (point spread function) of the widefield imaging setup measured by imaging fluorescent microbeads (nominal diameter = 1.1 µm) across the field of view. Optical imaging resolution was calculated as the averaged full width at half maximum (FWHM) of the normalized fluorescence intensity line profile across beads (dark green - average, light green - individual beads, FWHM = $4.80 \pm 0.02$ µm, mean $\pm$ sem, n = 100 beads). **b.** Optical characterization of spatial distortion in intensity and targeted location of photo-stimulation spots across the field of view after correcting for optical aberrations. (**i**) Spatial uniformity of the intensity of photo-stimulation (flatness of illumination) across the field of view. (**ii**) Spatial error in positioning of photo-stimulation spots across the field of view, shown here as the difference between the targeted and actual location of projected light spots. Targeting error varies across the field of view but remained at all times $< 6$ µm ($\sim$2,200 $\times$ 2,800 µm). Note that the available area for photo-stimulation within the rectangular camera field of view was constrained by the circular aperture of a shutter placed in front of the DLP projector. Pixels outside this available field of stimulation are set to black. **c.** Positional uncertainty in targeting photo-stimulation to the same set of identified glomeruli across behavioural sessions. (**i**) Histogram of the net displacement between the actual and estimated centroids of glomerular regions of interest (ROIs) across all identified glomeruli within a hemibulb after registration using anatomical landmarks and glomerular odour response map. The session-specific location of each glomerulus was estimated as the centroid of the glomerular ROIs obtained by intrinsic optical imaging of glomerular responses across the same 5 odorants presented before each session. (**ii**) Same as in (i) but plotted separately for the medial-lateral and anterior-posterior axis. Note that the maximum error on either axis is $< 10$ µm.

### Supplementary Figure 2

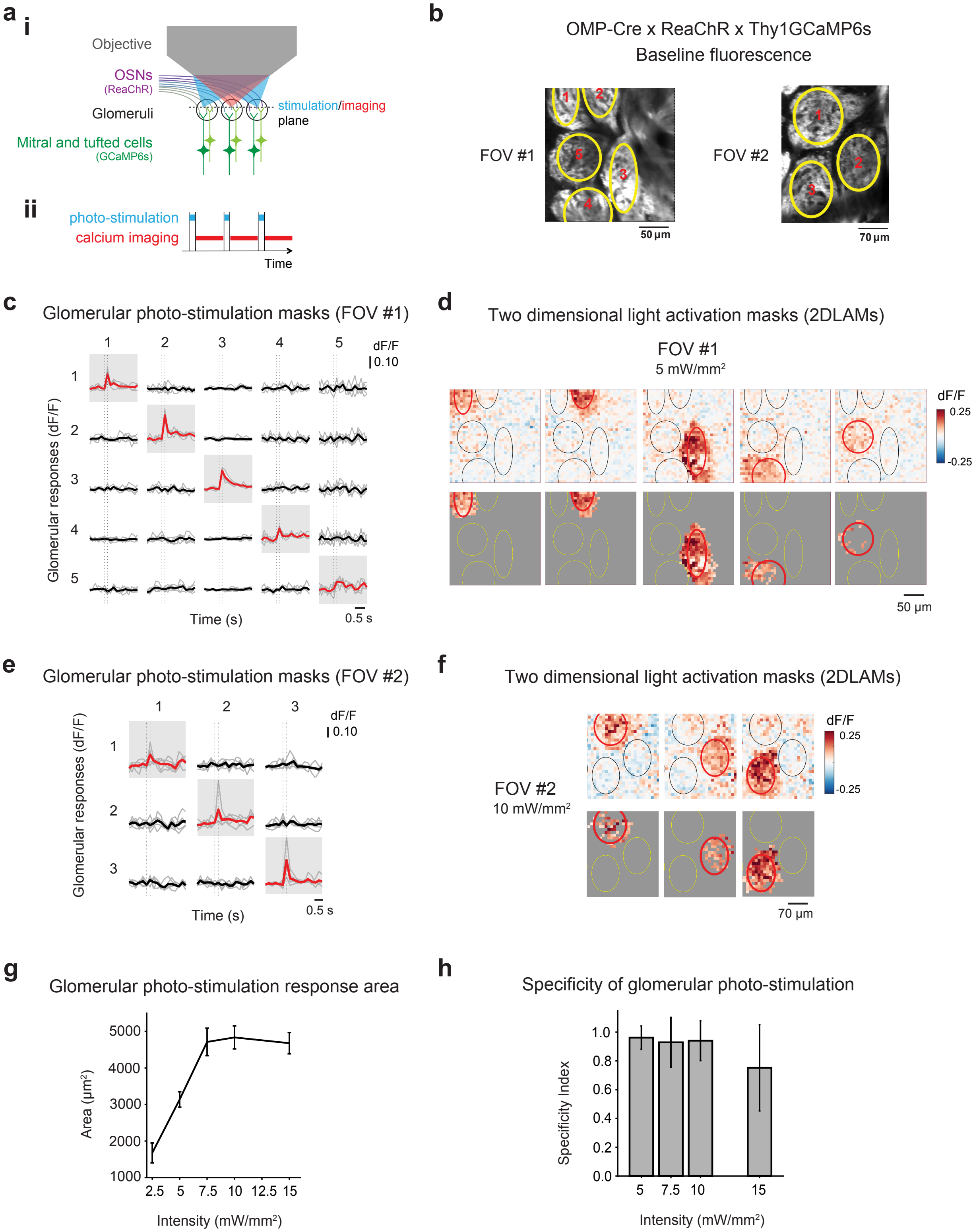

**Supplementary Figure 2. Targeting individual glomeruli by photo-stimulation of axon terminals and monitoring glomerular responses. a.** (**i**) Schematic of the experimental design for assessing the resolution and specificity of glomerular patterned photo-stimulation. We used transgenic mice that express ReaChR in all mature olfactory sensory neurons (OSNs) and GCaMP6s in the mitral and tufted cells (OMP-Cre x floxed-ReaChR-mCitrine x Thy1-GCaMP6s, Methods). We used a custom-built microscope (see Koh et al., 2026) that combines DMD-based pattern stimulation (digital micro-mirror device illuminated with a 480 nm solid-state CW laser) with two photon calcium imaging through the same microscope objective (Olympus 20x, NA 1.0). Two dimensional light masks from the DMD and two-photon imaging are both confined to the glomerular layer. (**ii**) We stimulated individual glomeruli and simultaneously monitored the ensuing neuronal activity in mitral and tufted cell dendrites in the glomerular layer by alternating (strobing) between photo-stimulation (blue) and two photon imaging (red). **b.** Baseline fluorescence in two example glomerular fields of view (FOV#1, FOV#2) from OMP-Cre x ReaChR-mCitrine x Thy1-GCaMP6s mice. Yellow outlines show contours of the glomerular light masks used for photo-stimulation. Numbers identify individual masks whose response maps are shown in **c-f**. **c.** Response matrix of normalized fluorescence changes (dF/F) within glomerular regions of interest upon stimulation of the corresponding glomerular light masks (highlighted in **b**) in the example FOV#1 (grey - individual repeats, black - average across repeats). Red traces show average responses of the target glomerulus. Dotted lines mark the photo-stimulation period. **d.** (Top) Fluorescence changes (two dimensional glomerular light activation maps, 2DLAMs) evoked by photo-stimulating targeted glomeruli (5.0 $mW/mm^2$, 300 ms stimulus duration). (Bottom) Statistically significant photo-stimulation responses shown as rectified 2DLAMs. Non-significant responses were thresholded to grey (Methods). Note that fluorescence responses are localized to the glomerulus that is photo-stimulated (red outline), confirming the spatial specificity of the approach. **e.** Same as in **c** for example FOV#2. **f.** Same as in **d** for example FOV#2. Stimulation intensity = 10.0 $mW/mm^2$. **g.** Average lateral extent (surface area) of glomerular fluorescence responses as a function of increasing photo-stimulation light intensity (2.5 to 15 $mW/mm^2$). Surface area was calculated using only the significantly responsive pixels. The expected surface area of an average glomerulus (diameter = 75 µm) is $\sim$4,400 $µm^2$. **h.** Fraction of significantly responsive pixels that lie within the anatomical boundaries of the photo-stimulated glomerulus as a function of increasing light intensity (5 to 15 $mW/mm^2$, N = 7 mice, 21 FOVs, Methods); error bars represent standard deviation. For the light power used in this study (5 $mW/mm^2$), $>$95% of significantly responsive pixels were within the boundaries of the targeted glomeruli.

### Supplementary Figure 3

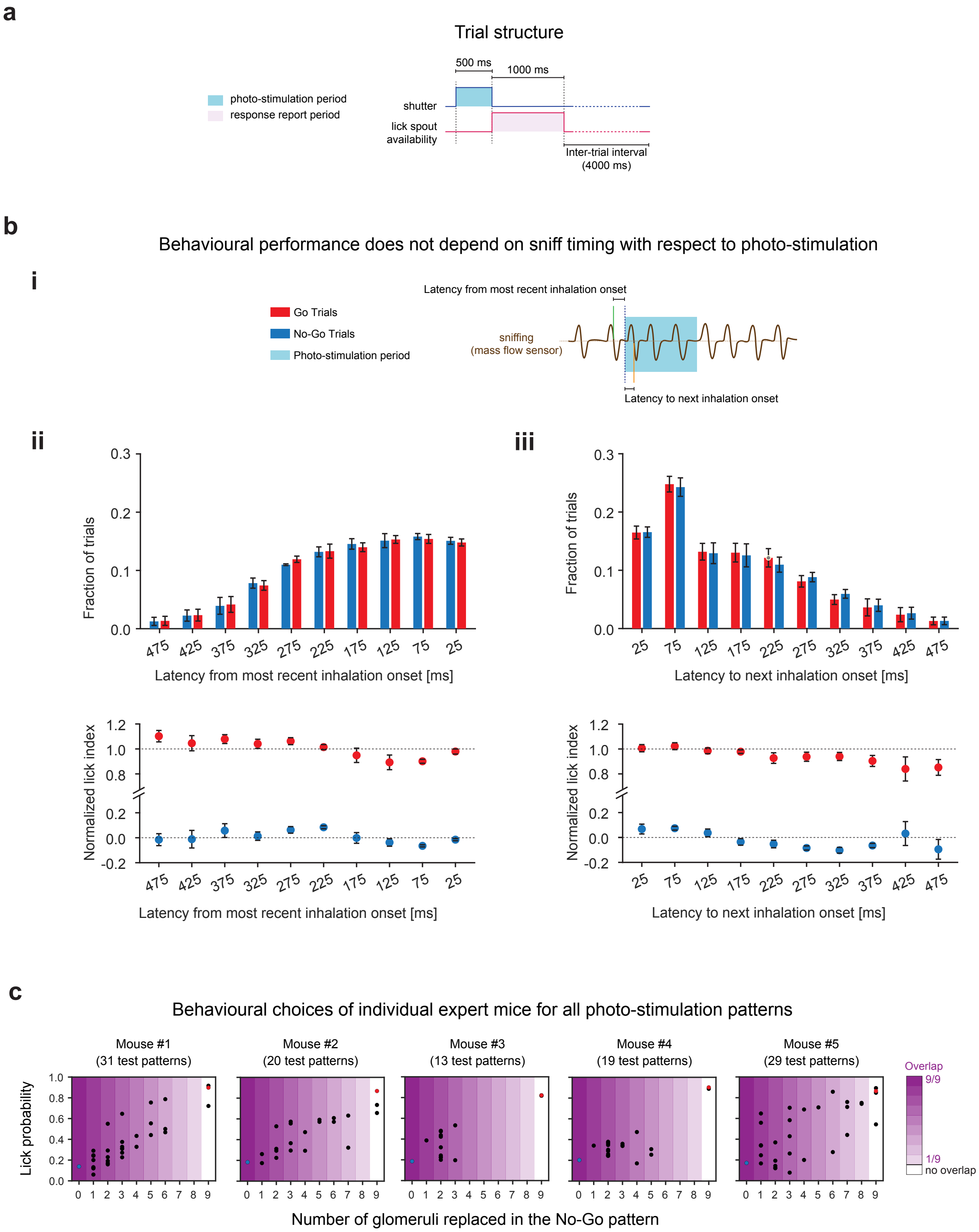

**Supplementary Figure 3. Behavioural performance of individual expert mice as a function of the relative timing between photo-stimulation onset and respiration and across photo-stimulation patterns. a.** Schematic showing the temporal structure of a trial in the Go/No-Go task. All glomeruli within a pattern were activated synchronously by opening the shutter for 500 ms. The spout was held retracted away from the animal's reach during the stimulation period, and brought within tongue reach after the stimulus offset and held in place for 1,000 ms. Consecutive trials were spaced apart by ∼4,000 ms. Additional time-out of ∼20 s was imposed before the start of the next trial if the animal licked in response to the No-Go reference pattern (false alarms). **b.** Behavioural choices of expert mice do not systematically depend on the relative timing of respiration/sniffing with respect to the onset of photo-stimulation. (**i**) Schematic illustrating sniff traces measured using a mass flow sensor with respect to the photo-stimulation period (blue). Upward and downward excursions denote exhalation and inhalation, respectively. Relative latencies between photo-stimulation and sniffing were calculated as the time difference between inhalation start and photo-stimulation onset. (**ii**) (Top) Histogram of the average latency of photo-stimulation from the start of inhalation in the current sniff (n = 4 mice, 44,929 trials). Red and blue bars denote trials for the Go and No-Go patterns, respectively. Error bars represent 95% confidence intervals. (Bottom) Normalized lick response as a function of the latency of photo-stimulation onset from inhalation start in the current sniff. Lick probabilities in each latency bin were normalized for each animal, with 0 and 1 corresponding to the mean lick probabilities across all No-Go (blue dots) and Go (red dots) pattern trials, respectively. (**iii**) Same as in **(ii)** but for the latency of the first inhalation after photo-stimulation onset. **c.** Behavioural responses of individual expert mice for all photo-stimulation patterns. Each dot represents the experimentally measured average lick probability for a given photo-stimulation pattern. Blue, red and black circles represent No-Go, Go and test patterns respectively. Purple shading in the background indicates the degree of overlap with the reference No-Go pattern: overlap decreases systematically as more glomeruli are replaced in the No-Go pattern. Replacing all 9 glomeruli creates patterns that have zero overlap with the reference No-Go pattern (white background). Note that all expert mice lick with high probability for test patterns that have no overlap with the No-Go pattern, even though these patterns do not share any glomeruli with the Go pattern (red circle) either. This is consistent with a behavioural bias towards licking when the stimulus-reward mapping is uncertain.

### Supplementary Figure 4

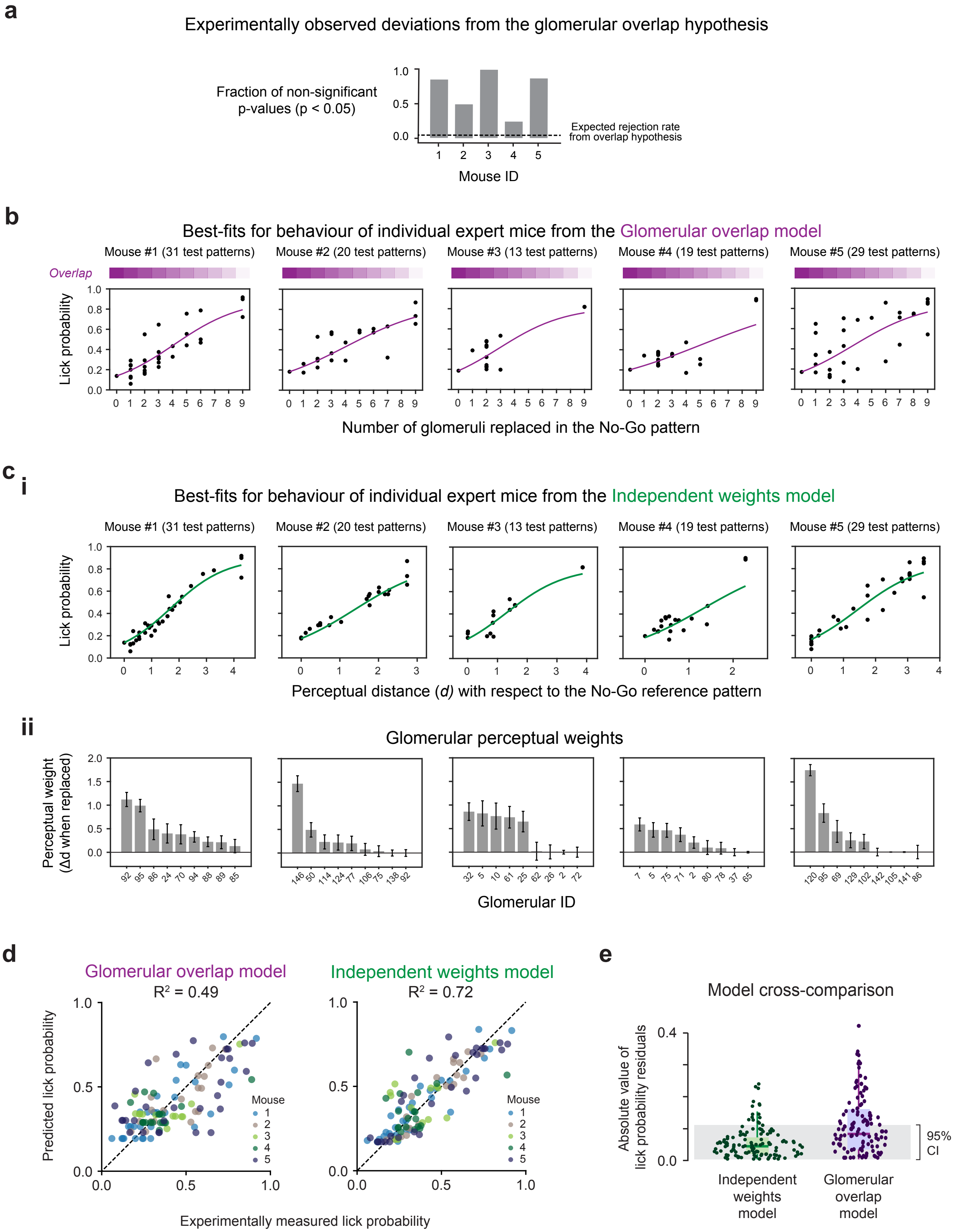

**Supplementary Figure 4. Fitting behavioural data using the glomerular overlap and independent weights models.** **a.** Experimentally observed deviations from the glomerular overlap hypothesis. The glomerular overlap model predicts a single, common $P_{\text{lick}}$ value for all test patterns with a given number of glomerular replacements. For each number of glomerular replacements, we used a chi-squared test to assess whether the experimentally observed lick probabilities measured across test patterns were consistent with a single, $P_{\text{lick}}$ value as expected under the overlap hypothesis. Bars indicate the fraction of tests in each animal for which the null hypothesis (glomerular overlap) was rejected at $p < 0.05$. Dashed line indicates chance level. **b.** Fits obtained from the glomerular overlap model to behavioural data for individual expert mice. Each panel shows the best-fit model predictions for an individual animal (purple line, Methods), alongside the experimentally measured lick probabilities for each test pattern (black dots). Purple boxes represent the decrease in degree of overlap with the reference No-Go pattern with increasing number of glomerular replacements. **c.** **(i)** Same as in **b**, but using the independent glomerular weights model (green line). For clarity, test patterns are ordered with respect to their perceptual distance $d$ from the No-Go pattern instead of the degree of overlap. **(ii)** Fitted glomerular weights in each expert mouse, expressed as the change in perceptual distance $\Delta d$, associated with replacing each glomerulus in the No-Go reference pattern (Methods). **d.** Summary of model predictions of lick probability for all test patterns across all expert mice for the glomerular overlap model (left) and the independent weights model (right). Cross-validated predicted lick probabilities are plotted against experimentally observed values. Each dot denotes an individual test pattern, with colours indicating different expert mice. Across mice, average $R^2 = 0.49$ for the glomerular overlap model and $R^2 = 0.72$ for the independent weights model. **e.** Distributions of absolute fitting residuals (absolute value of the difference between model-fitted and experimentally measured lick probabilities) across all test stimulation patterns and animals for the independent glomerular weights (green) and the glomerular overlap (purple) models. Box-and-whisker plots indicate the median (solid line), interquartile range (box), and $5^{\text{th}}$–$95^{\text{th}}$ percentiles (whiskers). The shaded grey box shows the experimental uncertainty level estimated from a $95\%$ confidence interval (CI), and provides a benchmark for the best-possible model performance.

### Supplementary Figure 5

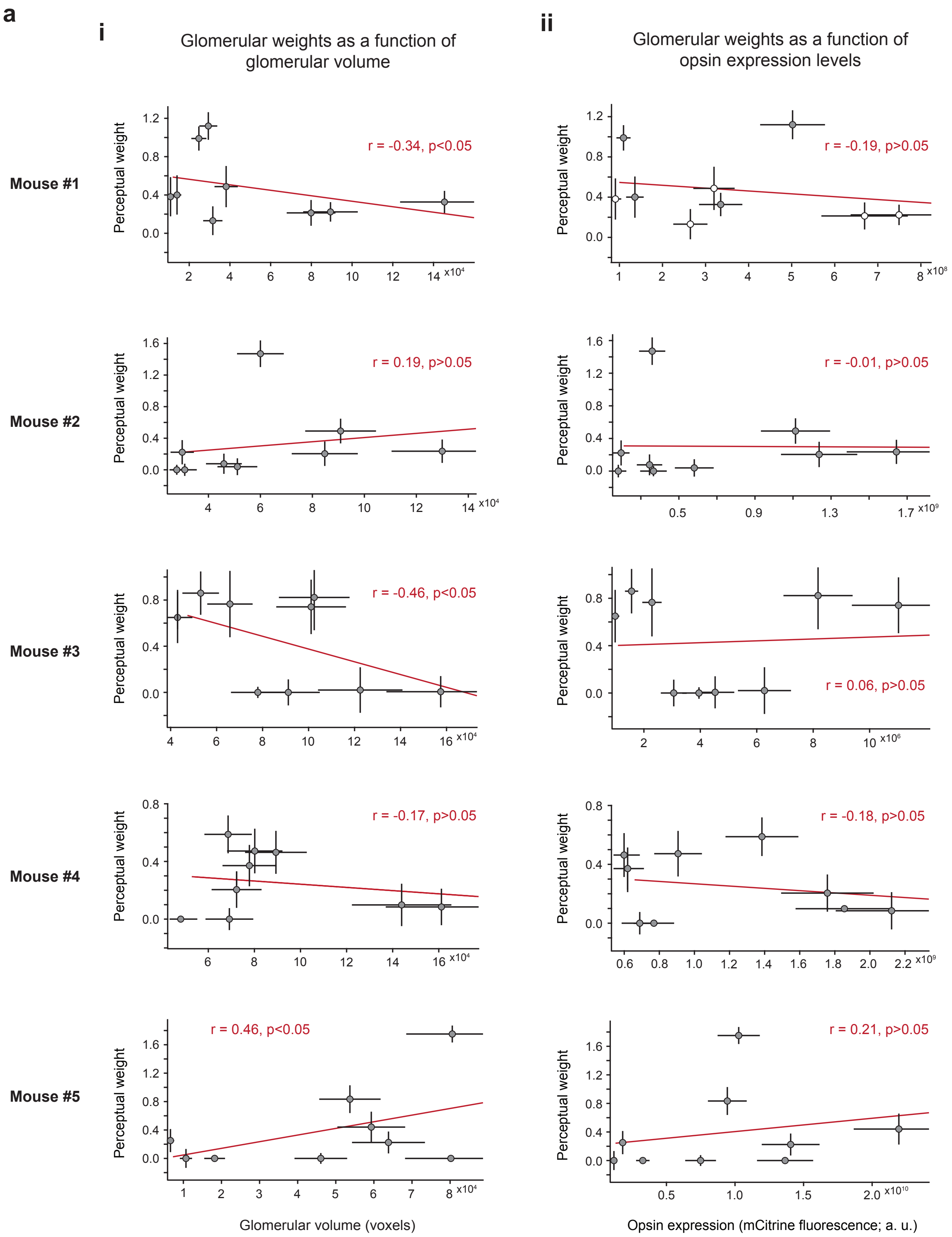

**Supplementary Figure 5. Glomerular perceptual weights as a function of glomerular size and opsin expression. a.** For each No-Go glomerulus in the expert mice, the glomerular perceptual weight is plotted as a function of the glomerular volume **(i)** and opsin expression **(ii)**. Each dot represents a glomerulus. Error bars indicate one standard deviation. Glomerular volume is expressed in number of voxels ($1.1 \times 1.1 \times 1.0$ $\text{µm}^3$) and was assessed from high-resolution anatomical two-photon z-stacks in the glomerular layer (Methods). Opsin expression was assessed by measuring mCitrine fluorescence co-expressed with ReaChR (n = 5 mice). Opsin expression is expressed in arbitrary units (a.u.) and was quantified as the cumulative brightness of all pixels within the segmented volume of a glomerulus (Methods). Across expert mice, glomerular perceptual weights varied idiosyncratically and did not correlate in a systematic manner with glomerular size or opsin expression. Empty circles (Mouse #1) indicate glomeruli for which opsin expression could not be accurately estimated due to technical reasons (see Methods).

### Supplementary Figure 6

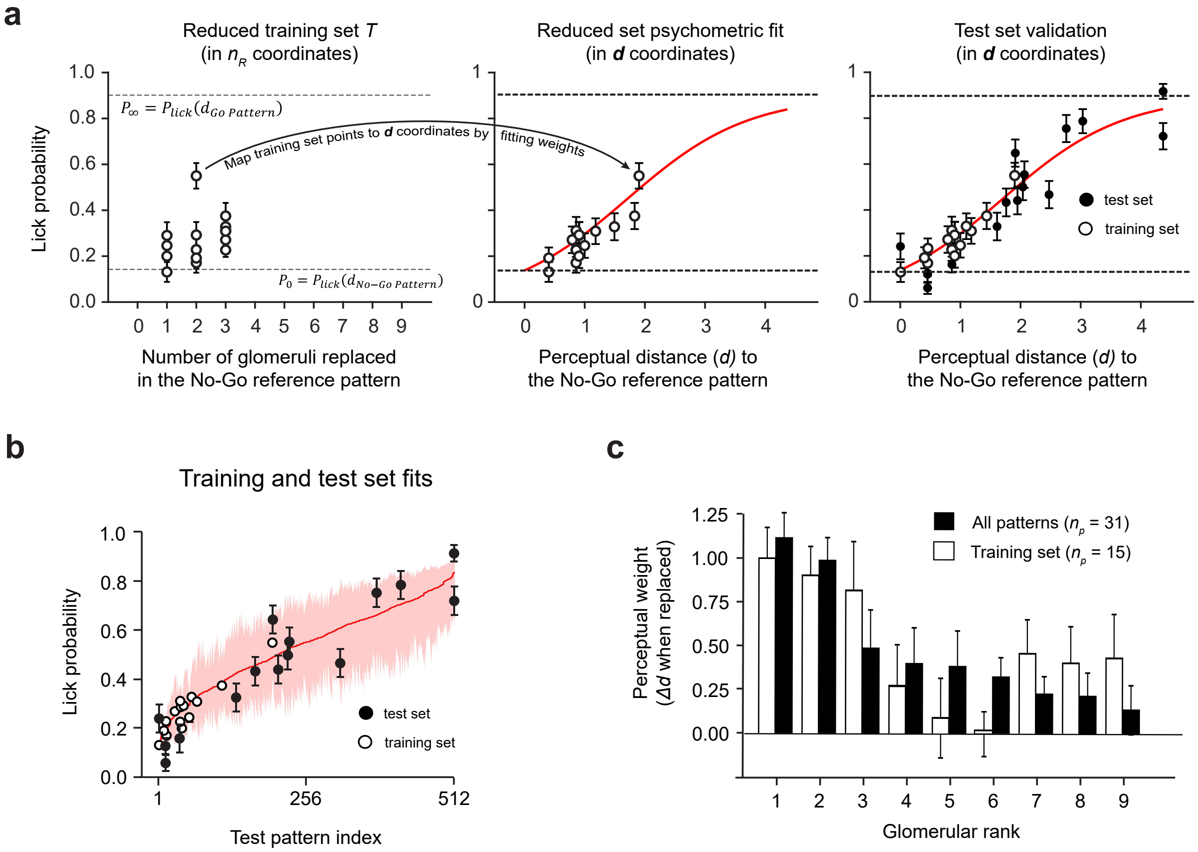

**Supplementary Figure 6. Prospective validation of the independent glomerular weights model. a.** Glomerular weights were estimated from a reduced training set of 15 stimulation patterns involving replacements of 3 or fewer glomeruli and subsequently used to predict behavioural responses to other test patterns containing any number of replacements; (Left) Experimentally measured lick probabilities $P_{\text{lick}}$ for all the test patterns used as the training set (empty circles) for one example expert mouse (Mouse #1). Patterns are plotted along the x-axis with respect to the number of replaced glomeruli within each pattern; (Center) Same data re-plotted with respect to the perceptual distance, $d$, of each pattern from the No-Go reference. $d$ was computed using the glomerular weights fitted using this reduced training set (red line, Methods); (Right) Same representation as in (Center) with the remaining test patterns superimposed to illustrate the relationship between the predictions of the model trained with the reduced data set (red line) and experimentally measured lick probabilities across the complete dataset (filled black circles, Methods). **b.** Predicted lick probabilities for all $2^9 = 512$ possible glomerular replacements in the No-Go pattern given nine glomeruli, ordered by increasing perceptual weight of the replaced glomeruli. Under the independent weights model, the prediction depends only on which No-Go glomeruli are replaced, and not on the identity of the glomeruli substituted in their place. Red line indicates the predicted lick probability for each pattern; light red band represents the range of predicted values obtained by propagating experimental uncertainty in the perceptual weight values obtained from the reduced training set (Methods). Empty and filled circles show the experimentally observed lick probabilities for the same patterns as in (**a**). **c.** Comparison of glomerular weights estimated from the reduced training set (15 patterns, empty bars) and the complete set of test patterns (31 patterns, black bars), showing the consistency of weight estimates between the two approaches.

### Supplementary Figure 7

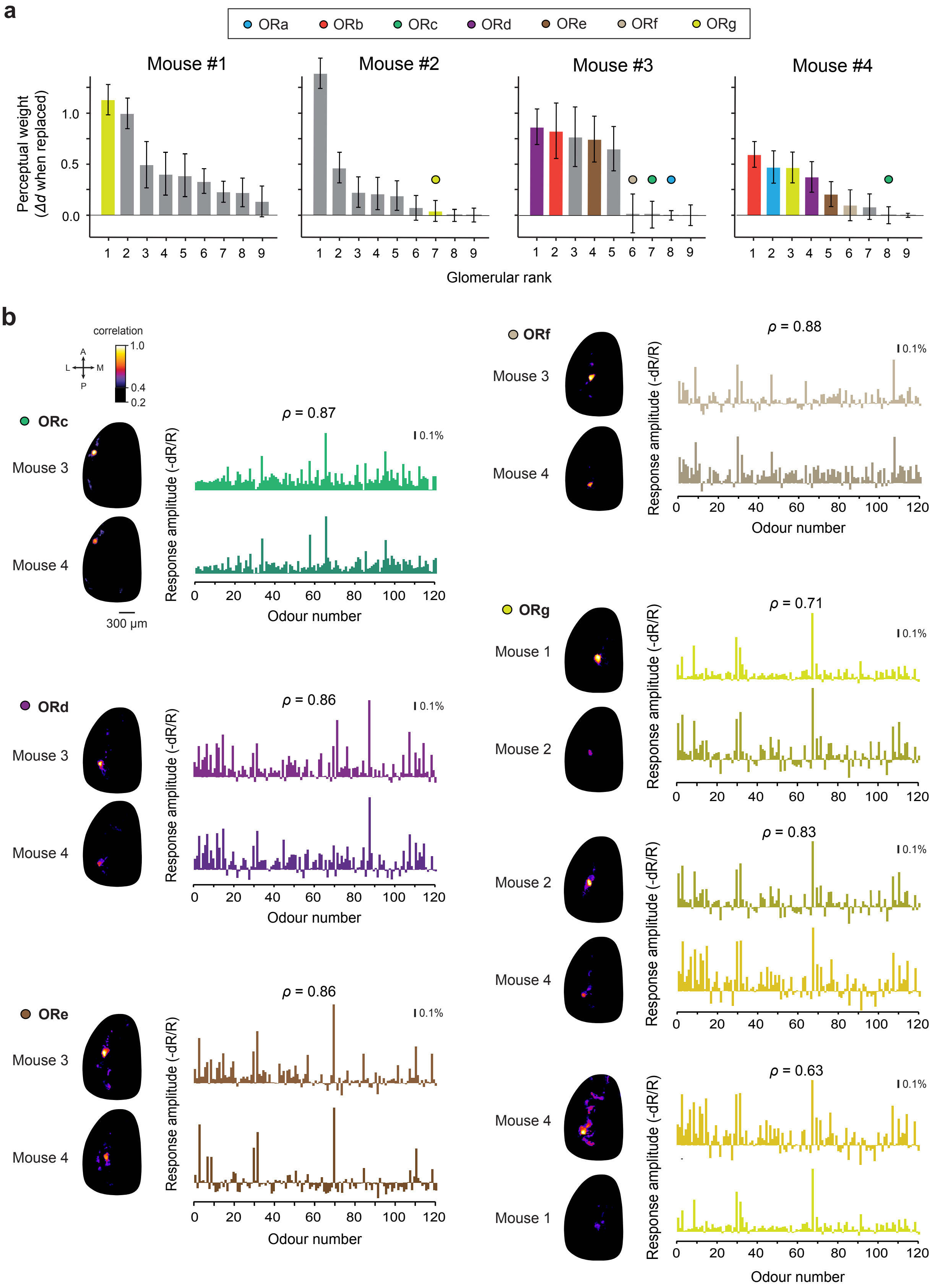

**Supplementary Figure 7. Same glomeruli (ORs) identified based on their high odour response similarity have different perceptual weights when embedded in different No-Go reference patterns. a.** Rank ordering of the No-Go pattern glomeruli in 4 expert mice as a function of their impact in shaping perceptual decisions. Perceptual impact is expressed as the change in perceptual distance, $\Delta d$ upon replacement of the corresponding glomerulus. Colored bars highlight the 7 glomeruli (ORs) that were reliably identified across mice based on their high odour response similarity (Methods). We refer to them here as ORa, ORb, ..., ORg. Note that the perceptual rank of the same glomerulus changes across No-Go patterns in different expert mice. **b.** Pixel-wise correlation maps (*Left*) and odour response spectra (*Right*) of 5 example glomeruli from (**a**) (see Fig. 3a). As expected, functionally matched glomeruli (9 pairs across 4 mice), reside in similar positions across hemibulbs in different mice and are highly similar in their odour response spectra (high Pearson's correlation coefficient, Methods).

### Supplementary Figure 8

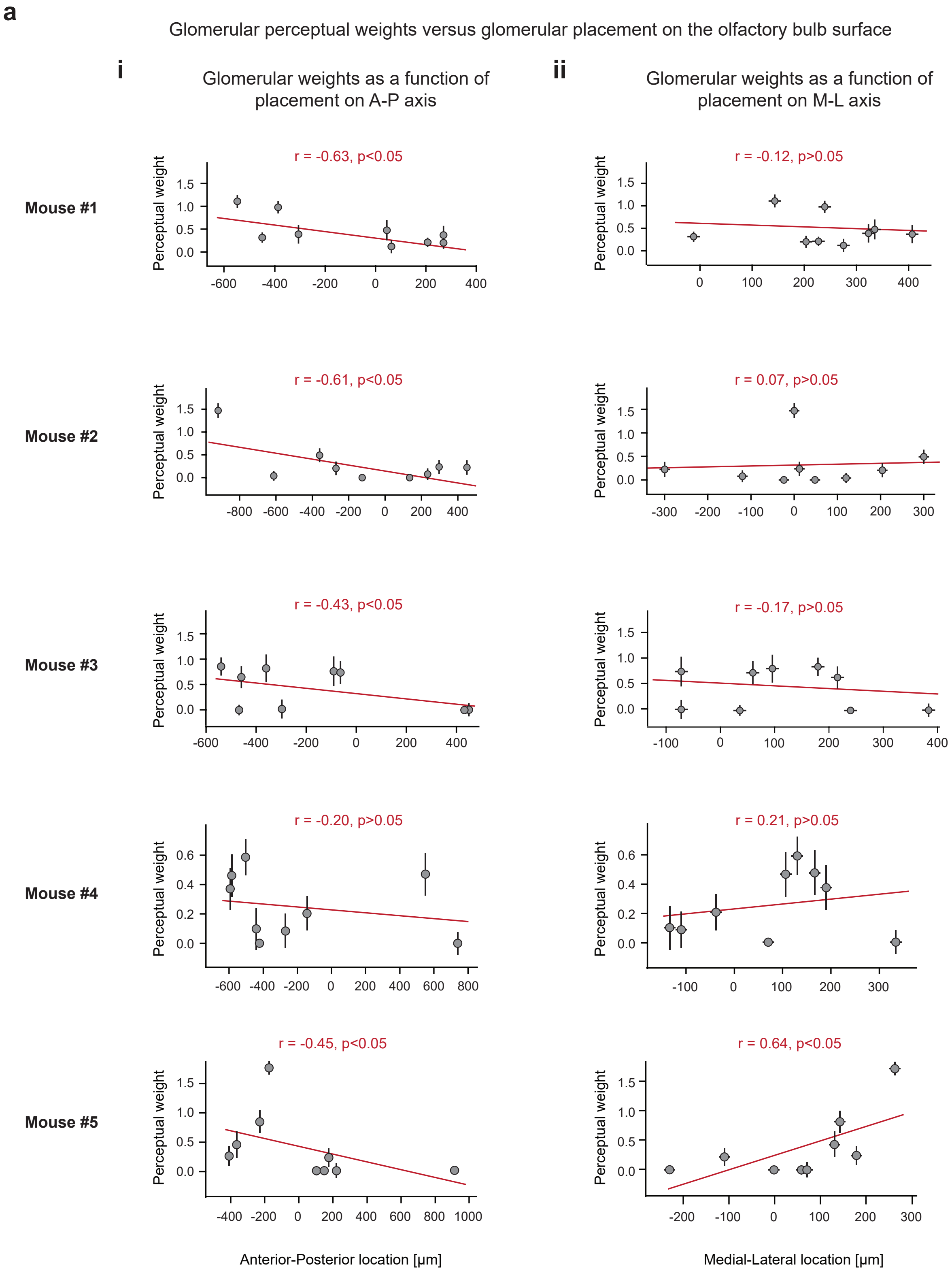

**Supplementary Figure 8. Glomerular perceptual weights as a function of glomerular placement on the olfactory bulb surface. a.** For each No-Go glomerulus in the expert mice, the glomerular perceptual weight is plotted as a function of glomerular placement along the anterior-posterior, A-P **(i)** and medial-lateral, M-L **(ii)** axes of the olfactory bulb. Each dot represents a glomerulus. Error bars indicate one standard deviation. Across expert mice, we observed a mild correlation between glomerular weights and anterior-posterior placement of glomeruli on the bulb surface, and no systematic correlation along the medial-lateral axis ($n = 5$). Note that the A-P axis correlations had no predictive power, performing close to chance in a one-glomerulus-held-out (jackknife) cross-validation analysis (Fig. 3c, Supplementary Table 3).

### Supplementary Figure 9

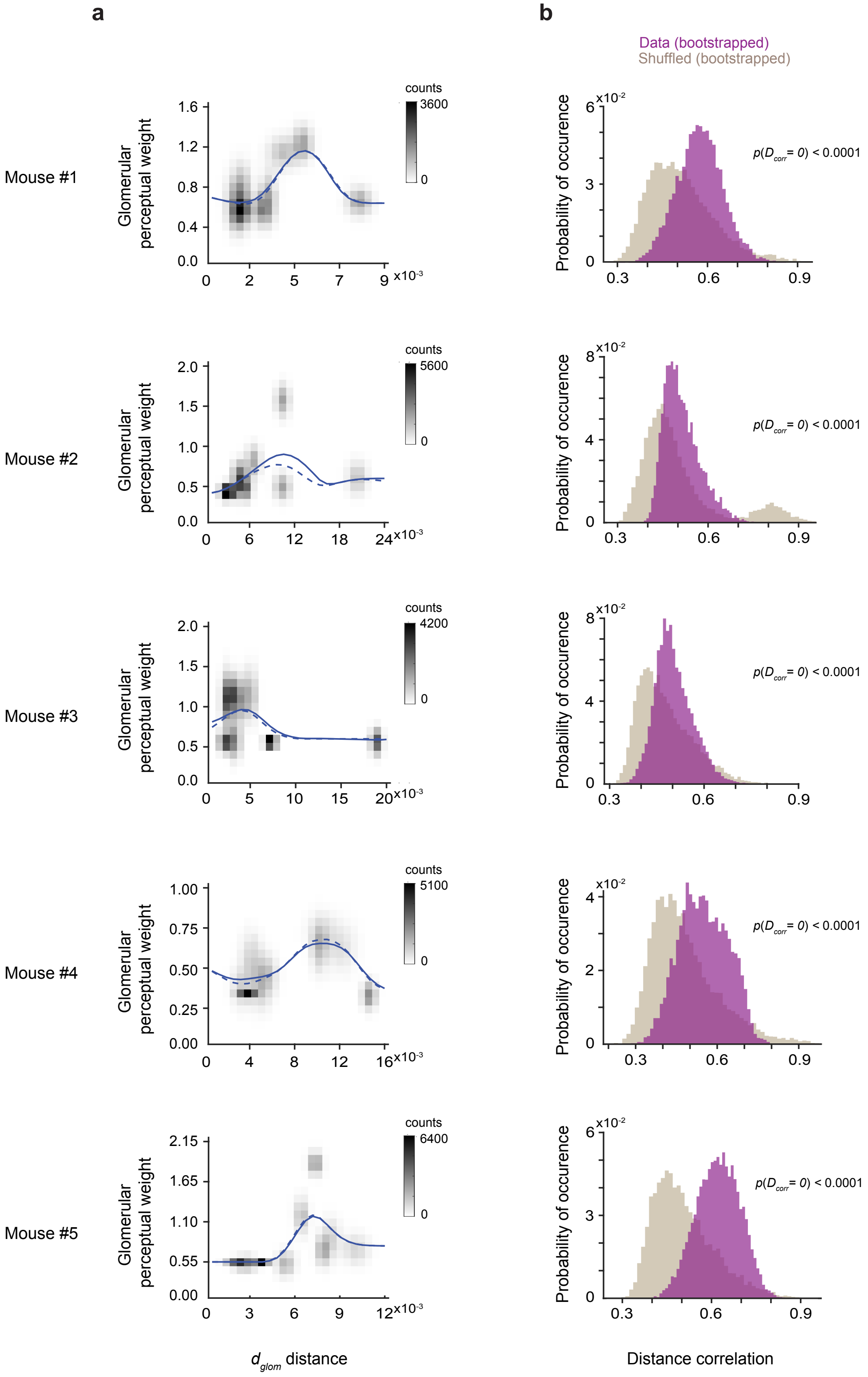

**Supplementary Figure 9. Perceptual weight depends on how distinct a glomerulus is from its co-activated partners. a.** Two-dimensional histograms of pairwise correlations between perceptual weights of individual glomeruli in the No-Go pattern versus their average odour response distance ($d_{glom}$) to other glomeruli in the No-Go pattern for 5 expert mice (Methods). Each glomerular weight-$d_{glom}$ distance pair contributed one count per iteration in this bootstrapped histogram built using the uncertainty in estimating $d_{glom}$ and glomerular weights (10,000 iterations); grey scale represents the number of counts in each bin. Blue solid and dashed lines represents mean and median of the odour response distance ($d_{glom}$) values sampled, respectively. **b.** Distance correlation ($D_{Corr}$) between glomerular perceptual weights and average odour response distances $d_{glom}$ for all glomeruli in the No-Go reference patterns for 5 expert mice. $D_{Corr}$ values were bootstrapped using the uncertainty in estimating $d_{glom}$ and glomerular perceptual weights (10,000 iterations). The experimentally observed distribution (magenta bars) is concentrated well above zero, indicating that glomerular perceptual weights and odorant responses similarity are interdependent. Shuffled controls (beige) produced consistently lower $D_{Corr}$ values than the experimentally observed data (Methods).

### Supplementary Figure 10

**a**

Reconstruction accuracy as a function of number of latent dimensions in the autoencoder

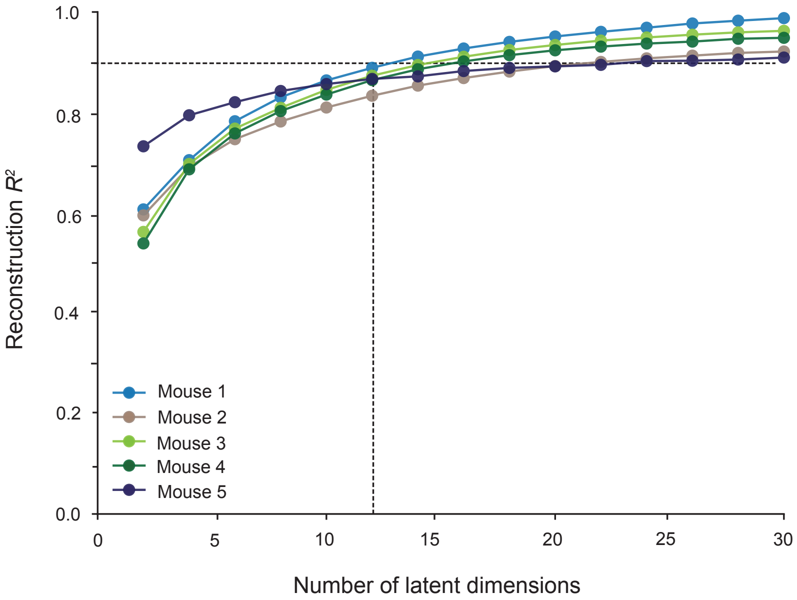

**Supplementary Figure 10. Dimensionality of the latent representation of the autoencoder. a.** Reconstruction accuracy (fraction of signal variance explained) for glomerular odour responses as a function of the number of latent factors in the middle layer of the autoencoder. Horizontal line marks 0.9 reconstruction $R^2$; vertical line marks 12 latent factors. Colours indicate individual expert mice (n = 5).

### Supplementary Figure 11

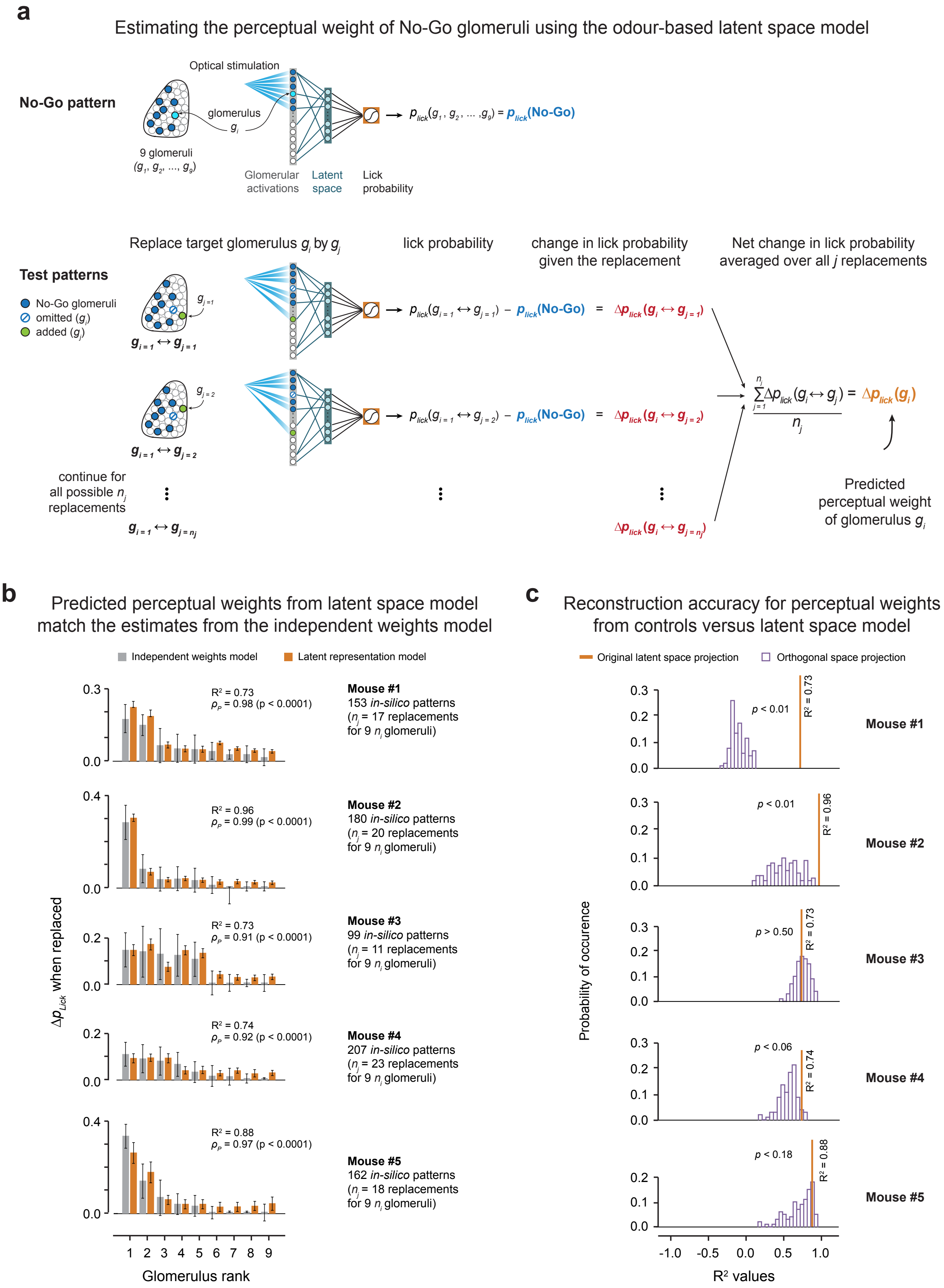

**Supplementary Figure 11. The latent space model recapitulates the glomerular perceptual hierarchy.** **a.** Comparison of changes in lick probability ($P_{\text{lick}}$) estimated from the independent perceptual weights model (Fig. 2) using experimental data to changes in lick probability inferred from the latent space model. We generated new test patterns *in silico*, by replacing either one glomerulus $g_i$ alone or together with another No-Go glomerulus. As replacements, we used only the $n_j$ glomeruli that were part of at least one experimentally tested pattern and did not belong to either the Go or No-Go patterns. Using these patterns, we optimised a Mahalanobis metric in the latent space to match distances from the No-Go pattern to those expected from the experimentally inferred glomerular weights (Methods). We then estimated the lick probability $P_{\text{lick}}(g_i \leftrightarrow g_j)$ from the latent space model and also the corresponding change relative to the reference No-Go pattern, $\Delta P_{\text{lick}}(g_i \leftrightarrow g_j)$. The changes in lick probability were averaged across all $n_j$ replacements to estimate the model-inferred perceptual effect of replacing glomerulus $g_i$. This strategy enabled us to assess the relationship between the experimental and model-inferred glomerular perceptual weights, which was quantified using an $R^2$ statistic. **b.** Comparison of the experimental (grey bars) and model-inferred (brown bars) glomerular perceptual weights across all glomeruli and animals included in the analysis. **c.** As a control, we repeated the procedure described in (**a**) after projecting the glomerular patterns onto an independent latent space that is orthogonal to the original latent space (Methods). We re-computed the model-inferred perceptual effect of replacing each glomerulus $g_i$ in the orthogonal space and quantified its correspondence with the experimental glomerular perceptual weight using an $R^2$ statistic. We repeated this procedure for 100 independently generated orthogonal latent spaces, and the resulting $R^2$ values are shown as probability distributions (empty violet bars). Vertical brown lines indicate the $R^2$ values obtained using the original latent space. The latent space derived from the experimental data outperformed the orthogonal latent space in recovering the glomerular perceptual hierarchy in four of five animals. No advantage over the orthogonal control spaces was observed for mouse #3. We note that for this mouse, the experimentally derived perceptual weights provided a poorer description of the animal's responses to the optogenetic patterns, potentially due to the substantially smaller number of test patterns sampled in catch trials (Supplementary Fig. 3c).

### Supplementary Figure 12

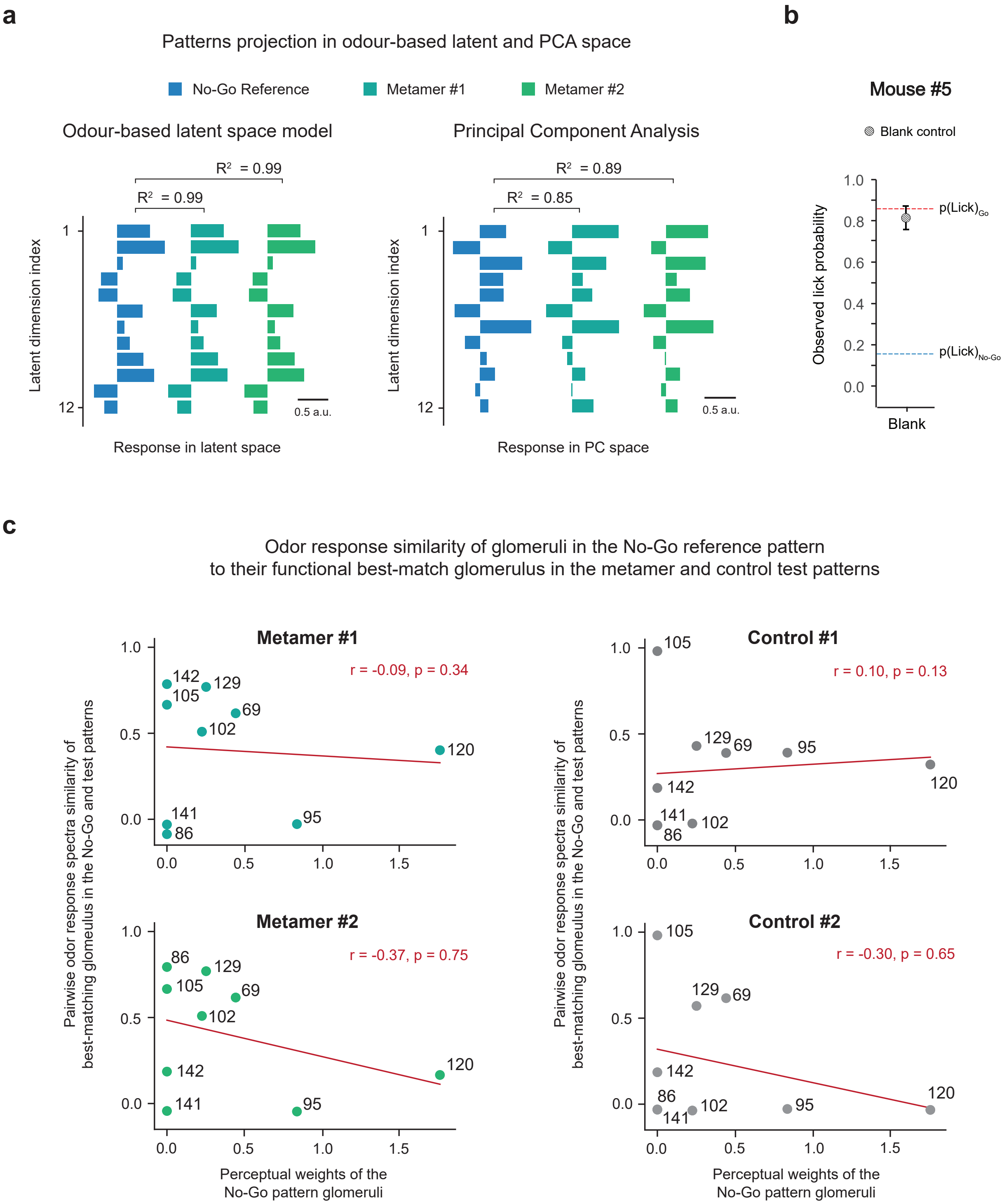

**Supplementary Figure 12. No-Go pattern and its glomerular metamers match closely in the latent space but not in odour response similarity of individual glomeruli that compose the patterns.** **a.** (Left) Representations in the 12-dimensional latent space learned by the autoencoder. (Right) Representations of the same patterns in the space defined by the first 12 principal components (PCs) of the odour response spectra (ORS) matrix. Bars represent the activity along each latent/PC dimension in arbitrary units (a.u.). Colours indicate different glomerular activation patterns: No-Go (blue) and No-Go metamers 1 and 2 (teal and green, respectively). Similarity between the No-Go and metamer representations was quantified across the 12 corresponding dimensions using an $R^2$ metric. Both metamers resembled the No-Go pattern in each space, with closer correspondence in the autoencoder latent space ($R^2 = 0.999$ and $0.998$) than in the 12-dimensional PCA space ($R^2 = 0.85$ and $0.89$, respectively). **b.** Behaviourally observed lick probability for catch trials in which no glomerular pattern was presented (blank control) for the expert Mouse #5. In these trials, the shutter was opened and closed as usual, but photo-stimulation intensity was nominally set to zero. Note that the mouse licks with high probability, consistent with a behavioural bias towards licking for novel stimuli that are dissimilar to the No-Go pattern, as observed for test patterns where all 9 glomeruli were replaced (Supplementary Fig. 3b). This is in contrast with the low lick probability observed upon the presentation of model-predicted No-Go metamers (Fig. 4h). **c.** To test whether the identified metamers evoke a No-Go-like percept by reproducing the odour tuning of the No-Go glomeruli with the highest model-inferred contributions to perception, each of the nine No-Go glomeruli was paired to a distinct glomerulus in each test pattern by maximizing the total similarity between their response profiles across 121 monomolecular odours. The resulting pairwise ORS correlation ($r$) is plotted against the weight of the corresponding No-Go glomerulus. M1 and M2 test patterns (left column) are metameric No-Go patterns and elicited low lick probabilities as expected; Control 1 and Control 2 test patterns (right column) also share no glomeruli with the No-Go pattern but are not metameric and elicited high lick probabilities ($\sim$0.85). Each dot represents a No-Go glomerulus paired with its closest functional counterpart in the test pattern (n = 9 per panel). Numbers indicate identities of the No-Go glomeruli, and red lines show least-squares fits. $r$ denotes the Pearson correlation between glomerular weight of the No-Go glomerulus and the ORS similarity to its closest functional match in the test pattern. No significant positive relationship was detected (M1: $r = -0.09$, $p = 0.33$; M2: $r = -0.37$, $p = 0.75$; Control 1: $r = 0.10$, $p = 0.13$; Control 2: $r = -0.30$, $p = 0.65$, Methods). These results suggest that the behavioural equivalence of the metamers to the No-Go pattern did not simply result from glomerulus-by-glomerulus substitution with glomeruli that individually resembled the No-Go pattern glomeruli in their odour responses, but from the convergence of entire activation patterns onto the same latent representation as the No-Go reference.
